# A pan-genotypic multiepitope vaccine against human restricted and zoonotic hepatitis E virus genotypes

**DOI:** 10.64898/2026.12.27.771546

**Authors:** Halima Iqbal, Tahir Iqbal, Saira Afzal, Rubab Zahra, Syed Hannan Tahir, Samra Arshad, Tayyaba Asif, Anum Zahra, Asma Nosheen

**Author notes:** Correspondence author. Tahir Iqbal, Molecular Biology lab, Department of Zoology, University of Gujrat, Gujrat 50700, Pakistan.

## Abstract

Hepatitis E virus (HEV) is a major cause of acute viral hepatitis in the world and genotypes 1-4 are mainly responsible for human infections, in which genotypes 3 and 4 are zoonotic. In immunocompromised patients and pregnant women causes severe infection. Currently, no commercially available vaccine except the Hecolin which is only approved in China. In this study, we used an integrated immunoinformatics approach to design a pan-genotypic HEV multi-epitope vaccine targeting capsid and multifunctional phosphoprotein encoded by open reading frame ORF2 and ORF3, respectively. The identified CTL epitopes showed 85.63% and HTL 99.26% World population coverage with highest endemic regions coverage of CTL (83.65%) in West Africa and lowest coverage in Southeast Asia (72.99%) and for HTL highest (99.8%) in East Africa while lowest (32.1%) in South Africa, among seven endemic regions. Three HTL epitopes showed dual cytokine (IFN-γ and IL-4) inducing potential. Subsequently, two multi-epitopes vaccine (MEV1 and MEV2) constructs comprising of B-cell, CTL and HTL epitopes, were designed. Having antigenicity MEV1 (0.6236), MEV2 (0.5733), both constructs showed stable complex formation with toll like receptors (TLR3 and TLR4) and subsequent induction of humoral and cellular immune response. For expression in mammalian system codon optimization and *in-silico* cloning into pcDNA3.1(+) vector demonstrated expression potential. Over all, this study strongly suggested the both vaccine constructs as potential candidates for universal vaccine against human infecting HEV including zoonotic genotypes 3 and 4. Further wet lab validation and efficacy study is recommended for developing an effective universal HEV vaccine.

**Key points:**

- Pan-genotypic HEV multi-epitope vaccine design targeting ORF2 capsid and ORF3 phosphoprotein with 1-4 genotypes coverage including zoonotic 3 and 4.
- Broad population coverage presenting CTL 85.63% and HTL 99.26% worldwide, with regional variation (HTL lowest in South Africa, 32.1%).
- Three HTL epitopes predicted to induce IFN-γ and IL-4.
- The two promising constructs, MEV1 and MEV2 are antigenic and form stable complexes with TLR3 and TLR4, predicting humoral and cellular responses.
- Codon optimization and in-silico cloning into pcDNA3.1support mammalian expression suggesting wet-lab validation is the next step.

**Biographic note:** Tahir Iqbal, PhD, is an Assistant Professor in the Department of Zoology, University of Gujrat, Pakistan. His research focus is viral hepatitis and zoonotic viruses, viral genomic and therapeutics. He teaches molecular biology, molecular virology, and bioinformatics.

## Introduction

Hepatitis E virus (HEV) is a quasi-enveloped (□40nm diameter) and non-enveloped (□32-34 nm diameter), single stranded positive-sense RNA virus with a genome size of □7.2 kb. It belongs to the family Hepeviridae and Orthohepevirus genus (Wu 2020, Purdy 2022). The worldwide major cause of the acute viral hepatitis disease is the hepatitis E Virus and it is a public health concern, especially in endemic areas including Central Africa, East Africa, East Asia, Southeast Asia, South Africa, South Asia and West Africa. It is reported to have approximately 70,000 annual fatalities and 35 million infections, with an average mortality rate of around 0.2%-4% and high mortality rate of up to 10-25% in third trimester pregnant women. It is transmitted mainly by fecal-oral route via contaminated food and water (Iqbal 2011, Kumar 2024).

HEV genome contains three open reading frames (ORFs), ORF1, ORF2 and ORF3. ORF1 is non-structural polyprotein containing multiple functional domains, mainly responsible for HEV replication. ORF2 encodes capsid protein which has been divided into three domains S (shell), M (middle), P (protruding), and are involved in viral assembly, infectivity and host cell attachment (Lhomme 2020). Whereas, ORF3 encodes cytoskeleton related proteins required for viral egress and modulation of host cellular pathways. ORF3 contains PSAP motif (proline, serine, alanine, proline) in their sequence which enhance release of virion from infected cells (Lu 2024).

HEV demonstrate significant genetic diversity (genotype 1-8), among these genotype 1-4 are mainly related to human infections. However, genotypes 1 and 2 generally restricted to humans, but genotypes 3 and 4 are zoonotic and can be transmitted from animals including swine, rabbit, mongoose, pig, goat, cows to humans (Treagus 2021). Genotype 5 and 6 are primarily associated with wild boar, while genotype 7 and 8 occur mainly in dromedary and Bactrian camel, respectively. Zoonotic potential has been reported for genotypes 5,7, and 8 but genotype 6 zoonotic potential remains unclear (Wang 2021).

Currently, there is no commercially available vaccine against HEV except the Hecolin, a recombinant vaccine which is only approved in China since 2012 and primarily targets HEV genotype 1 only (Rao 2025). It is crucial to focus on the alternative methods for vaccine design; therefore, we designed candidate multi-epitope vaccine against HEV (G1-G4) with broader and cross-genotypic immune coverage. Various immunoinformatics methods have been effectively employed in multiple vaccine approaches against different pathogens including, SARS-CoV-2, Mycobacterium tuberculosis (Behmard 2020, Arega 2024). Different immunoinformatics based computational tools and algorithms provides fast and cost-effective approaches to deal with large datasets, predictions and validation analysis. These approaches offer prediction and immunogenic screening of B and T-cell epitopes, which provide accuracy and enhance efficiency by stimulating humoral and cellular immune responses, simultaneously in vaccine development frameworks (Mehmood 2021, Mortazavi 2024).

In this study, by integrating immunoinformatics approach we designed two universal cross-genotypic multi-epitope vaccine (MEV) constructs against human infecting HEV (G1-4) including zoonotic genotypes 3 and 4. Potential immunogenic conserved B-cell and T-cell epitopes were selected from capsid (ORF2) and multifunctional phosphoprotein (ORF3) showing wide range of population coverage worldwide and in endemic regions. Our immunoinformatics findings strongly suggest the designed vaccines as potential HEV vaccine candidates for this emerging global public health issue and further experimental validation is recommended.

## Methodology

### HEV sequences and analysis

The complete genome reference sequences of the HEV genotypes (G1-G4) were retrieved from the National Center for Biotechnology Information (NCBI) database (Benson 2012). The sequences used in this study were, G1 (M80581), G2 (M74506), G3 (AF060669), G4 (AJ272108). Subsequently, the corresponding ORF2 and ORF3 protein sequences were retrieved from these complete genome sequences. Additionally, for identification of conserved and variables regions, multiple sequence alignment of ORF2 and ORF3 protein sequences of HEV (G1-G4) was conducted through Clustal Omega (Siever 2011). Furthermore, for structure based epitope prediction, analysis and visualization, structural modeling of the sequences was carried out using ColabFold (Mirdita 2022).

### B-Cell Epitopes Prediction and Analysis

Firstly, sequence based linear B-cell epitopes prediction was carried out using BepiPred 2.0 web server with threshold score 0.5 (Jespersen 2017). Similarly, structure based linear and conformational epitopes prediction was carried out through ElliPro, with a default minimum score 0.5 and maximum distance threshold of 6Å (Ponomarenko 2008).

The predicted linear epitopes were further evaluated for their antigenicity potential using VaxiJen 2.0, with ≥ 0.5 threshold value (Doytchinova 2007). Similarly, epitopes toxicity and allergenicity was assessed using ToxinPred and AllerTopv2.1, respectively (Gupta 2013, Dimitrov 2014). Furthermore, for the prediction of conservancy, IEDB database was used with threshold ≥ 90% for ORF2 and ≥ 80% for ORF3 (Bui 20006). Epitopes selection criteria were defined including antigenicity score ≥ 0.5, non-allergenic, non-toxin and conservancy ≥ 75% (Umitaibatin 2023). All the selected immunogenic linear epitopes were subjected to surface accessibility analysis (RSA), using NetSurfP 3.0 (Høie 2022). Average surface accessibility score, ≥ 0.25 was considered for surface exposed epitopes (Marini 2021). Additionally, selected immunogenic B-cell epitopes were checked against Immune Epitope Database (IEDB), to identify experimentally validated exact epitope sequence matches (Arshad 2024).

Finally, the selected immunogenic epitopes were processed for 3D structural visualization using PyMOL 2.6.2 (DeLano 2024). For illustration of epitopes, different color codes and structural representations including sticks and spheres, were used to show the positional clustering and structural surface accessibility.

### B-cell epitopes molecular docking

The selected B-cell epitopes were further subjected to molecular docking with the previously reported HEV neutralizing antibody 8C11 (PDB ID: 9IY2). Prior to docking, epitopes 3D structural modeling was carried out using ColabFold and energy minimization through UCSF Chimera version 1.19 with default setting briefly, 100 steps of steepest descent, 10 steps of conjugate gradient minimization, hydrogen atoms and charge were added with the AddH tool and AMBER ff14SB force field respectively (Pettersen 2004). ClusPro 2.0, was used to perform docking using the antibody 8C11 structure as a receptor and the modeled epitopes structures as a ligand by selecting the antibody mode on the interface (Kozakov 2017).

### T-cell epitopes prediction and analysis

T-cell epitopes prediction of ORF2 and ORF3 protein from HEV (G1-G4), was performed by selecting a set of globally representative alleles for Major Histocompatibility Complex Class I (MHC-I) and Major Histocompatibility Complex Class II (MHC-II), with maximum population coverage (□97%), using IEDB Database (Yan 2024). Cytotoxic T Lymphocytes (CTL) epitopes were predicted through NetMHCPan 4.1 with threshold parameters including %Rank ≥ 0.5 as strong binders (SB) epitope and peptide length of 9mer. On the other hand, Helper T Lymphocytes (HTL) epitopes were predicted through NetMHCIIPan 4.1 with threshold parameters including % Rank ≤1 as strong binder epitope and peptide length of 15mer (Reynisson 2020). All the strongly binding predicted epitopes were selected and further analyzed for antigenicity, allergenicity, conservancy, toxicity and experimentally validated exact epitopes matches using the same tools and selection criteria as for B-cell epitopes (Umitaibatin 2023, Arshad 2024).

The IEDB population coverage tool was used for population coverage analysis of the selected CTL and HTL epitopes globally and across seven endemic regions of the HEV including Central Africa, East Africa, East Asia, South Africa, South Asia, South-East Asia and West Africa (Bui 2006). Due to limitations in the database coverage for HLA-DRB3, HLA-DRB4, HLA-DRB5 alleles, these were substituted with their HLA-DRB1 linked alleles and only beta chains were considered for population coverage analysis (Tsamadou 2021).

### T-cell epitopes molecular docking

The selected CTL and HTL epitopes were docked with their corresponding binding alleles to evaluate their binding affinity. 18 PDB structures of MHC-I alleles were retrieved from RCSB PDB database, while other MHC-I HLA alleles were not available so they were replaced with representative alleles to perform docking analysis (Burley 2023). ColabFold was used to model 3D structures of MHC-II alleles, using the sequences retrieved from IPD-IMGT/HLA Database (Barker 2023). While, CTL and HTL epitopes structural modeling was performed using PEPFOLD and ColabFold (Shen 2014). Prior to perform docking, AutoDock vina tool was used for structural preparation, applying uniform grid box size of 40 × 40 × 40 Å (x, y, z), with exhaustiveness set to 08. The docked complexes were analyzed using Discovery Studio software, and those having strong interactions and binding affinities ≤ −7.0 kcal/mol were selected as moderate and strong binders (Baroroh 2023). MHC-I alleles PDB ID’s, MHC-II alleles sequences accession numbers and grid box dimensions of MHC-I and MHC-II alleles grid box center coordinates are provided in the supplementary tables S1, S2, S3 and S4 respectively.

### Cytokine induction analysis

The HTL epitopes with binding affinity score ≤ −7.0 kcal/mol were further processed for cytokine inducing potential to evaluate immune response. Interferon-gamma (IFN-γ) inducing potential was assessed through the IFN Epitopes server, while IL-4 inducing ability was predicted by IL4Pred server (Dhanda 2013). The HTL epitopes with dual IFN-γ and IL-4 inducing potential were further selected.

### Multi-epitope vaccine construct designing

Two multi-epitope vaccine (MEV) constructs (MEV1 and MEV2) were designed combining the best immunogenic CTL, HTL and B cell epitopes of ORF2 and ORF3. The B-cell epitopes and HTL epitopes were common in both vaccine constructs but have different CTL epitopes. At the N-terminal of the vaccine constructs, bL12 ribosomal protein adjuvant was added to enhance the immunogenicity of the vaccine followed by PADRE (Pan HLA-DR epitope) sequence. For structural and functional domains segregation, EAAAK linker was inserted to separate the Adjuvant and PADRE. Similarly, to maintain the structural stability of the MEV constructs, linkers AAY, GPGPG and KK were incorporated between the CTL, HTL and B cell epitopes respectively. At the C-terminal of the vaccine constructs, 6xHis tag (HHHHHH) was added to facilitate downstream purification and expression analysis (Tan 2023, Mahafujul alam 2025).

### Characterization and homology assessment of MEV constructs

The constructs were computationally analyzed for immunological screening through antigenicity score, allergenicity and toxicity analysis. The antigenicity, allergenicity and toxicity characterization was performed using VaxiJen 2.0, AllerTop v2.1 and ToxinPred respectively. Furthermore, physiochemical characterization was carried out using ProtParam and solubility assessment was done through Protein-Sol (Gasteiger 2005, Hebditch 2017). Secondary structure prediction of the MEV constructs was done through SOPMA server (Geourjin 1995). While the ColabFold and GalaxyRefine, was used for 3D structural modeling and refinement. The selected models were further validated using PROCHECK through Ramachandaran plot and overall structural quality using ERRAT score, via SAVES v6.1 server (Colovos 1993, Laskowski 1993, Heo 2013). To minimize cross-reactivity and auto-immune response risk, MEV1 and MEV2 constructs were subjected to homology assessment against human proteome, *Homo sapiens* (Taxid: 9606) through NCBI BLASTp (Altschul 1990).

### Evaluation of toll-like receptors interaction

To evaluate toll-like receptor interaction, in first phase, MEV constructs were docked against the TLR3 and TLR4. The TLR3 (2A0Z) and TLR4 (3FXI), 3D structures were retrieved from the RCSB PDB database and molecular docking was performed using the Cluspro 2.0 server (Kozakov 2017).

In second phase, selected MEV-TLR docked complexes were subjected to molecular dynamic simulation, using GROMACS version 2026.2 (Abraham 2015). Protein force field AMBER14SB was used to accurately characterized protein dynamics and stability at atomic level (Maier 2015).

The force field AMBER14SB generated topology data and the complexes were placed in the dodecahedral simulation box solvated with TIP3P water molecules. Then energy minimization was applied to the solvated system through steepest descent algorithm with a maximum of 50,000 steps to generate stable conformations. The system was then equilibrated under NVT and NPT conditions including 500ps at 300 K using the V-rescale thermostat and 1ns at 1 bar pressure using the Parinello-Rahman barostat, respectively (Parinello 1981, Bussi 2007). Particle Mesh Ewald (PME) method and LINCS algorithm were also applied to effectively calculate long range electrostatic interactions and maintaining bond constraints during simulations. After performing successful equilibration and generating topology data, the system was then simulated for a duration of 200ns.

### Immune simulation analysis

To evaluate humoral and cell-mediated immunological responses of vaccine constructs, C-ImmSim server was used (Baldazzi 2006). Early and long term immune responses were determined by defining 1000 simulation steps, simulation volume as 10 and three-dose immunization regime with first antigen dose at time step 1 and booster doses at time step 84 and 168.

### Codon optimization and in-silico cloning

MEV constructs were reverse translated for expression in homo-sapiens vector, so codon optimization was carried out using JCAT server (Grote 2005). The optimized sequences were then analyzed for GC content and codon adaptation index (CAI). The expression vector pcDNA 3.1(+) was retrieved through SnapGene. Subsequently, in-silico cloning was carried out using Benchling, by incorporating restriction sites (HindIII and XhoI) into the MEV constructs to facilitate vector integration. The complete workflow of vaccine design is illustrated in Fig. 1.

**Fig. 1:**
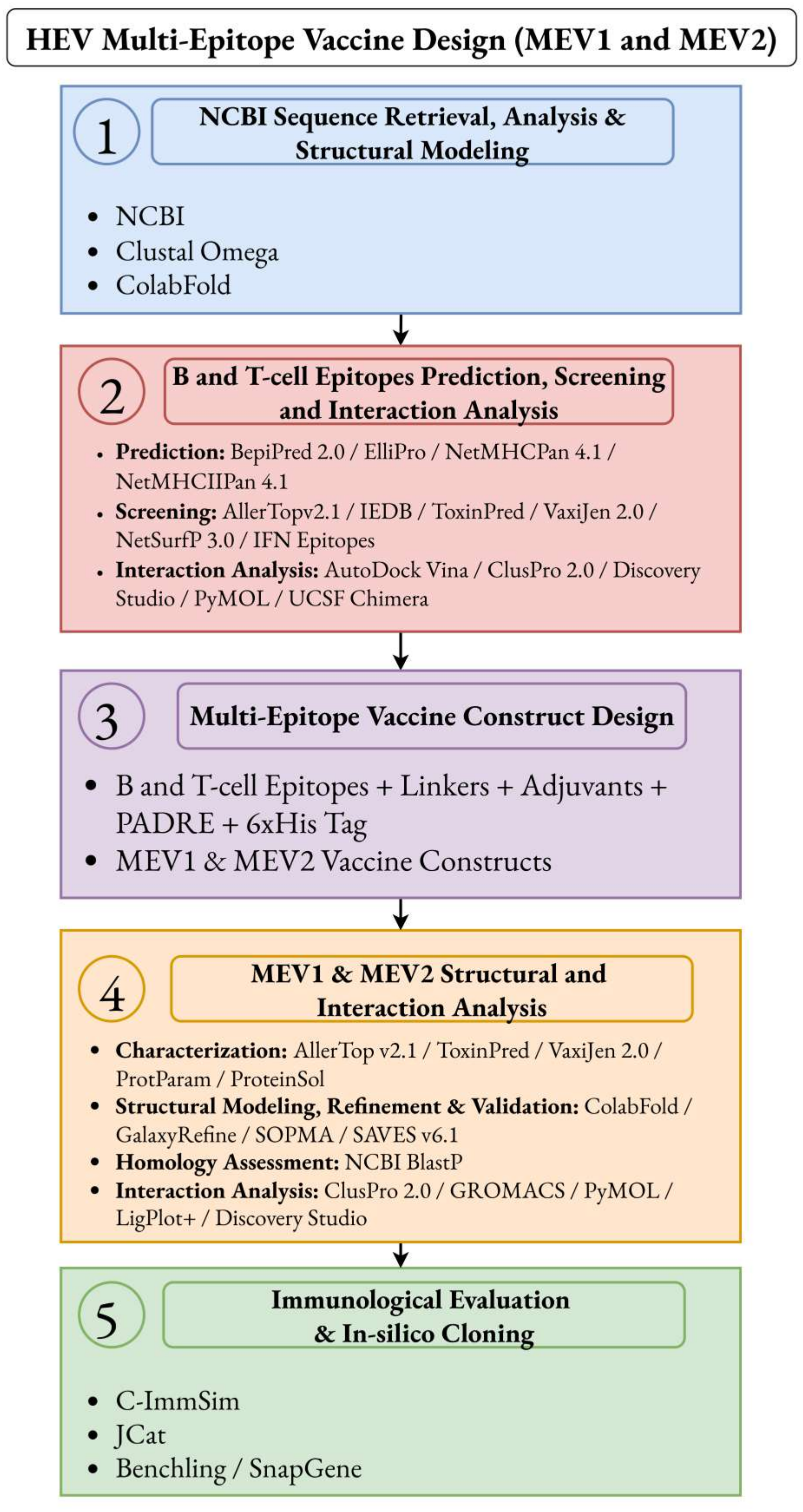
Hepatitis E virus (HEV) multi-epitope vaccine design workflow.

## Results

### B-cell epitopes prediction

Sequence based linear epitope prediction identified 62 and 17 epitopes for ORF2 and ORF3 across HEV (G1-G4), respectively. ORF2 showed highest epitope probability score in the S, M and P domains. While, highest ORF3 epitope probability score was observed in the region spanning 20-110aa (Fig. 2). Subsequently, structure based linear epitope prediction approach further identified 55 ORF2 and 15 ORF3 epitopes across HEV (G1-G4). The detailed genotype-wise distribution of number of predicted epitopes is provided in supplementary table S5. Furthermore, conformational (discontinuous) epitopes were predicted for ORF2 and ORF3 across HEV (G1-G4), revealing substantial overlap between residues involved in the conformational epitopes and those comprising the linear epitopes. The predicted conformational epitopes are provided in the supplementary table S6.

**Fig. 2:**
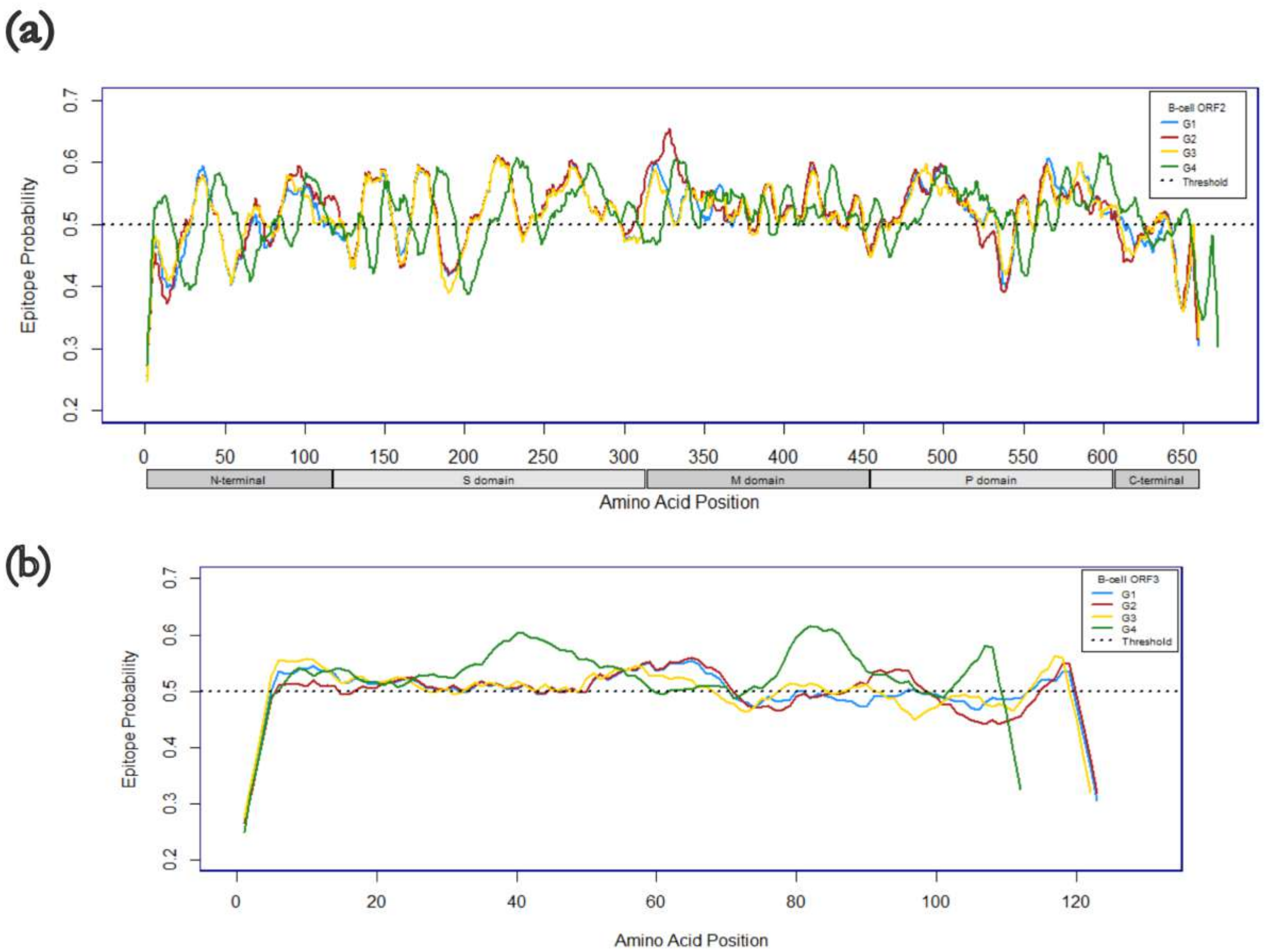
Sequence based B-cell epitopes probability plot across HEV genotypes (G1-G4). **(a)** ORF2 **(b)** ORF3.

### Screening and characterization of B-cell epitopes

Overall, on the basis of antigenicity, allergenicity, toxicity and conservancy, total 16 linear epitopes were selected including 12 ORF2 (G1-G4) and 4 ORF3 (G1 and G3). Notably, no immunogenic epitope of ORF3 (G2 and G4) was selected. Among the selected linear ORF2 epitopes, 2 were located in the N-terminal, 2 in S-domain, 3 in M-domain and 3 in P-domain. Importantly, selected ORF2 epitopes in the M domain spanned 410-449aa and P domain at 453-461aa across G1-G4, highlighting their conservancy and broad spectrum potential. Furthermore, ORF3-G1 epitope (105-123aa) was observed in the proline-rich region with PSAP motif, whereas other 3 epitopes of ORF3 were located in functional domains. All the selected immunogenic epitopes were non-allergenic, non-toxin and showed high antigenicity score ranging from 0.5191 to 1.1235. Details of all predicted epitopes along with their immunogenic score is provided in supplementary tables S7 and S8. Out of 16 linear epitopes, 11 contains residues that were also identified as part of conformational epitopes. This overlap suggests that several linear epitopes may contribute to antigenic sites on the proteins structures. On the basis of relative surface accessibility (RSA) analysis, all the selected linear B-cell epitopes sowed surface exposure, with the score ranging from 0.27 to 0.67. Additionally, none of the selected immunogenic epitopes showed exact match with the experimentally validated epitopes in the IEDB database. Detailed screening and characterization parameters of selected epitopes are summarized in the table 1. Furthermore, selected B-cell linear and conformational epitopes were mapped onto the three dimensional structures of ORF2 and ORF3, revealed that epitopes were highly exposed on the surface suggesting enhanced accessibility to antibodies (Fig. 3)

**Fig. 3:**
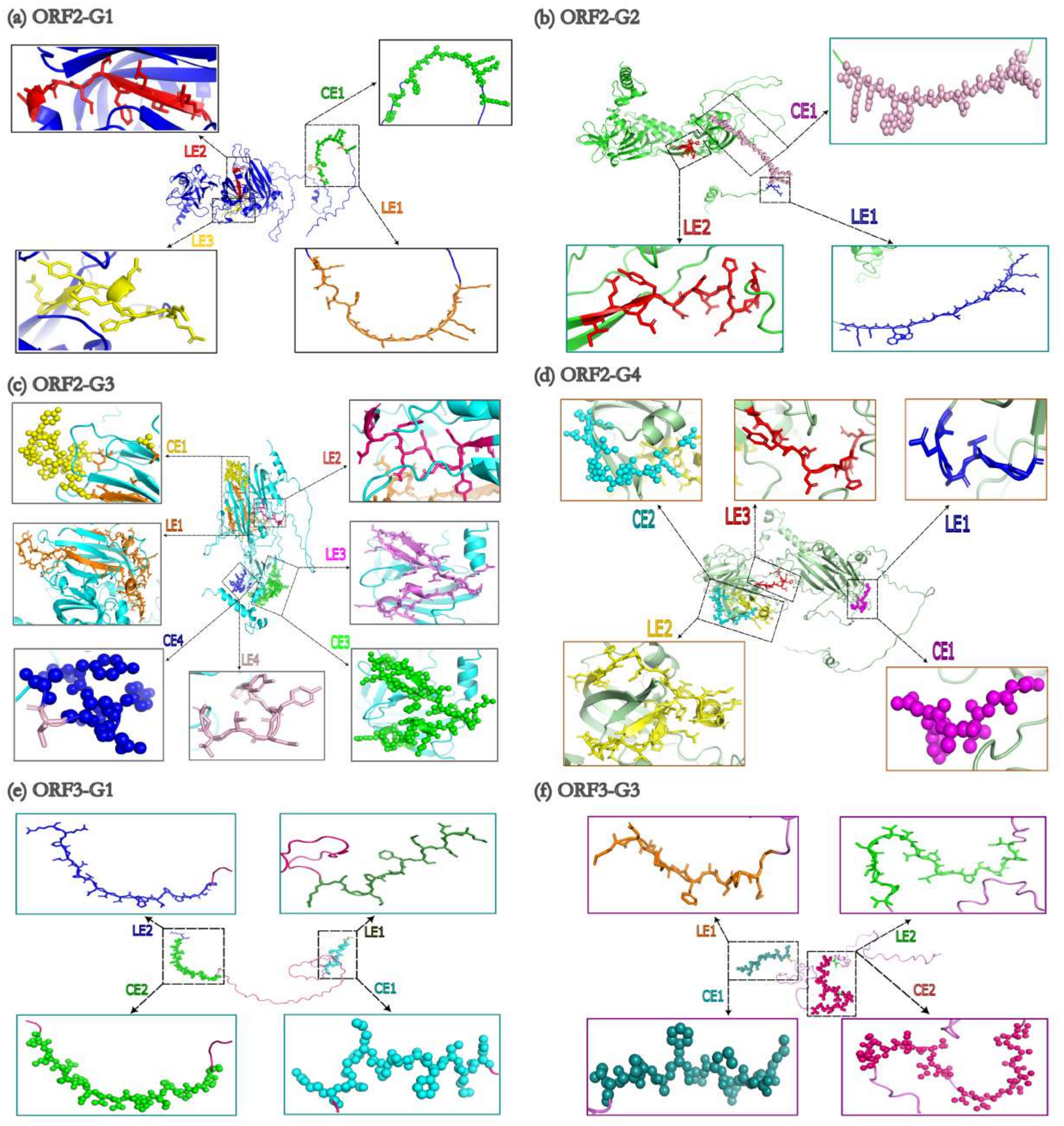
Three dimensional structural visualization of B-cell epitopes, illustrated with different color codes including sticks (linear epitopes) and spheres (conformational residues). **(a)** ORF2-G1 **(b)** ORF2-G2 **(c)** ORF2-G3 **(d)** ORF2-G4 **(e)** ORF3-G1 **(f)** ORF3-G3.

**Table 1:** Selected ORF2 and ORF3 derived B-cell epitopes (G1-G4)

| **S #** | **Proteins (Genotype)** | **Epitopes** | **Length** | **Genome wide distribution** | **Antigenicity Score** | **Conservancy (%)** | **Relative Surface Accessibility (RSA)** |
|---|---|---|---|---|---|---|---|
|  | ORF2 (G1) | <sup>29</sup>**R**R**GRRSGGSGGGF**W**GD**R**V**<sup>46(+)</sup> | 18 | N-Terminal | 0.5386 | 75 | 0.66 |
|  | ORF2 (G1) | <sup>369</sup>ALTLFNLADT<sup>378(+)</sup> | 10 | M | 1.1235 | 100 | 0.27 |
|  | ORF2 (G1) | <sup>441</sup>QDYDNQHEQ<sup>449</sup> | 09 | M | 0.7214 | 100 | 0.41 |
|  | ORF2 (G2) | <sup>29</sup>RR**GRRSGGTGGGFWGDRV**<sup>46(+)</sup> | 18 | N-Terminal | 0.6680 | 75 | 0.64 |
|  | ORF2 (G2) | <sup>439</sup>IQDYDNQHEQD<sup>449</sup> | 11 | M | 0.7718 | 100 | 0.39 |
|  | ORF2 (G3) | <sup>241</sup>**A**SELVIPSERLHYRNQGWRSVETTGVEEEATSGLVMLCIH**GSPVNSYTNTPYTG**AL<sup>297(+)</sup> | 57 | S | 0.5191 | 100 | 0.29 |
|  | ORF2 (G3) | <sup>441</sup>QDYDNQHEQ<sup>449</sup> | 09 | M | 0.7214 | 100 | 0.39 |
|  | ORF2 (G3) | <sup>509</sup>**AVARSLDWSKVTLDGRPLTTIQQYSKTFYV**<sup>538(+)</sup> | 30 | P | 0.8022 | 75 | 0.28 |
|  | ORF2 (G3) | <sup>558</sup>**PYNYNT**T**A**<sup>565(+)</sup> | 8 | P | 0.9727 | 100 | 0.34 |
|  | ORF2 (G4) | <sup>410</sup>SRPVVSANGELTVKLY**T**SVENAQQDK**GVAIPHDIDLG**<sup>446(+)</sup> | 37 | M | 0.6888 | 100 | 0.31 |
|  | ORF2 (G4) | <sup>453</sup>QDYDNQHEQ<sup>461</sup> | 09 | P | 0.7214 | 100 | 0.41 |
|  | ORF2 (G4) | <sup>211</sup>**PNAVGG**<sup>216(+)</sup> | 6 | S | 0.8031 | 100 | 0.40 |
|  | ORF3 (G1) | <sup>1</sup>MN**NMSFAAPMGSR**<sup>13(+)</sup> | 13 | N-Terminal | 0.7069 | 75 | 0.66 |

### B-cell molecular docking

Epitopes including, ORF2-G3 ^558^PYNYNTTA^565^ and ORF2-G4 ^453^QDYDNQHEQ^461^ showed strong binding interactions with the antibody 8C11 (PDB ID: 9IY2) having binding energy of - 221.4 and -277.4, respectively. Post docking analysis, ensured the selection of most stable and biologically relevant antigen-antibody interactions. Epitope interacts with various antibody residues including Lys, Glu, Gln, Asp, Thr, Tyr, Trp, Gly, Pro, Ser, and hydrogen bonds formation between residues contributes in stability of the docked complexes (Fig. 4).

**Fig. 4:**
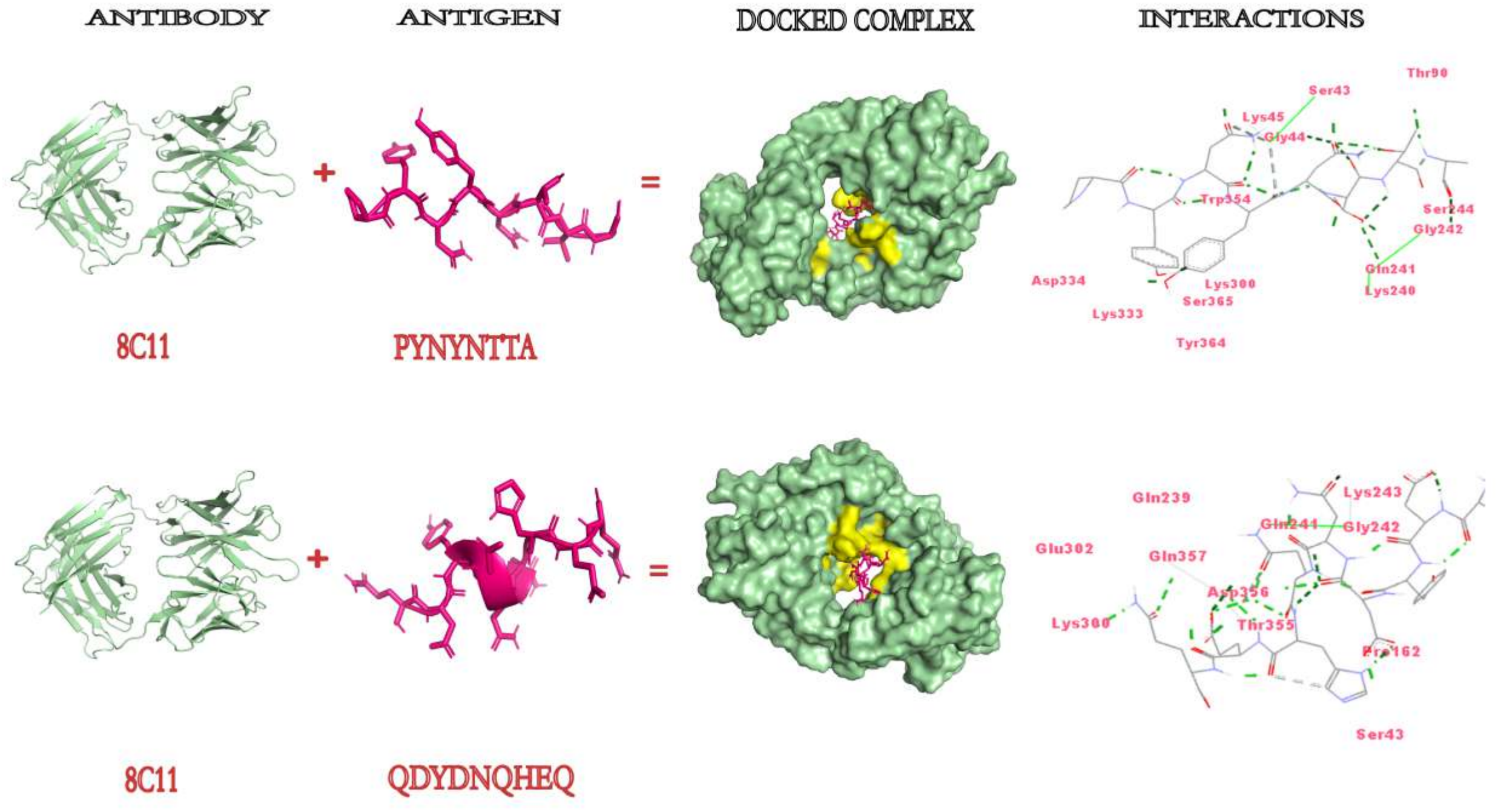
B-cell epitopes and antibody molecular docking visualization.

### T-cell epitopes prediction, screening and selection

T-cell epitopes prediction was carried out by selecting 54 HLA alleles (27 alleles for MHC-I and 27 alleles for MHC-II) having broad global coverage from IEDB database. CTL epitopes prediction identified 840 and 123 epitopes for ORF2 and ORF3 across HEV genotypes (G1-G4), respectively. Similarly, HTL epitope prediction approach further identified 390 and 27 epitopes for ORF2 and ORF3 across HEV genotypes (G1-G4). Furthermore, maximum number of predicted CTL epitopes were 18 against the HLA-A*68:02 in the ORF2-G4 and 10 HTL epitopes against the HLA-DQA1*04:01/DQB1*04:02 in the ORF2-G2, as illustrated in the Fig. 5. Strong binding CTL and HTL epitopes were shortlisted on the basis of broad genotypic coverage, highest binding affinity, non-allergenic, non-toxin and antigenicity score ≥ 0.5, as details are provided in the supplementary tables S9-S12. The selected epitopes exhibited antigenicity score ranging from 0.5202 to 2.0994. Amongst the set of 54 selected alleles, six MHC-I alleles including HLA-A*03:01, HLA-A*23:01, HLA-A*24:02, HLA-A*31:01, HLA-B*40:01 and HLA-B*57:01, and three MHC-II alleles including HLA-DRB1*11:01, HLA-DRB1*08:02 and HLA-DRB3*01:01, showed no interaction with selected epitopes.

**Fig. 5:**
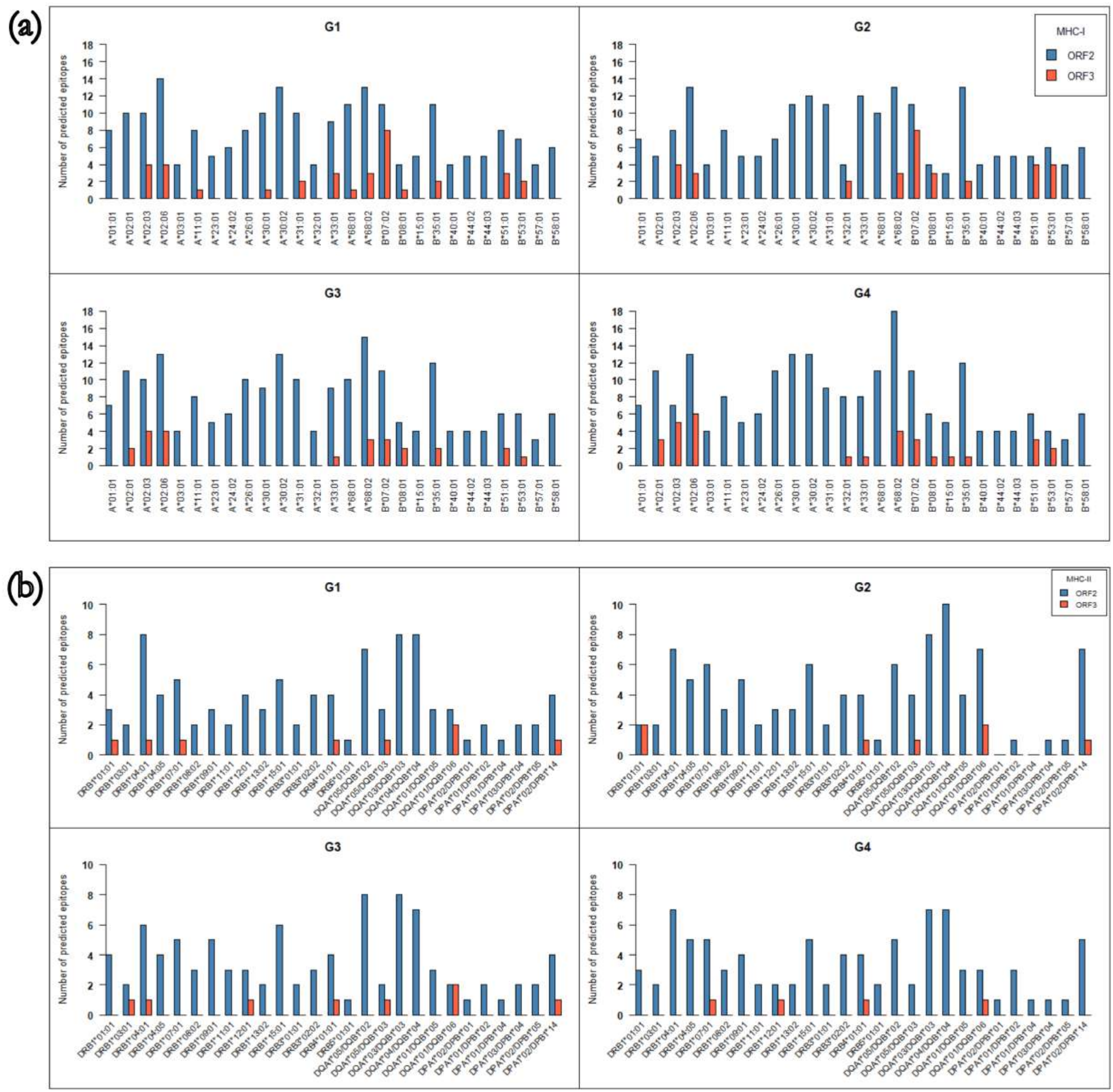
T-cell epitopes prediction frequency of ORF2 and ORF3 across HEV (G1-G4) against selected alleles **(a)** CTL epitopes **(b)** HTL epitopes.

Overall, total 17 ORF2 and 7 ORF3, MHC-I restricted CTL epitopes were selected (Table 2). Notably, one CTL-ORF2 epitope, “TPYTGALGL” was found conserved across HEV genotypes (G1-G4), with broad HLA allele range and high affinity. Similarly, two CTL-ORF3 epitopes “AVPAVVSGV” and “AVVGGAAAV” were conserved across G1-G3. Furthermore, total 23 ORF2 and 2 ORF3, MHC-II restricted HTL epitopes were selected (Table 3). The HTL-ORF2 epitopes, “NQGWRSVETSGVAEE (G1, G2 and G4)” and “NQGWRSVETTGVAEE (G3)” were conserved and show interactions with six different HLA alleles. The HTL-ORF3 epitope “AAVVGGAAAPAVVS” conserved across G1-G3, showed interactions with two alleles (Fig. 6). Among all the selected CTL and HTL epitopes, only ORF2 derived CTL epitope GLLDFALEL (G1-G4) was found to have experimental validation evidence in the IEDB.

**Fig. 6:**
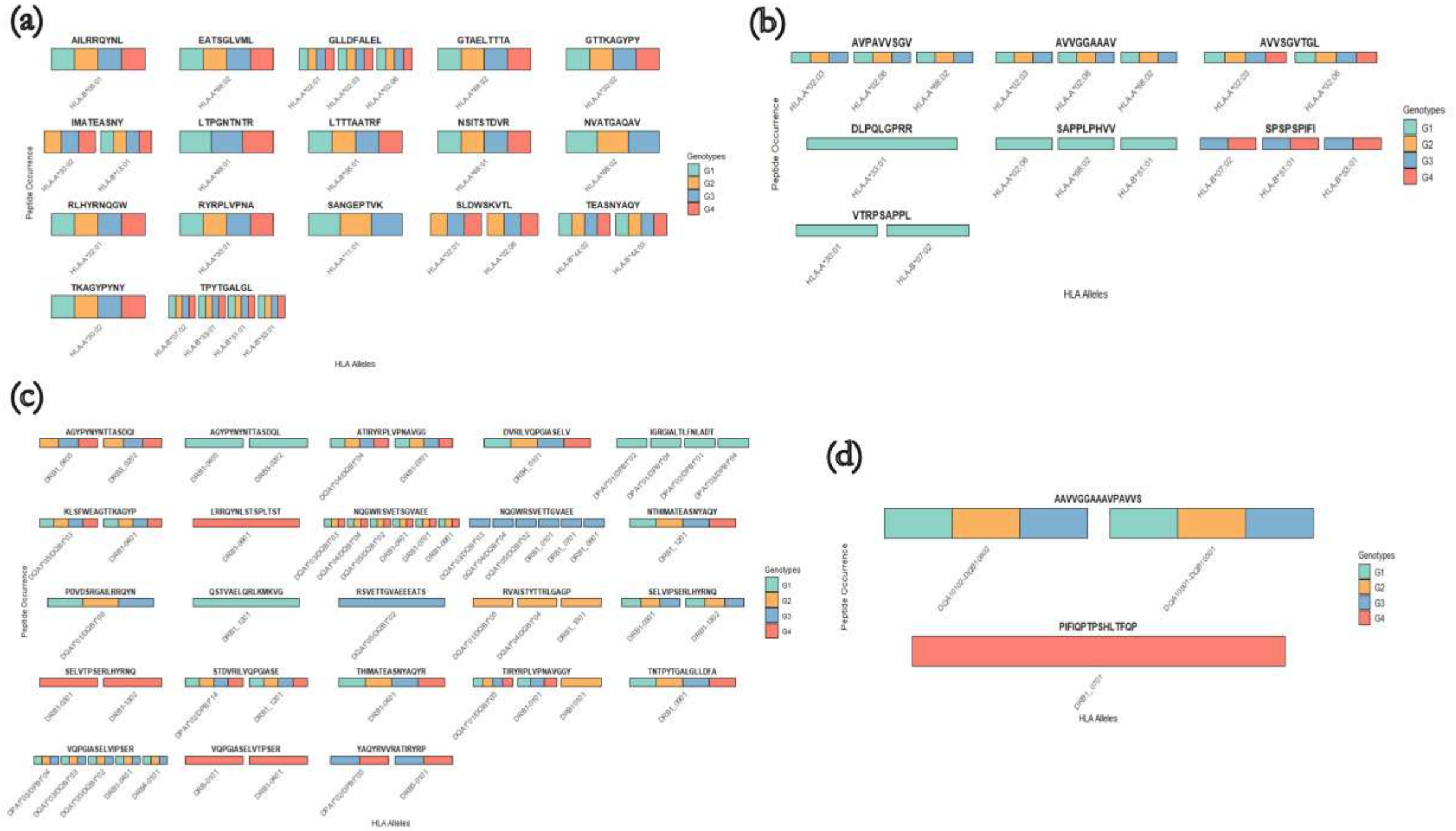
CTL and HTL epitopes-allele coverage in ORF2 and ORF3 across HEV genotypes (G1-G4)**. (a)** CTL-ORF2 **(b)** CTL-ORF3 **(c)** HTL-ORF2 **(d)** HTL-ORF3.

**Table 2:**
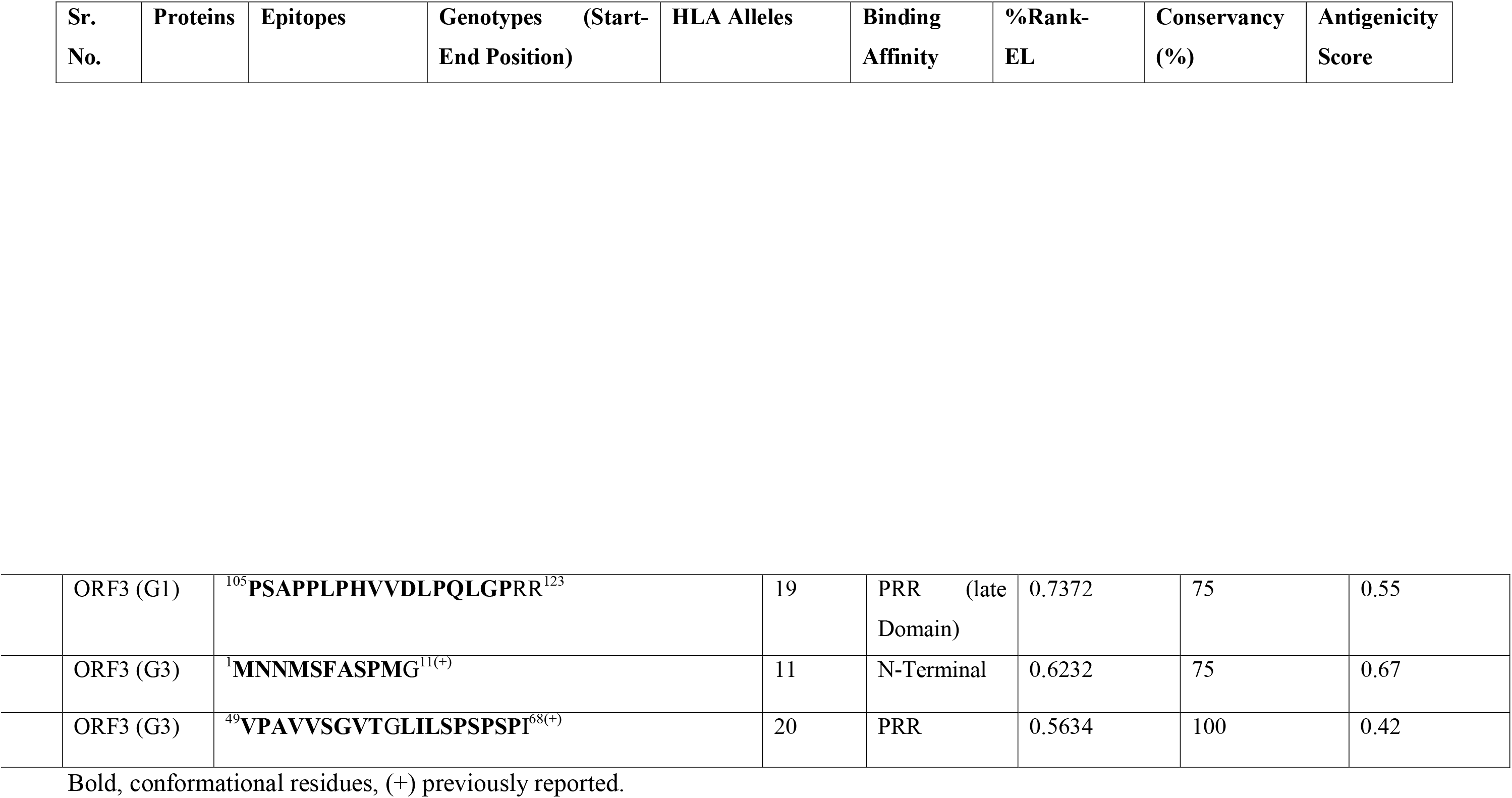
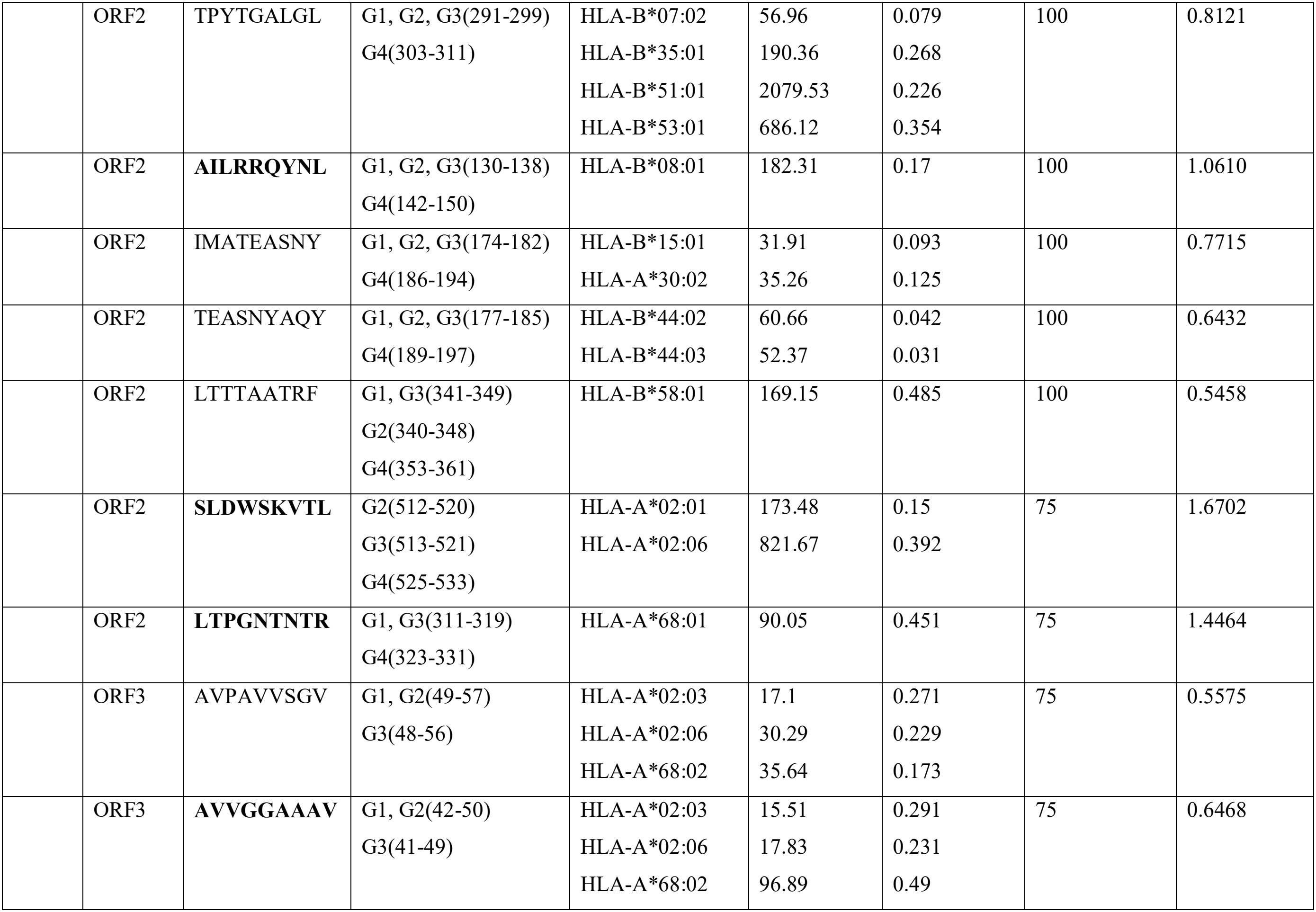
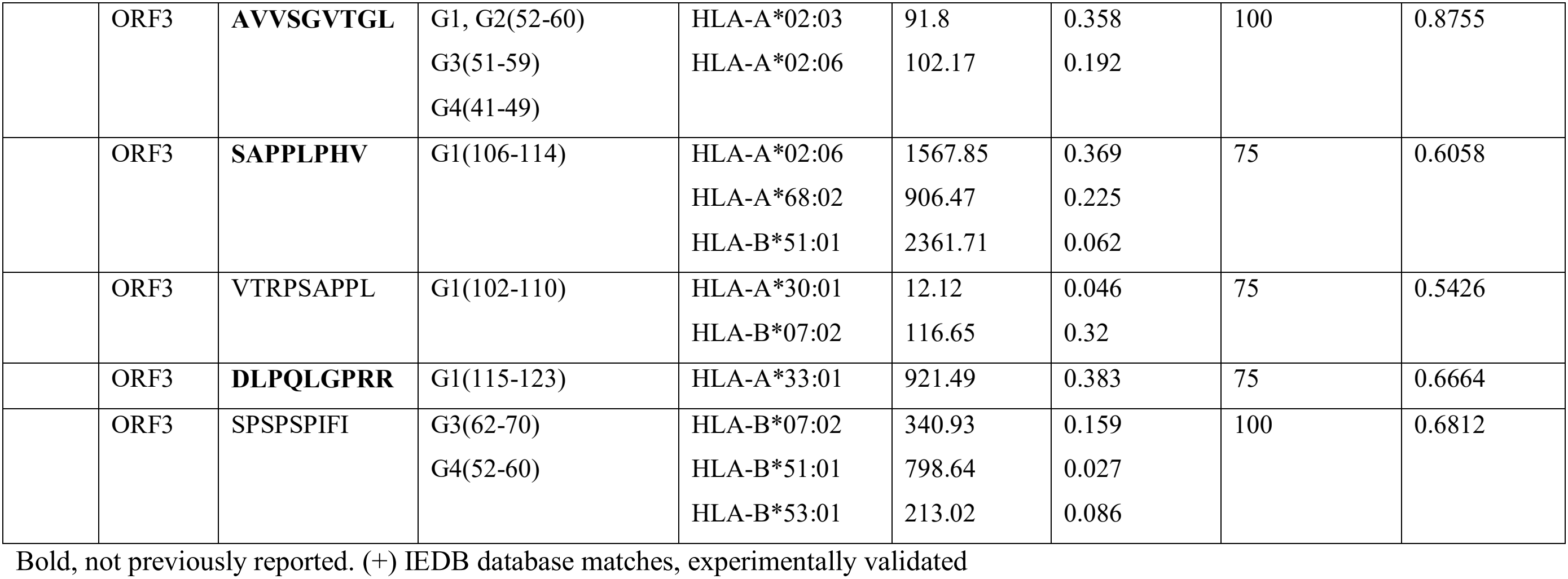
Selected ORF2 and ORF3 based CTL epitopes (G1-G4)

**Table 3:**
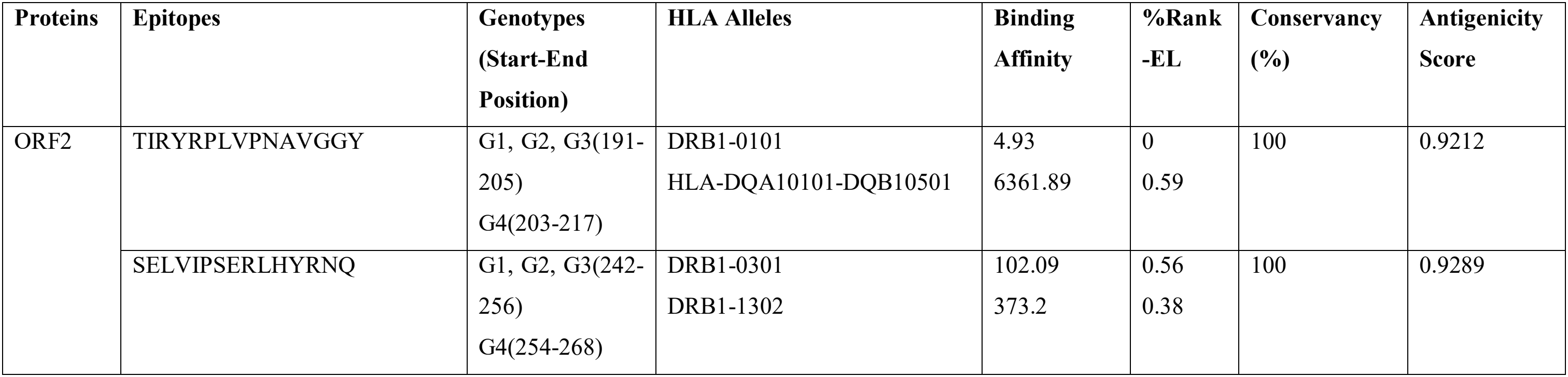
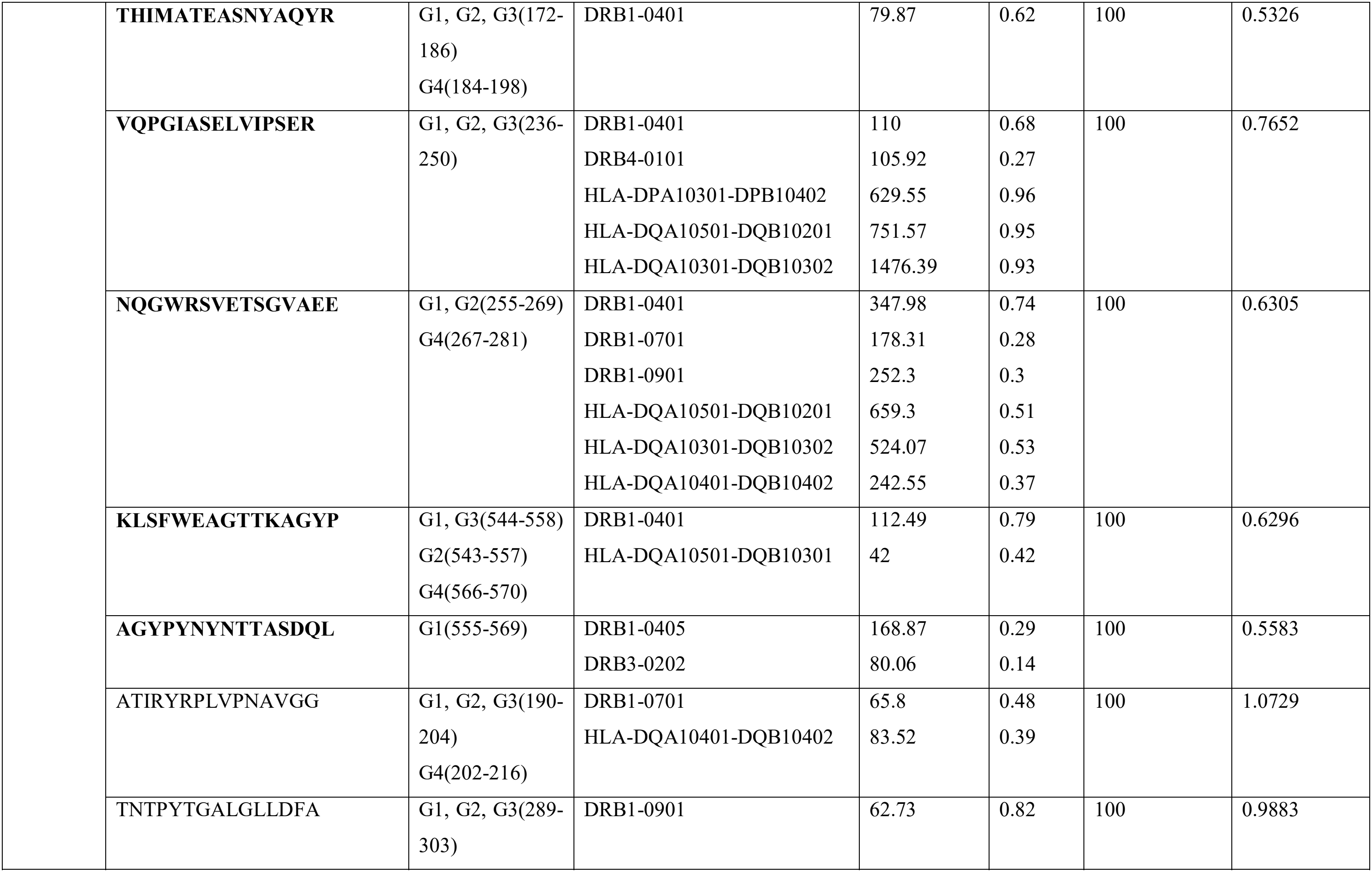
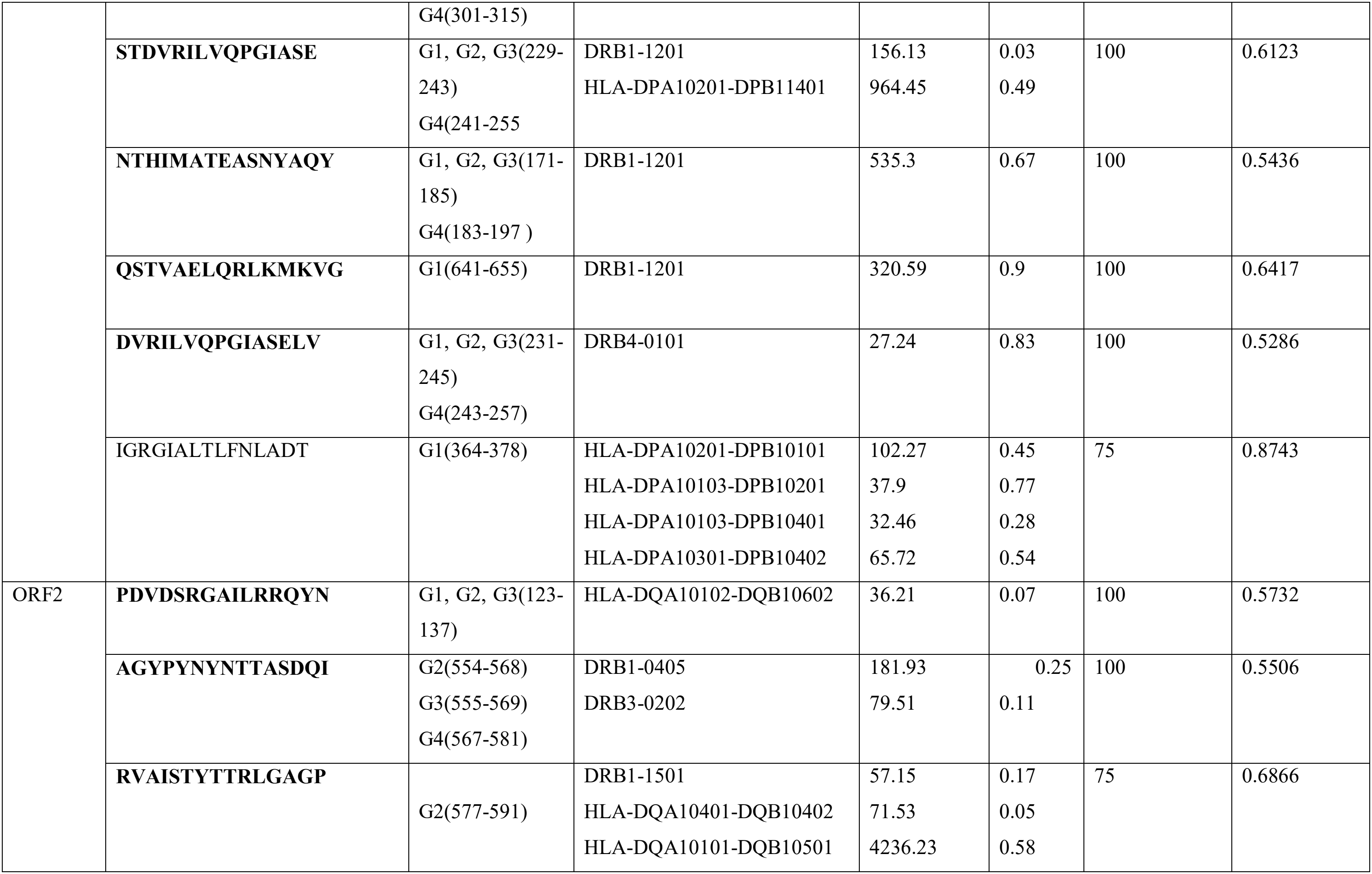
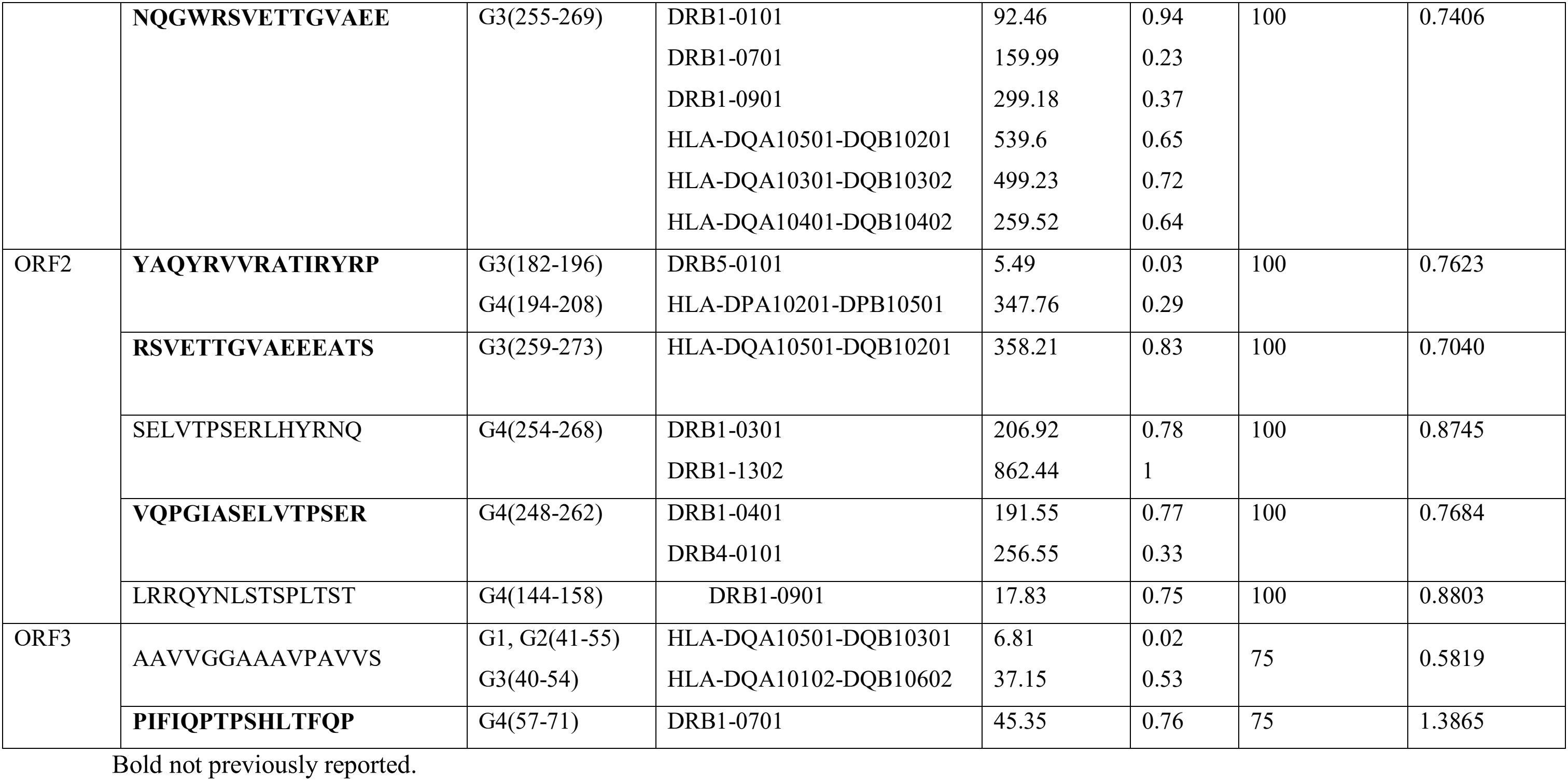
Selected ORF2 and ORF3 based HTL epitopes (G1-G4)

### Population coverage

The selected MHC-I restricted CTL and MHC-II restricted HTL epitopes showed average population coverage of 78.7% and 90.71%, respectively. The World coverage of MHC-I and MHC-II were estimated to be 85.63% and 99.26%, respectively (Fig. 7). Additionally, the estimated CTL population coverage in endemic regions was 73.86% in Central Africa, 79.1% in East Africa, 82.17% in East Asia, 76.19% in South Africa, 76.01% in South Asia, 72.99% in Southeast Asia and 83.65% in West Africa. Furthermore, the estimated HTL population coverage in endemic region was 99.72% in Central Africa, 99.8% in East Africa, 99.19% in East Asia, 32.1% in South Africa, 99.17% in South Asia, 99.93% in Southeast Asia and 99.5% in West Africa. Importantly, the epitopes including MHC-I restricted CTL-ORF2, “TPYTGALGL”, showed maximum coverage (43.87%) in West Africa. Similarly, MHC-I restricted CTL-ORF3 epitopes “AVPAVVSGV” and “AVVGGAAAV” showed highest population coverage (16.11%) in the South Africa. However, MHC-II restricted HTL-ORF2 epitopes “NQGWRSVETTGVAEE” and “NQGWRSVETSGVAEE” exhibited the highest coverage of 64.98% and 64.48% respectively, across the World. Furthermore, MHC-II restricted HTL-ORF3 epitope “AAVVGGAAAVPAVVS” presented the highest coverage 66.48% in West Africa, but interestingly no coverage was found for South Africa (Fig. 8, Supplementary Fig.s 1 and 2). Furthermore, the detailed epitope wise population coverage in endemic regions is provided in table 4.

**Fig. 7:**
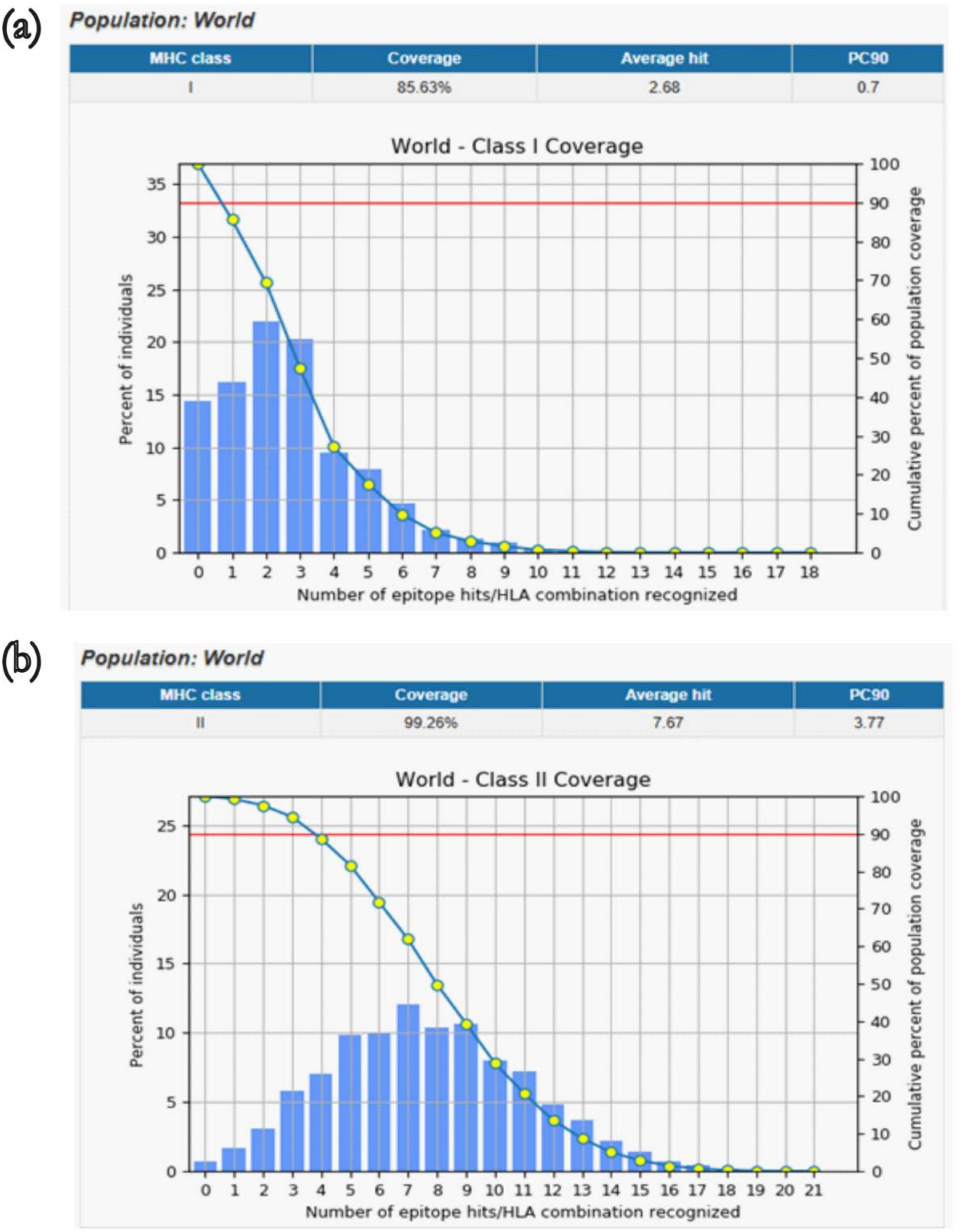
World population coverage of ORF2 and ORF3 based CTL and HTL epitopes (G1-G4)**. (a)** CTL epitopes, **(b)** HTL epitopes.

**Fig. 8.**
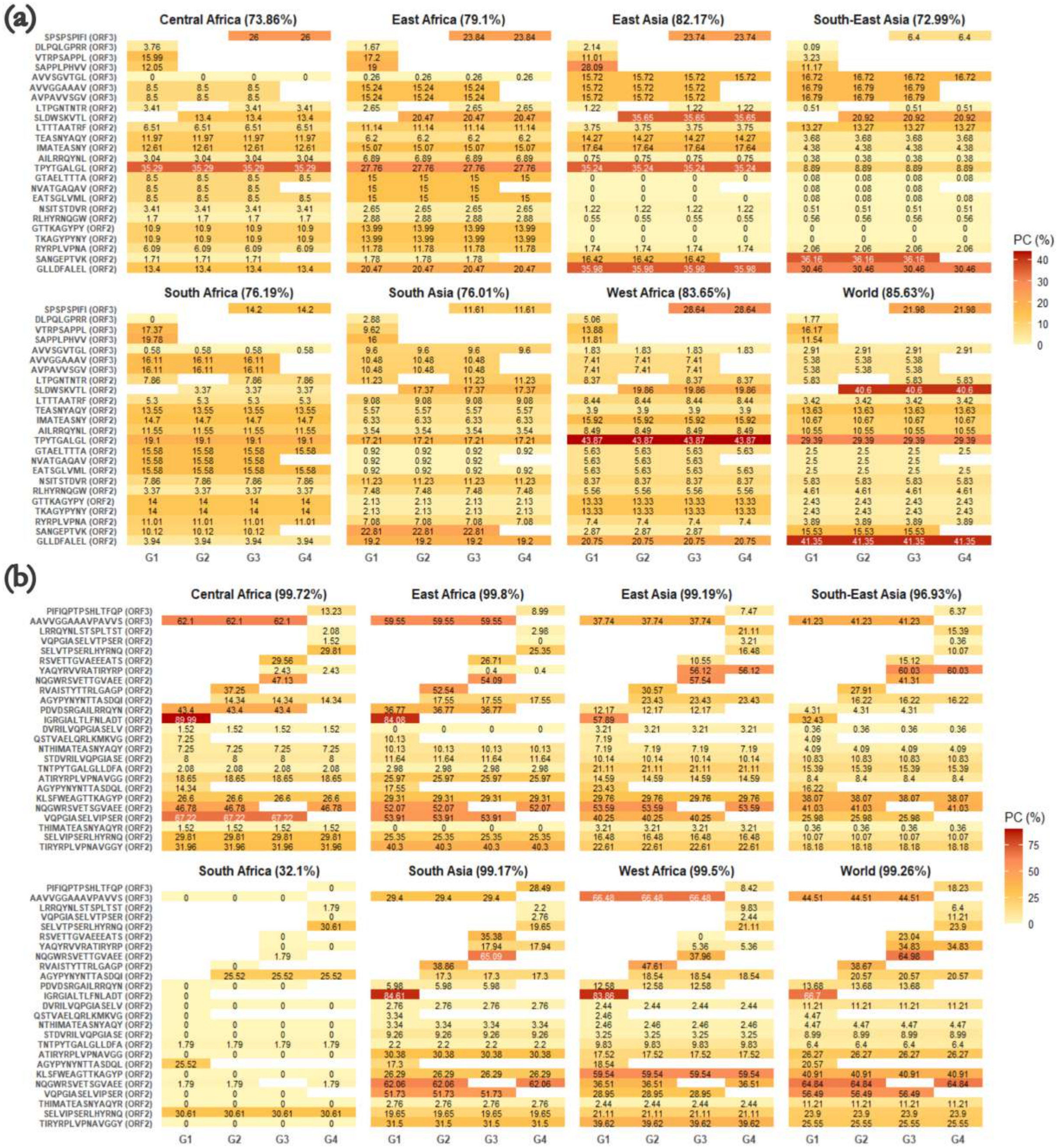
ORF2 and ORF3 based CTL and HTL epitopes (G1-G4) population coverage across seven endemic regions and globally. **(a)** CTL **(b)** HTL. Dark colored cells indicate high population coverage.

**Table 4:** Epitopes selected for multi-epitope vaccine construct design.

| **Multi-Epitope Vaccine Constructs** | **Epitope Types** | **Epitope Sequence** | **Protein** | **Domain/ Regions** | **Genotypes Coverage** | **Conservancy (%)** |
|---|---|---|---|---|---|---|
| MEV1 and MEV2 common epitopes | B Cell | PYNYNTTA | ORF2 | P | G3 | 100 |
|  |  | QDYDNQHEQ |  | P | G4 | 100 |
|  | HTL | DVRILVQPGIASELV |  | S | G1-G4 | 100 |
|  |  | RVAISTYTTRLGAGP |  | P | G2 | 75 |
|  |  | YAQYRVVRATIRYRP |  | S | G3-G4 | 100 |
| MEV1 specific | CTL | GLLDFALEL |  | S | G1-G4 | 100 |
|  |  | TKAGYPYNY |  | P | G1-G4 | 100 |
|  |  | RLHYRNQGW |  | S | G1-G4 | 100 |
|  |  | GTAELTTTA |  | M | G1-G4 | 100 |
|  |  | AVVSGVTGL | ORF3 | Functional domain | G1-G4 | 100 |
| MEV2 specific | CTL | TPYTGALGL | ORF2 | S | G1-G4 | 100 |
|  |  | SLDWSKVTL |  | P | G2,G3,G4 | 75 |
|  |  | LTPGNTNTR |  | M | G1,G3,G4 | 75 |
|  |  | NVATGAQAV |  | P | G1,G2,G3 | 75 |
|  |  | AVVGGAAAV | ORF3 | Functional domain | G1,G2,G3 | 75 |
|  |  | SPSPSPIFI |  | Proline rich region | G3,G4 | 100 |

### T-cell molecular docking

The molecular docking analysis of selected, MHC-I restricted CTL and MHC-II restricted HTL epitopes demonstrates the binding affinities ranging from −9.7 to -6.0 kcal/mol and from −9.7 to - 3.7 kcal/mol, respectively. Applying a binding energy threshold of −7.0kcal/mol, 15 ORF2 and 7 ORF3 CTL epitopes along with 16 ORF2 and 2 ORF3 HTL epitopes, were shortlisted for downstream analysis. MHC-I restricted CTL-ORF2 epitope (G2-G4) “SLDWSKVTL” exhibited the highest binding affinity −9.7 kcal/mol. While, MHC-I restricted CTL-ORF3 (G1-G3) epitopes “AVPAVVSGV” and “AVVGGAAAV”, regarded as conserved and highly antigenic were found with the highest binding affinities −9.0 kcal/mol and -8.5 kcal/mol, respectively. Notably, MHC-II restricted HTL-ORF2 epitope “KLSFWEAGTTKAGYP (G1-G4)” and “NQGWRSVETSGVAEE (G1, G2 and G4)” displayed the highest binding affinities −9.7 kcal/mol and −9.5 kcal/mol respectively. However, MHC-II restricted HTL-ORF3 (G1-G3) epitope “AAVVGGAAAVPAVVS” showed moderate binding affinity of −7.6 kcal/mol, (supplementary table S13 and S14). The post docking analysis including 3D complex, and 2D view, suggested broader immunological applicability in the human population (Fig.s 9,10).

**Fig. 9:**
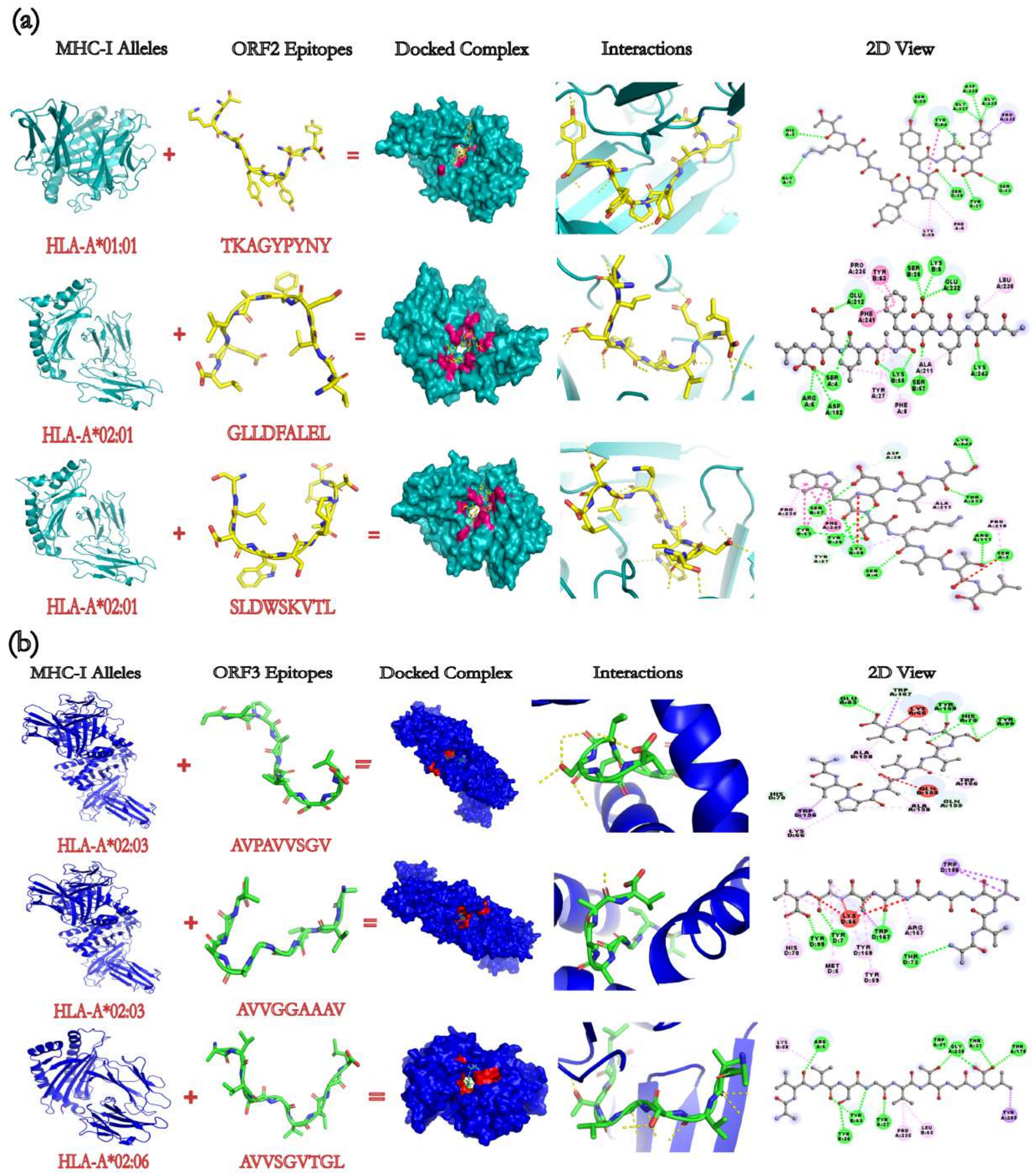
Molecular Docking visualization of CTL epitopes from ORF2 and ORF3, showing five insets: MHC-I alleles, epitopes, 3D complex, interactions and 2D view. **(a)** MHC-I ORF2 complexes. **(b)** MHC-I ORF3, complexes.

**Fig. 10:**
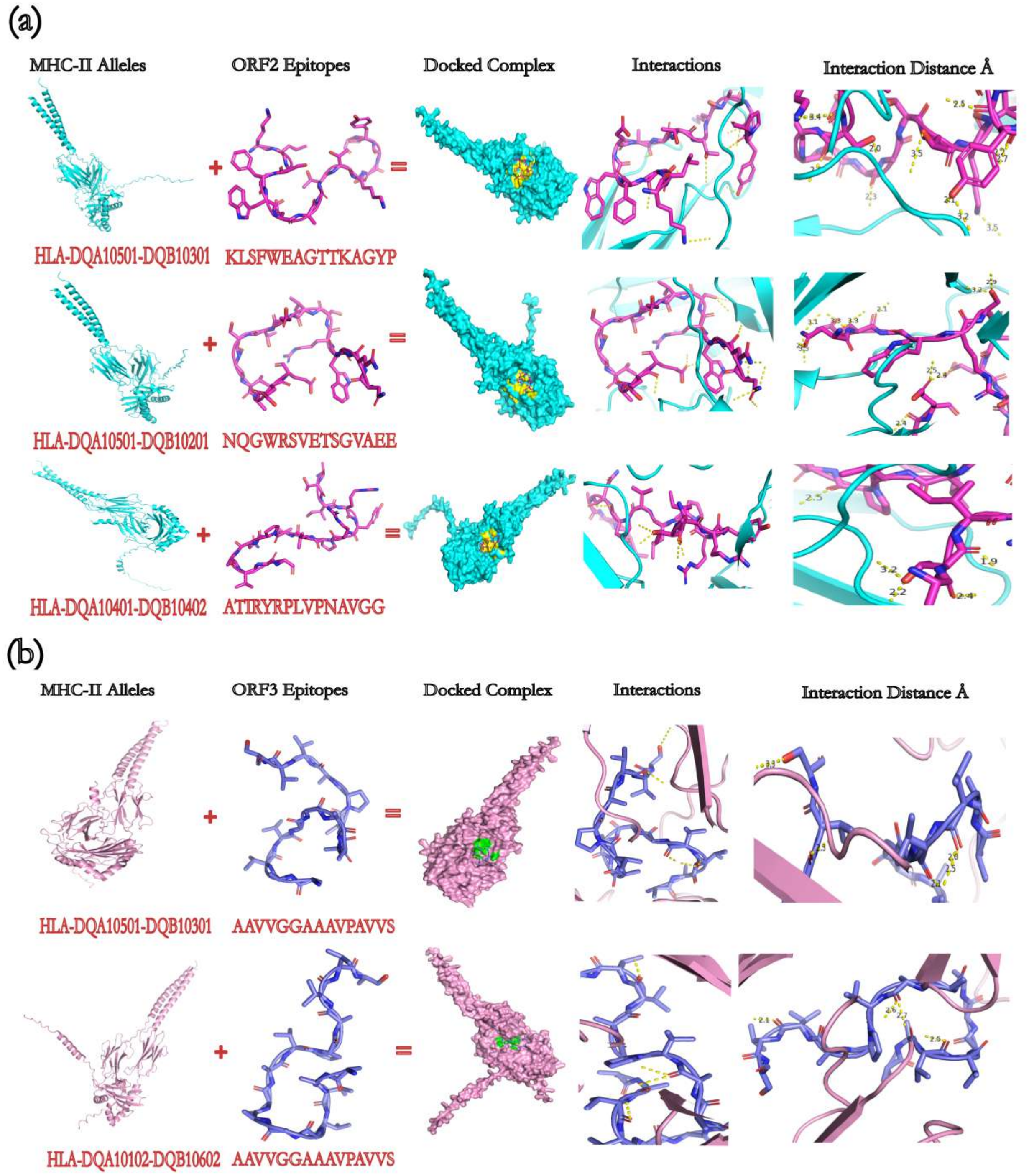
Molecular docking visualization of HTL epitopes from ORF2 and ORF3 showing five insets: MHC-II alleles, epitopes, 3D complex, interactions and interaction distance. **(a)** MHC-II ORF2 complex. **(b)** MHC-II ORF3 complexes.

### Cytokine induction analysis

Cytokine induction analysis across HTL ORF2 and ORF3 epitopes revealed that, total 10 epitopes were IFN-γ inducers and 08 epitopes were IL-4 inducers. Interestingly, only 03 epitopes of ORF2 including STDVRILVQPGIASE, PDVDSRGAILRRQYN and AGYPYNYNTTASDQI showed the dual inducing potential, by triggering both cellular and humoral responses.

### Multi-epitope vaccine construct designing

Two vaccine constructs, MEV1 and MEV2, were designed by combining the selected B-cell, CTL and HTL epitopes together with the bL12 ribosomal protein adjuvant, PADRE sequence, linkers (EAAK, AAY, GPGPG), along with 6xHis Tag (Fig. 11). Both vaccine constructs shared an identical set of B-cell and HTL epitopes, each comprising two ORF2 B-cell and three HTL epitopes, selected for their strong interactions and cytokine inducing potential. To evaluate distinct combinations of ORF2 and ORF3 derived CTL epitopes, each construct differed in their CTL epitope composition. MEV1 construct contain five CTL epitopes (four from ORF2 and one from ORF3), whereas MEV2 incorporated six CTL epitopes (four from ORF2 and two from ORF3) (Table 4). The resulting MEV1 and MEV2 constructs comprising of 286aa and 298aa, respectively.

**Fig. 11:**
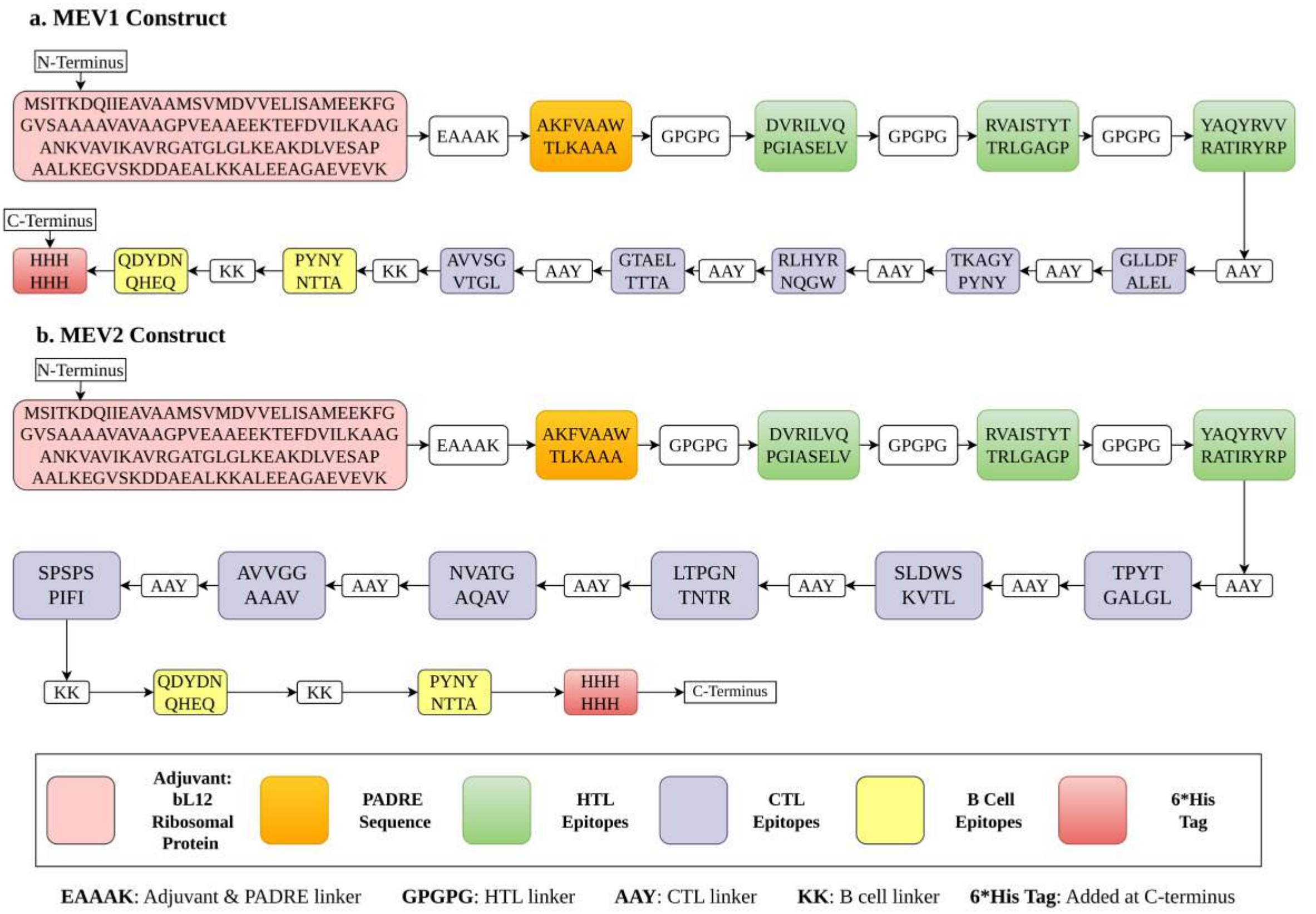
Designed multi-epitope vaccine constructs schematic representation **(a)** MEV1 sequence **(b)** MEV2 sequence.

### Characterization and homology assessment

The constructs showed slight variation in the immunological score; MEV1 exhibited higher antigenicity score (0.6236) as compared to MEV2 (0.5733). Furthermore, both constructs were predicted to be non-allergenic and non-toxin. However, comparative analysis of physiochemical properties revealed subtle differences between MEV1 and MEV2 constructs. The molecular weight of MEV2 (30.76 kDa) was found to be slightly higher than that of MEV1 (30.03 kDa). Both constructs exhibited low instability indices 22.16 and 24.22, respectively, indicating good stability, with high aliphatic indices 86.19 and 87.32, respectively, suggesting favorable thermostability. The isoelectric point (pI) values 7.11 and 7.83, respectively, reflected the neutral to basic nature of the both proteins. Furthermore, hydrophaticity analysis showed that MEV1 possessed a more negative GRAVY score (-0.102) than MEV2 (-0.009), indicating that MEV1 is slightly more hydrophilic. In addition, MEV2 exhibited a higher solubility score (0.616) than MEV2 (0.548), suggesting enhanced solubility behavior of MEV2 relative to MEV1. Overall, both vaccine constructs exhibited favorable immunological and physiochemical properties, supporting their potential as promising vaccine designs. Constructs were subjected against human proteome (TAXID ID: 9606), reveals no significant similarity ensuring the safety of both vaccine constructs.

### Structural modeling and validation

The secondary structure prediction of MEV1 construct (286 aa) revealed that 55.59% (159 aa) formed alpha-helices, 8.39% (24 aa) formed extended strands, 2.45% (7 aa) formed beta turns and 33.57% (96 aa) formed random coils. Similarly, in the MEV2 construct (298 aa), 45.56% (136 aa) formed alpha-helices, 11.41% (34 aa) formed extended strands, 4.03% (12 aa) formed beta turns and 38.93% (116 aa) formed random coils. Structural comparison of both vaccine construct profiles indicated slight variations in folding behavior of the protein (Fig. 12). Following tertiary structure modeling and refinement, structural validation through Ramachandaran plot showed that 94.3% residues of MEV1 and 94.5% residues, were in the favorable region (Fig. 13). The ERRAT quality score of MEV1 (83.97) and MEV2 (94.06), indicate that constructs possesses high resolution.

**Fig. 12:**
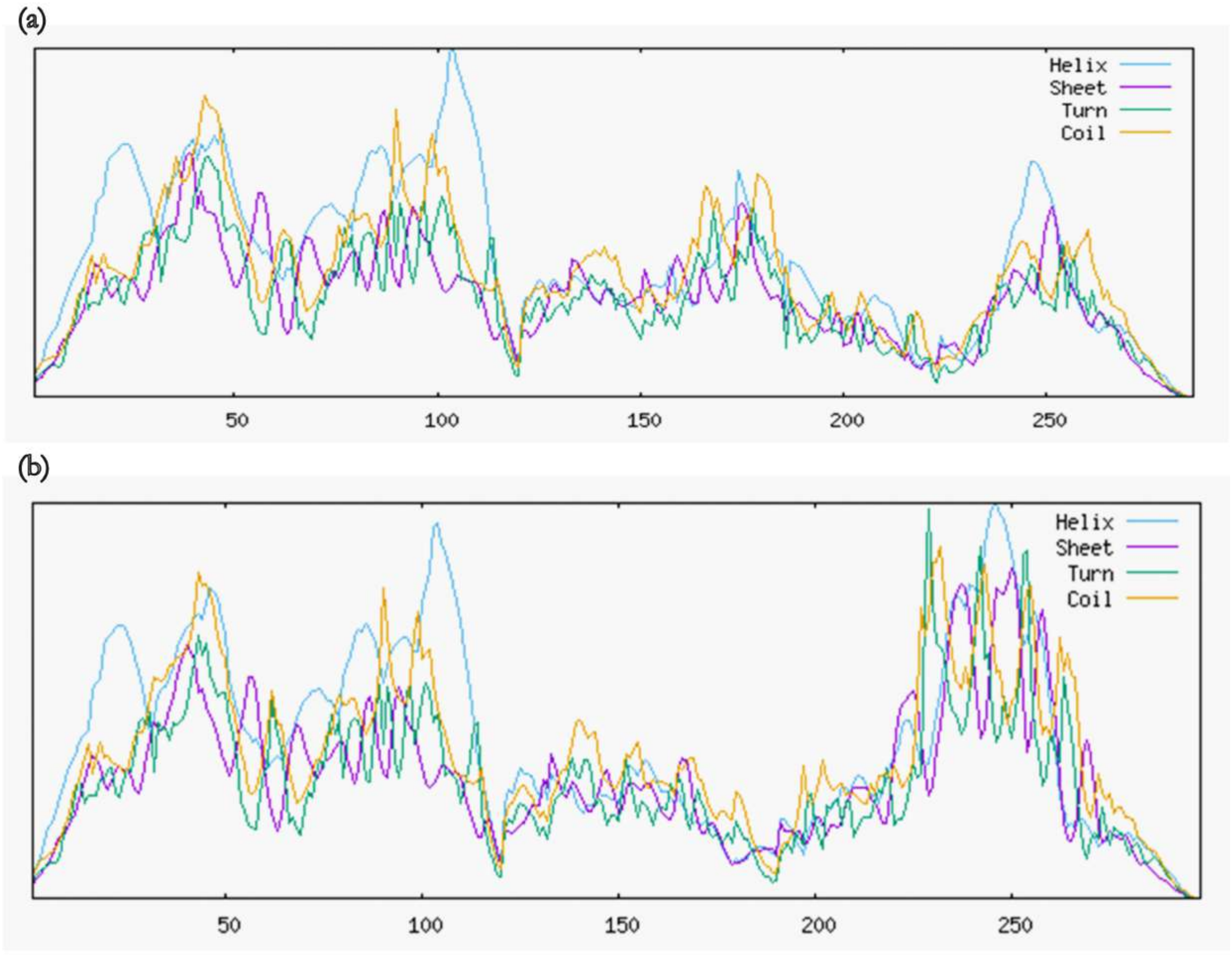
SOPMA-based secondary structure probability plot of vaccine constructs. **(a)** MEV1 **(b)** MEV2.

**Fig. 13:**
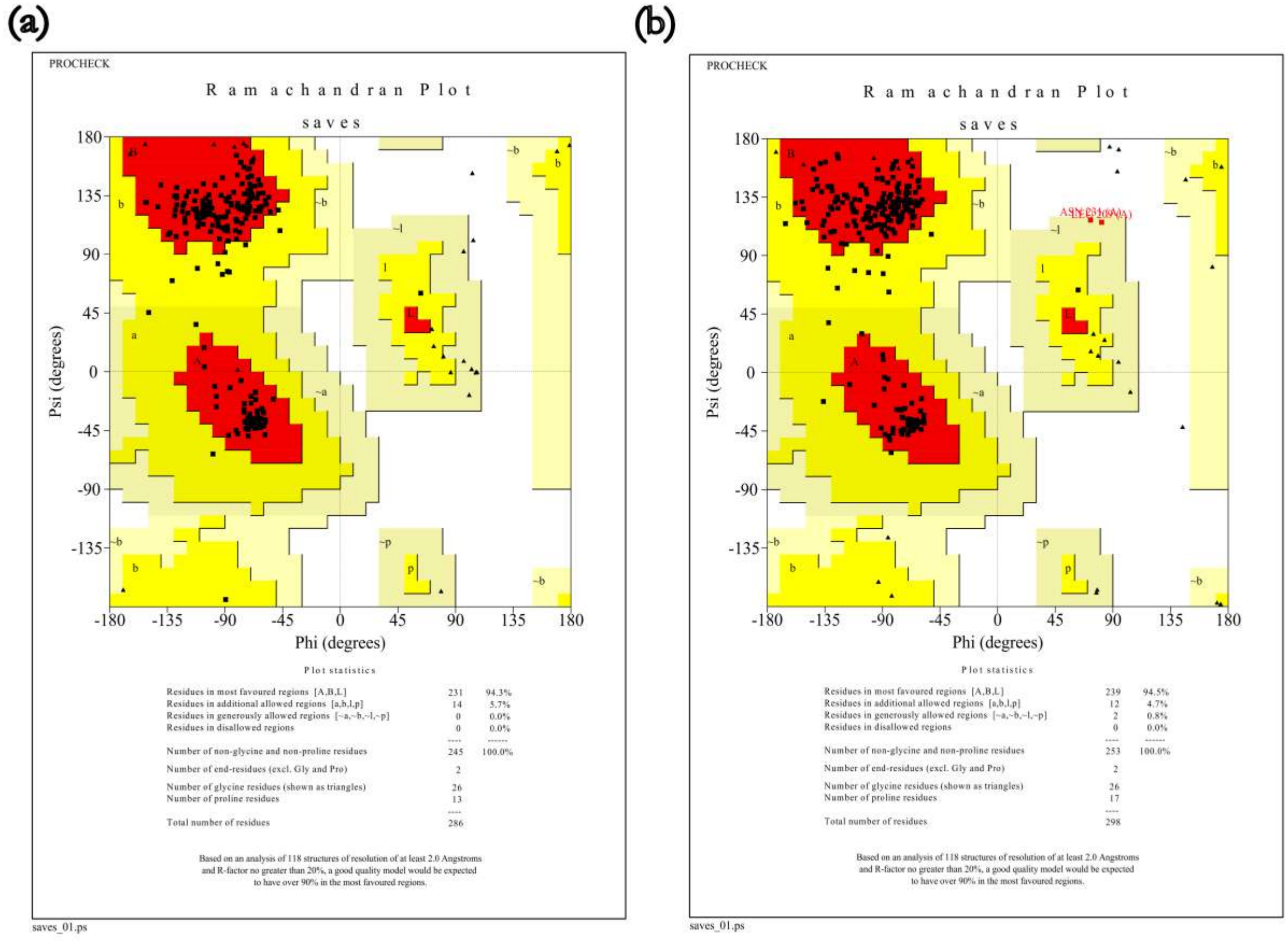
Tertiary structure validation through Ramachandaran plot **(a)** MEV1 **(b)** MEV2.

### Evaluation of interactions with Toll-like receptors

The binding energies of MEV1-TLR3 (-1288.7), MEV1-TLR4 (-1086.7), MEV2-TLR3 (-1226.0) and MEV2-TLR4 (-1459.6), indicated appropriate spatial orientation and binding interactions (Fig.s 14,15). Molecular dynamics simulation of 200 ns was performed to evaluate the structural stability, flexibility, compactness and solvent accessibility of the docked complexes. RMSD plots demonstrated that MEV1-TLR3 and MEV2-TLR4, attained stability after the initial rise and remained stable with slight fluctuations around 5-5.5 Å. While, MEV2-TLR3 exhibited stability around the 5.5-6 Å with sudden drop observed between approximately 100-120ns, after which it regained stability. In contrast, MEV1-TLR4 displayed higher fluctuations with sudden rise and drop, indicating comparatively lower stability. Notably, MEV1-TLR4 remained stable during the later stage of the simulation (Fig. 16a). In term of RMSF, analysis revealed distinct flexibility pattern among complexes. MEV1-TLR3 showed the lowest and most consistent fluctuations (0.3-1.0 nm), while MEV2-TLR3 followed a comparable pattern (0.3-1.0 nm), with a moderate increase up to □1.6 nm. MEV2-TLR4 initially showed higher fluctuations (□1.6-2.1 nm), which gradually decrease and stabilized at 0.4-0.8 nm before rising to □1.5 nm. In contrast, MEV1-TLR4 displayed highest flexibility among all complexes, declining from □2.6 nm to □0.7 nm, then progressive increasing up to □3.8 nm (Fig. 16b). Furthermore, radius of gyration (Rg) analysis was performed to assess the overall compactness of the complexes. MEV1-TLR3 and MEV2-TLR4 showed an initial decrease from □5.5nm to 3.5nm, followed by stabilization within 3-4 nm. MEV1-TLR4 exhibited higher fluctuation reaching up to □5 nm followed by relatively minor fluctuations between 3-4 nm. In contrast, the MEV2-TLR3 displayed consistent fluctuations around 3-4 nm. Overall findings, suggested that all complexes kept their structural integrity and compactness during the simulation period (Fig. 16c). In addition, SASA analysis showed that all complexes exhibited an initial decrease from □520 nm^2^ to 420 nm^2^ until equilibration, followed by relatively stable trajectories thereafter. MEV1-TLR3 and MEV2-TLR4, exhibited moderate fluctuations between 420-460 nm^2^, whereas MEV2-TLR3 displayed higher values (440-480 nm^2^), indicating the highest solvent exposure and relatively reduced compactness. In contrast, MEV1-TLR4 showed comparatively lower SASA (400-440 nm^2^, decreasing to 360 nm^2^ at certain frames), suggesting a compact structure (Fig. 16d). Finally, hydrogen bond analysis further supported the stability trends observed in RMSD, RMSF, Rg and SASA profiles, revealing strong intermolecular interactions. MEV1-TLR3 formed highest number of hydrogen bonds (30-70), indicating most stable bonding pattern. MEV1-TLR4 showed comparatively fewer hydrogen bonds initially, followed by an increase in the later stage (10-80), suggesting progressive stabilization. Similarly, MEV2-TLR3 showed moderate hydrogen bonds (20-50), while MEV2-TLR4 displayed fewer but stable hydrogen bonds (10-30), throughout the simulation period (Fig. 16e).

**Fig. 14:**
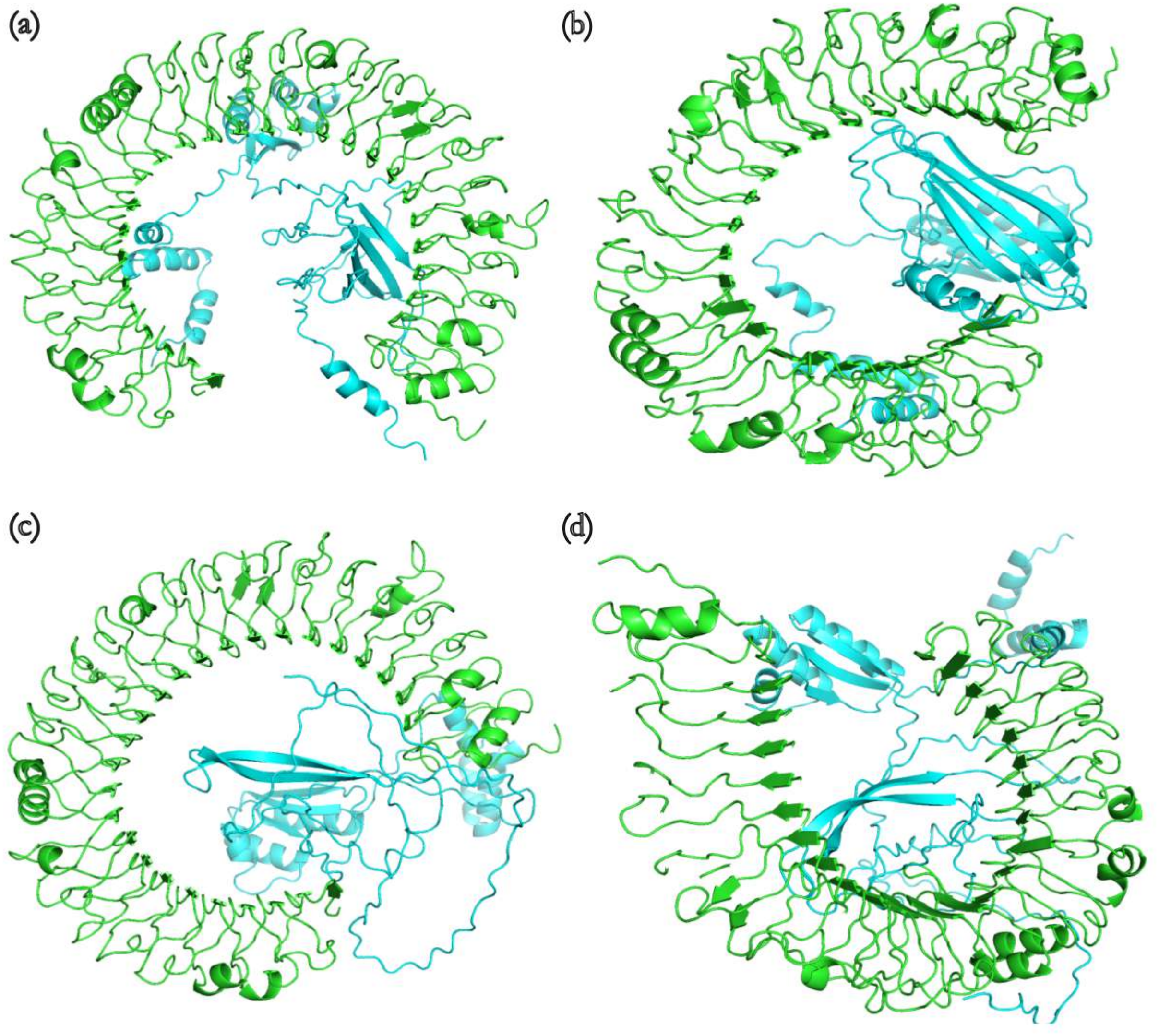
Three dimensional illustration of docked vaccine-receptor complexes showing vaccine constructs (green) and receptors (cyan). **(a)** MEV1-TLR3 **(b)** MEV1-TLR4 **(c)** MEV2-TLR3 **(d)** MEV2-TLR4.

**Fig. 15:**
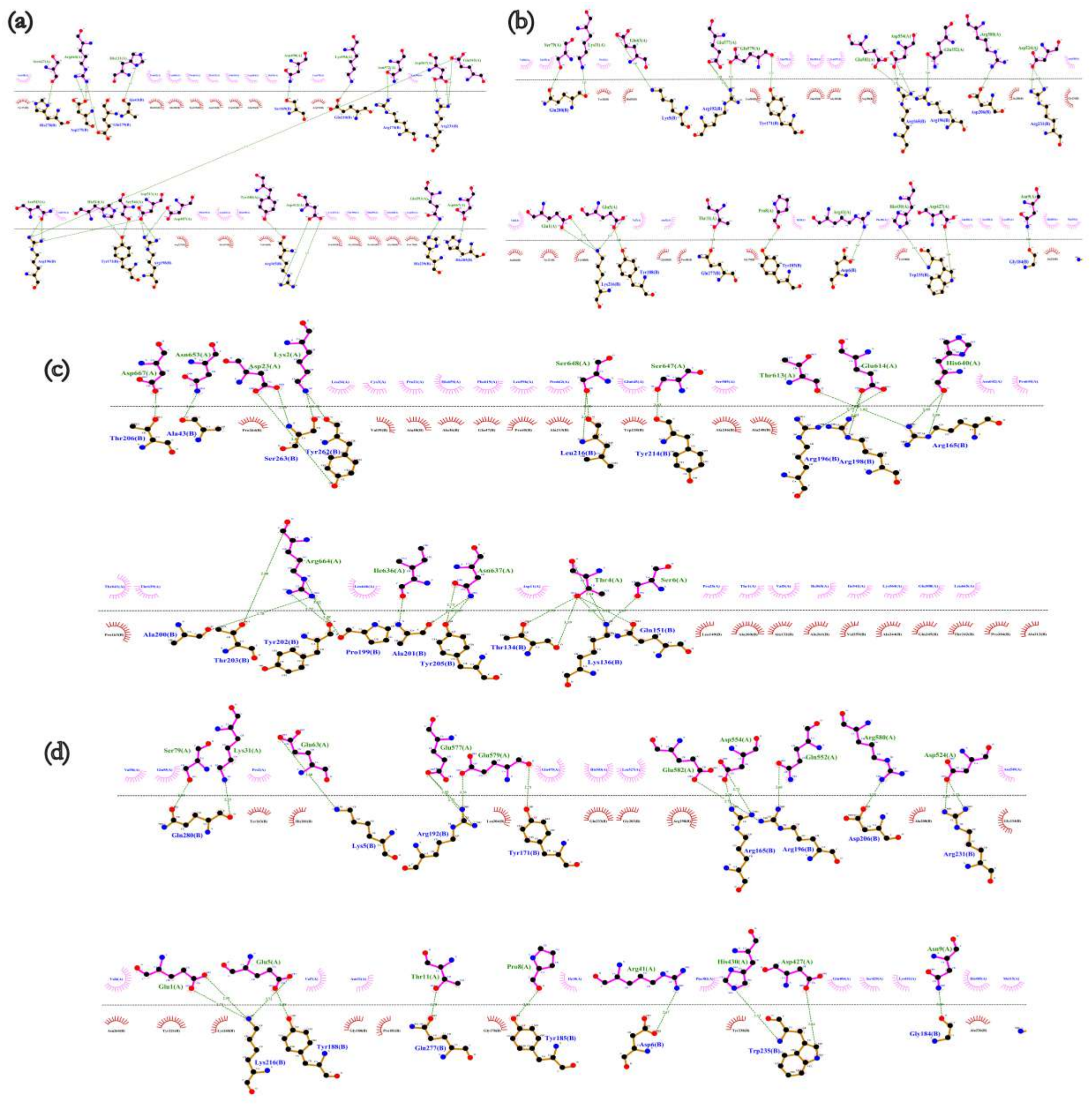
Two dimensional interactions of docked vaccine-receptor complexes. In each part the amino acid residues in upper panel (labeled with A) represent receptor and in lower panel (labeled with B) represent vaccine **(a)** MEV1-TLR3 **(b)** MEV1-TLR4 **(c)** MEV2-TLR3 **(d)** MEV2-TLR4.

**Fig. 16:**
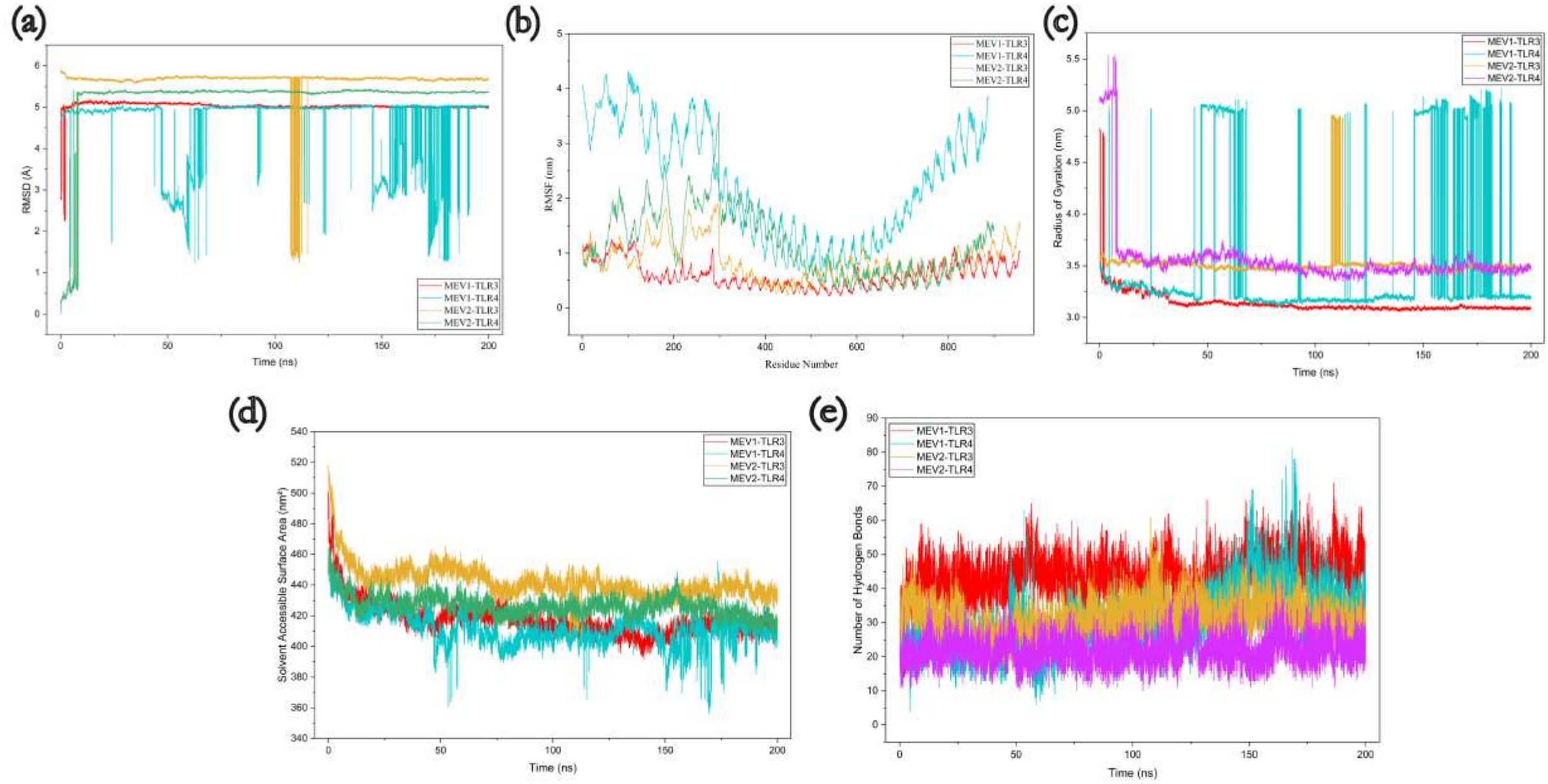
Molecular Dynamics Simulation **(a)** RMSD **(b)** RMSF **(c)** Rg **(d)** SASA **(e)** H-bond.

### Immune response

Both vaccine constructs induced an effective humoral immune response, with antigen levels peaking at 6.5-7.0 × 10^5^ antigen/mL. Subsequently, the primary and booster vaccination followed sharp decline indicating the clearance of antigen effectively (Fig. 17a). Along with antigen dynamics of the immunization, rapid increase was observed in the level of antibodies including IgM, IgG1, IgG2, IgM + IgG and IgG1 + IgG2. In addition, B-cell population reached at their maximum level of 750-780 cells/mm^3^ after 60-70 days, followed by gradual decline. However, significant population present until the end of simulation, with MEV2 showing a slightly higher B-cell population than MEV1 (Fig. 17b). Furthermore, B-cell population per state, exhibited peaked at 750-800 cell/mm^3^ in both vaccine constructs with slight enhancement in MEV2 (Fig. 17c). Moreover, the PLB (plasma B cell) population and associated antibody isotypes, highlighted the differentiation of activated B cells into antibody-secreted plasma cells. The elevated peaks values were recorded at approximately 70-85 cell/mm^3^, indicating highest immune response after booster immunization. Overall, these higher peak values of antibodies including IgM, IgG1, IgG2 and IgM + IgG, reveals effective antibody production and humoral immune activation (Fig. 17d). Beyond the humoral response, both constructs elicit efficient and robust cellular immune response. Specifically, natural killer (NK) cell profile demonstrated fluctuations between 310-380 cells/mm^3^ (Fig. 18a). Moreover, helper T cell population, indicates sharp increase of approximately 11,500-12,000 cells/mm^3^, followed by antigen exposure and booster immunization (Fig. 18b). Importantly, elevated TH cell population indicates enhanced immune regulation as they involve in activating the B cell, cytotoxic cells and cytokine secretion. Likewise, cytotoxic T cell (TC) population, exhibited relatively stable cell count around 1100 cells/mm^3^ during the simulation, suggesting that both MEV1 and MEV2 constructs capable of inducing cellular immune response (Fig. 18c). Additionally, cytokine profile showed multiple elevated peaks of cytokines including IL-4, IL12, TGF-β, TNF-α, IL-6, IL18, IL23 and the most prominent of them were IFN-γ ( 4.0 × 10^5^ ng/mL) and IL-2 ( 7.0 × 10^5^ ng/mL), indicating active immune signaling followed by booster immunization (Fig. 18d). However, during the later stage of the simulation period, sharp decline in the cytokine level was observed. Overall, the immune simulation showed that MEV1 and MEV2 induced strong humoral and cellular immune responses, with MEV2 exhibited slightly higher B-cell population and cytokine levels than MEV1.

**Fig. 17:**
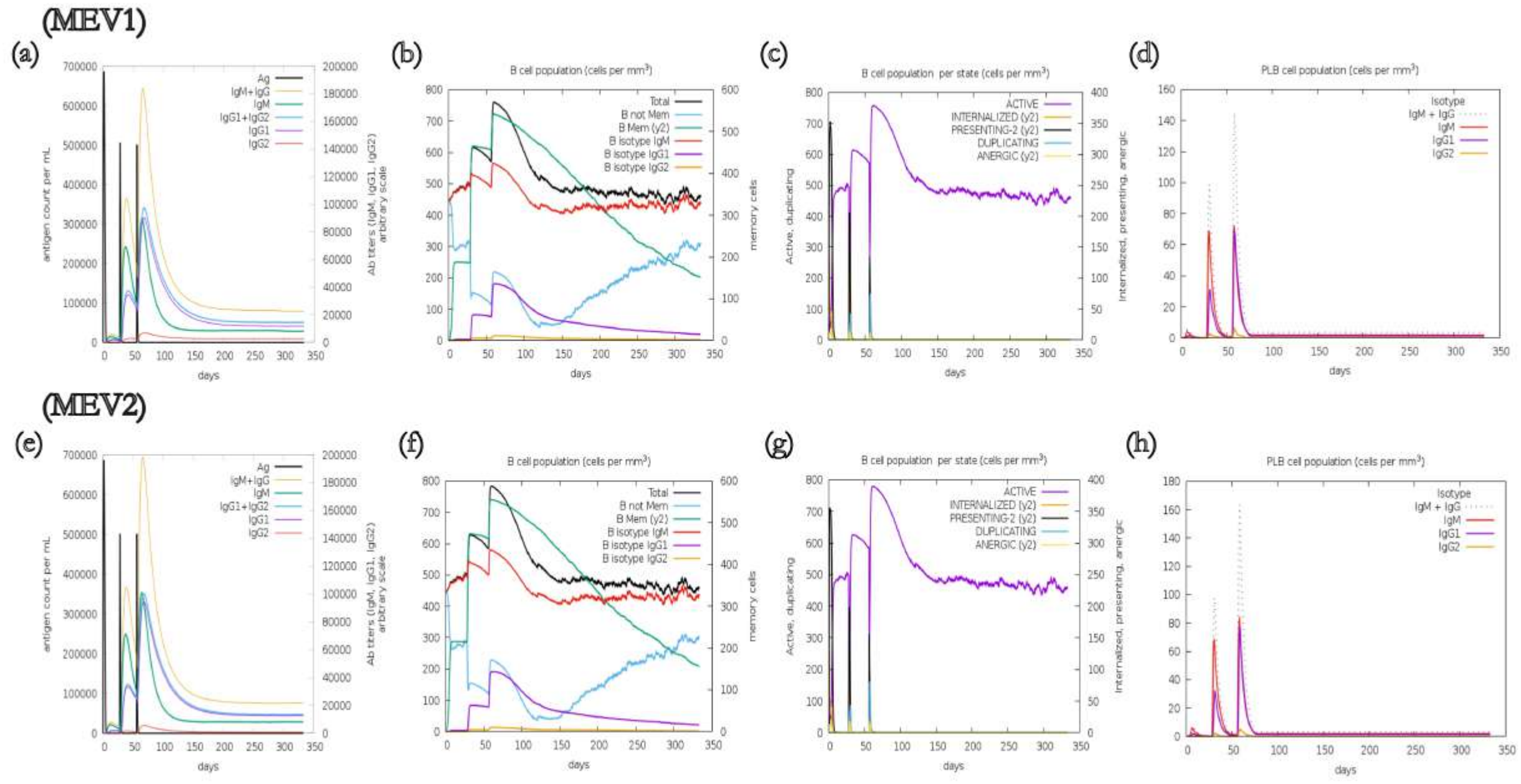
Humoral Immune Response of MEV1 (**a-d**) and MEV2 (**e-h**). **(a, e)** Antigen count **(b, f)** B-cell population **(c, g)** B-cell population per state **(d, h)** PLB cell population.

**Fig. 18:**
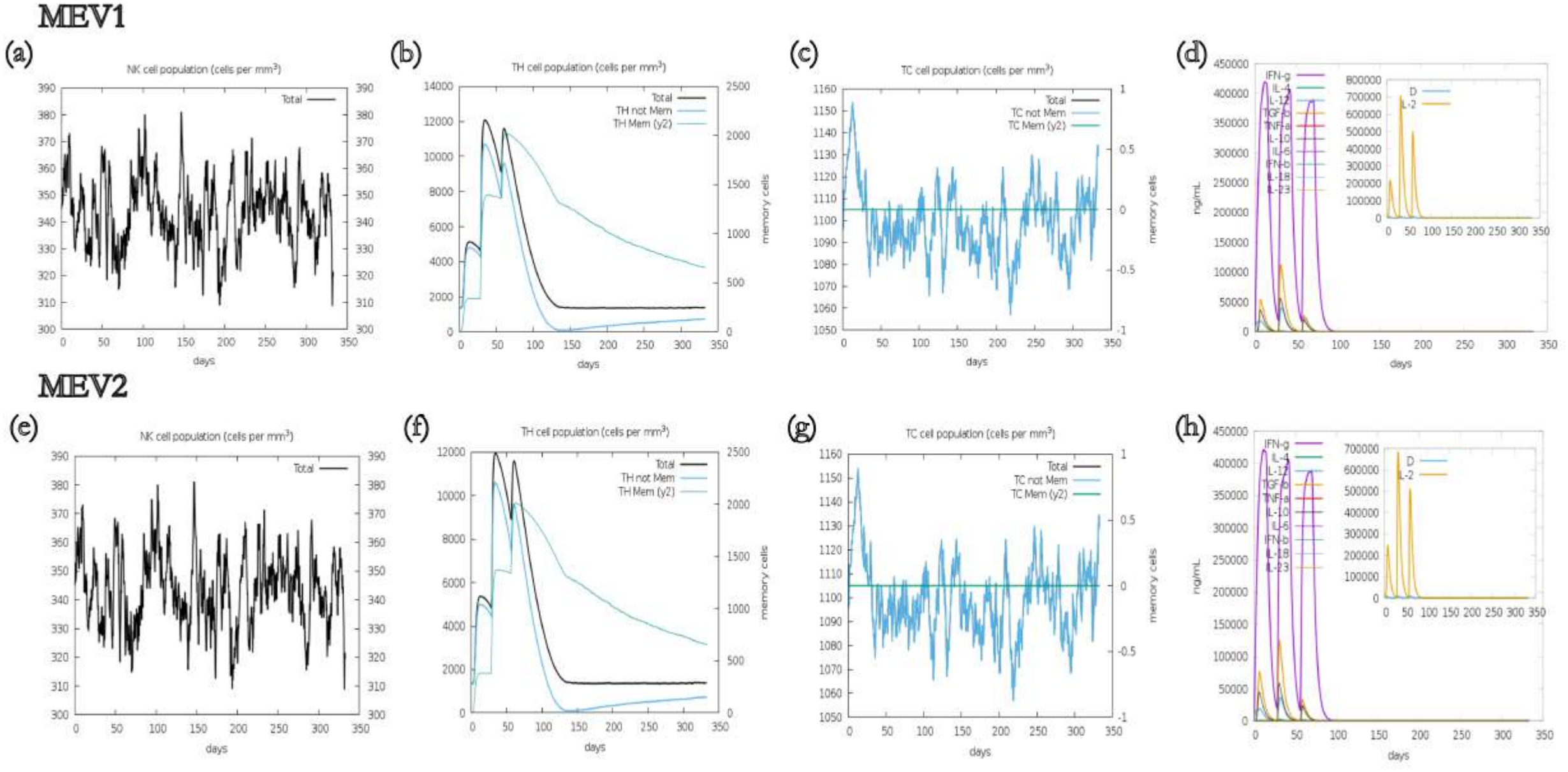
Cellular Immune response of MEV1 **(a-d**) and MEV2 (**e-h**). **(a, e)** NK cell population, **(b, f)** TH cell population, **(c, g)** TC cell population, **(d, h)** Cytokines profile.

### Codon optimization and in-silico cloning

The reverse translated sequences of MEV1 and MEV2 achieved the same CAI value of 0.9609, indicating favorable expression compatibility with *Homo sapiens*. Furthermore, the optimized sequences of MEV1 (72.02%) and MEV2 (72.59%) exhibited subtle difference in GC content. For expression analysis, in silico cloning was carried out using restriction enzymes (HindIII and XhoI) and pcDNA3.1(+) vector. The resulting recombinant plasmids were 6221 bp and 6257 bp in size for MEV1 and MEV2, respectively. The cloned insert of both vaccine constructs is highlighted within the recombinant plasmids (Fig. 19).

**Fig. 19:**
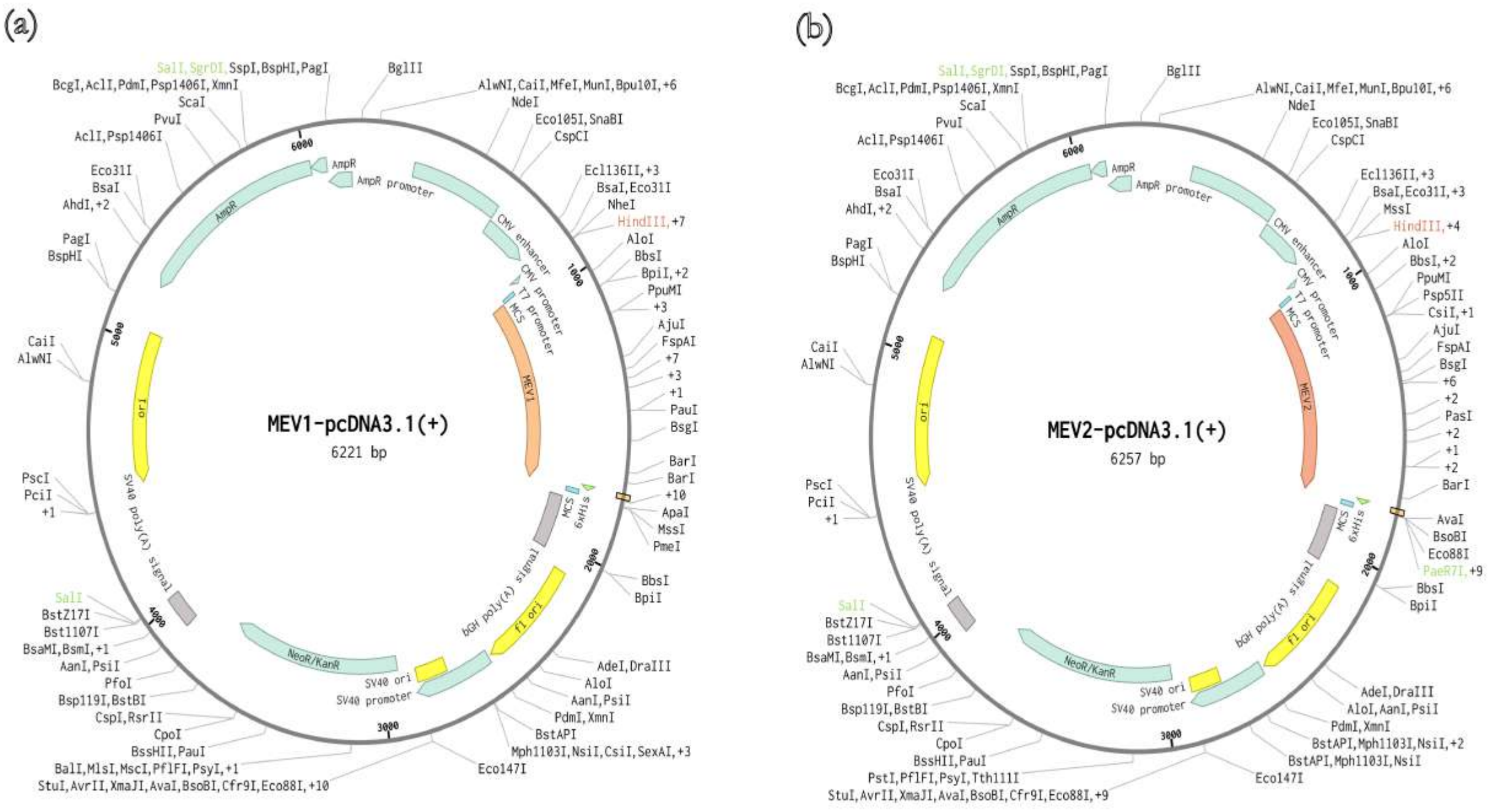
In-silico cloning of MEV1 and MEV2 into pcDNA3.1(+). **(a)** MEV1-pcDNA 3.1(+) **(b)** MEV2-pcDNA 3.1 (+).

## Discussion

Hepatitis E Virus (HEV) remains significant global health concern, as it is main cause of acute viral hepatitis. HEV exhibits genetic diversity (G1-G8), with the distinct epidemiological and host-association profiles of genotypes 1-4. HEV genetic diversity makes it challenging to develop vaccines capable of eliciting broad and effective immune responses, highlighting the potential of conserved and antigenic regions as target of vaccine design. In-silico based vaccine studies have increasingly explored combinations of immunogenic properties, to broaden the predicted response (Mortazavi 2024, Wei 2025)]. Previous immunoinformatics based studies on HEV, have supported the viability of multi-epitope vaccine design, targeting structural protein, to enhance antigenic breadth of the vaccine constructs (Anwar 2023, Lu 2024). The key contribution of this study lies in the comparative analysis of two vaccine constructs through structural, immunological and expression design analyses, which we designed using predicted novel, conserved and antigenic epitopes from HEV capsid (ORF2) and multifunctional phosphoprotein ORF3) across genotypes (1-4), including the zoonotic genotypes 3 and 4. The study further evaluated Worldwide population coverage, coverage across HEV endemic region coverage, alongside interaction analysis of immunogenic epitopes.

The initial screening of the B-cell epitopes predicts 117 ORF2 and 32 ORF3 epitopes, from which 16 immunogenic epitopes (12 from ORF2 and 4 from ORF3), were selected. All the selected epitopes were antigenic, non-allergenic, non-toxin and conserved across HEV (G1-G4). Notably, two B-cell epitopes were identified in ORF2-P domain which constitutes the protruding surface of capsid and a major antigenic region which is the target of neutralizing antibodies (Yamashita 2009). The identification of Asn562 (562N) residue within one of ORF2-P domain epitope (^558^PYNYNTTA^565^), is particularly noteworthy, as this residue has previously been associated with neutralization (Xu 2021). Similarly, one of the ORF3 epitope (^105^PSAPPLPHVVDLPQLGPRR^123^) contains the PSAP motif, associated with virion release, through interaction with cellular machinery (Kenney 2015). Hence, the inclusion of ORF3 epitopes in vaccine constructs may enhance the immunological relevance, alongside the immune response elicited by ORF2 epitopes. Although, no exact matches for B-cell epitopes were not found in the IEDB database, but some of the selected epitopes showed partial sequence similarity with previously reported HEV studies (Wang 2017, Samavia 2022). Additionally, selected B-cell epitopes further evaluated through molecular docking with their target immune receptor (antibodies), to investigate their structural interactions. Epitopes interacts with various antibody residues including Lys, Glu, Gln, Asp, Thr, Tyr, Trp, Gly, Pro, Ser, suggesting a strong binding orientations at the interface.

Furthermore, CTL and HTL immunogenic epitopes were evaluated against 54 HLA alleles, comprising 27 MHC-I and 27 MHC-II alleles, which supports broader immune regulation. In this study, initially we identified 963 CTL and 417 HTL epitopes from structural proteins (ORF2 and ORF3) across HEV (G1-G4). Subsequently, only 24 CTL and 25 HTL epitopes were selected for further analysis. Among the selected immunogenic T-cell (CTL and HTL) epitopes, some of them were considered noteworthy, as they had not previously reported or experimentally validated. While, several of selected CTL and HTL epitopes were consistent with previously reported epitopes, providing additional confirmation and prioritization rather than relying solely on prediction tools (Nouri 2019, Mohammed 2021, Rao 2025).

Furthermore, population coverage of MHC-I restricted CTL and MHC-II restricted HTL epitopes, showed average coverage of 78.7% and 90.71% respectively. The World coverage of MHC-I and MHC-II were estimated to be 85.63% and 99.26%, respectively. Subsequently, population coverage of CTL and HTL across endemic regions showed variations (32.1% to 99.8%), because HLA allele frequencies vary among different populations and may influence the predicted applicability of proposed vaccine. Previously reported 99.97%, combined (CTL and HTL) population coverage in Asian regions (Rao 2025). Additionally, interaction analysis revealed that 22 CTL and 18 HTL epitopes exhibits binding energies (≤ −7.0 kcal/mol) and strong interactions with their relevant HLA alleles. The spatial orientation and surface accessibility of epitopes are important in their recognition by the immune system (Xing 2011). Additionally, among HTL epitopes, three HTL ORF2 epitopes (STDVRILVQPGIASE, PDVDSRGAILRRQYN and AGYPYNYNTTASDQI) showed the dual cytokine induction (IFN-γ and IFN-4), potentially triggering both cellular and humoral responses.

The integration of B and T-cell epitopes derived from structural proteins (ORF2 and ORF3), across HEV (G1-G4), into multi-epitope vaccine constructs (MEV1 and MEV2), provides strategic framework for targeting antiviral immunity and providing broader immune coverage. All the selected epitopes were combined with an adjuvant, PADRE and appropriate linkers, to support immunogenicity and structural organization of the constructs. Similarly, various studies have employed the same approaches in multi-epitope vaccine studies to enhance the performance of the designed vaccine constructs (Anwar 2023, Lu 2024). Both vaccine constructs were predicted to be antigenic with score of 0.6236 for MEV1 and 0.5733 for MEV2, showing comparatively higher antigenicity for MEV1. Both constructs were also predicted to be non-allergenic, non-toxin and no significant similarity to the human proteome reduce the likelihood of autoimmune cross-reactivity. Furthermore, both constructs showed comparable secondary and tertiary structural quality by structural validation through Ramachandaran plot showing MEV1 94.3% and MEV2 94.5% residues in the favorable region, which is comparable to reported 86% residues (Anwar 2023). Higher number of residues in our study, supports the stereo chemical consistency of the predicted structure.

TLR-mediated interaction analysis provides additional insight into mechanistic perspective on the potential suitability and immunological behavior of the vaccine constructs. The molecular dynamic simulations further supported the structural stability of vaccine-TLR complexes (MEV1-TLR3, MEV1-TLR4, MEV2-TLR3, MEV2-TLR4) throughout the trajectories (200ns). The combined analysis including RMSD, RMSF, Rg, SASA and H-bond, reveal that docked complexes maintained their structural integrity during simulation, with MEV1-TLR3 showing the most stable behavior. Similar vaccine studies against MERS-CoV and dengue virus, support the use of dynamic analysis as a complementary approach to docking (Joshi 2023, Morgan 2024). Humoral and cellular immune response analysis demonstrated that both vaccine constructs MEV1 and MEV2, may stimulate strong immune responses. Although, MEV2 exhibited a slightly enhanced simulated immune response than MEV1. Similar findings have been reported for multi epitope vaccine against Langya henipavirus, in which immune simulation predicted antibody production and cytokine responses (Ahmad 2024). Furthermore, codon optimization and in-silico cloning into pcDNA3.1(+) presented a potential mammalian expression strategy. Both vaccine constructs exhibit a codon adaptation index (CAI) of 0.9606, indicating favorable predicted adaptation to codon against selected expression host.

Recently, a study reported mRNA based HEV vaccine covering genotypes 1-4 targeting only ORF2 capsid protein with antigenicity threshold score ≥ 0.4, considered only 4 MHC-I and 11 MHC-II alleles with world population coverage 75.87% and endemic region coverage rang 22.16% - 82.58% based on combined data of both types of alleles (Khonza 2026). In contrast, our design targets both ORF2 and ORF3 with higher epitopes screening antigenicity score (≥ 0.5) and used molecular docking of selected B-cell, CTL and HTL epitopes as double screening check. We used broader panel of 54 MHC-I and MHC-II alleles supporting wide population coverage. Our findings on population coverage, calculated for MHC-I and MHC-II alleles separately, presented 85.63% (CTL), 99.26% (HTL) world population coverage. While the endemic region coverage ranges 72.99% - 85.63% for CTL and 32.10% - 99.93% for HTL showed comparatively wide population coverage. Our receptor selection reflects both adjuvant-receptor relevance and the antiviral, interferon-driven signaling (Lee 2014, Chen 2021).

Overall, this integrated computational analysis provides complementary evidences for the designed HEV vaccine constructs, from epitope prediction, screening, selection, immune coverage to structural stability, receptor interaction and expression feasibility. These findings establish a rationale for prioritizing both constructs for subsequent experiment evaluation. Moreover, in-vivo and in-vitro studies are essential for determining the safety and effectiveness of the proposed vaccine constructs.

## Conclusion

Immunoinformatics emerges as promising approach widely used in designing a multi-epitope vaccine constructs. In this study, we designed two pan genotypic multi-epitope vaccine constructs (MEV1 and MEV2) against human restricted (genotype 1,2) and zoonotic hepatitis E virus (genotypes 3, 4). Epitopes screening criteria was employed to identify potential B-cell and T-cell (CTL and HTL) epitopes, that were antigenic, non-allergenic, non-toxin, conserved and also showed broad HLA-binding potential. Furthermore, selected B-cell epitopes showed docking interaction with ORF2 reported antibodies while CTL and HTL epitopes demonstrated docking interaction alongside wide world population coverage 85.63% (CTL), 99.26% (HTL) with endemic region coverage ranges 72.99% - 85.63% for CTL and 32.10% - 99.93% for HTL. Notably, HTL epitopes STDVRILVQPGIASE, PDVDSRGAILRRQYN and AGYPYNYNTTASDQI showed dual cytokine inducing potential. Our results indicate that, both designed vaccine constructs have good physiochemical and immunological properties. Subsequently, strong and stable binding interactions with toll-like receptors was shown through molecular docking and molecular dynamic simulations. Moreover, immune simulation and in-silico cloning revealed additional insight into their predicted immune potential and expression feasibility. Overall, our study demonstrated that designed vaccine constructs, can be a promising vaccine candidates providing broad immunity against both human restricted and zoonotic HEV genotypes. However, in-vivo and in-vitro validation of both vaccine constructs is strongly suggested.

## Authors’ contributions

T.I. Conceptualization, methodology, supervision, project administration, review and editing; H.I. Investigation, methodology, visualization, data curation, analysis and writing; S.A., R.Z., S.H.T., S.A. and T.A. Data retrieval and curation; A.N. and A.Z. Review & editing.

## Acknowledgments

We would like to acknowledge Mr. Hamid Arsalan, Software Engineer, TBS GmbH Kaiserslautern, for technical support in Molecular Dynamics Simulation analysis.

## Data sharing

Data supporting the findings in this study are available upon request from the corresponding author.

