## Supplemental Table 1 for "A pan-genotypic multiepitope vaccine against human restricted and zoonotic hepatitis E virus genotypes"

### Supplementary Data

**Table-S1:** MHC-I Alleles

| MHC-I Alleles | PDB ID’s |
| --- | --- |
| HLA-A*01:01 | 6MPP |
| HLA-A*02:01 | 4U6Y |
| HLA-A*02:03 | 30X8 |
| HLA-A*02:06 | 30XR |
| HLA-A*03:01 | 9ASF |
| HLA-A*11:01 | 5WJN |
| HLA-A*30:01 | 6J1W |
| HLA-A*68:01 | 6PBH |
| HLA-A*68:02 | 4I48 |
| HLA-B*07:02 | 6AT5 |
| HLA-B*08:01 | 7NUI |
| HLA-B*15:01 | 6UZP |
| HLA-B*35:01 | 4LNR |
| HLA-B*44:02 | 1M6O |
| HLA-B*44:03 | 4JQX |
| HLA-B*51:01 | 1E27 |
| HLA-B*53:01 | 7R7V |
| HLA-B*58:01 | 5VWH |

**Table-S2:** MHC-II alleles from IPD-IMGT/HLA database

| Sr # | MHC-II Alleles | Accession Numbers |
| --- | --- | --- |
| 1. | HLA-DRB1*01:01 | HLA00664 |
| 2. | HLA-DRB1*03:01 | HLA00671 |
| 3. | HLA-DRB1*04:01 | HLA00685 |
| 4. | HLA-DRB1*04:05 | HLA00690 |
| 5. | HLA-DRB1*07:01 | HLA00719 |
| 6. | HLA-DRB1*09:01 | HLA00749 |
| 7. | HLA-DRB1*12:01 | HLA00789 |
| 8. | HLA-DRB1*13:02 | HLA00798 |
| 9. | HLA-DRB1*15:01 | HLA00865 |

| | | |
|---|---|---|
| 10. | HLA-DRB3*02:02 | HLA00895 |
| 11. | HLA-DRB4*01:01 | HLA00905 |
| 12. | HLA-DRB5*01:01 | HLA00915 |
| 13. | HLA-DQA1*05:01/DQB1*02:01 | HLA00613/HLA00622 |
| 14. | HLA-DQA1*05:01/DQB1*03:01 | HLA00613/HLA00625 |
| 15. | HLA-DQA1*03:01/DQB1*03:02 | HLA00608/HLA00627 |
| 16. | HLA-DQA1*04:01/DQB1*04:02 | HLA00612/HLA00637 |
| 17. | HLA-DQA1*01:01/DQB1*05:01 | HLA00601/HLA00638 |
| 18. | HLA-DQA1*01:02/DQB1*06:02 | HLA00602/HLA00646 |
| 19. | HLA-DPA1*02:01/DPB1*01:01 | HLA00504/HLA00514 |
| 20. | HLA-DPA1*01:03/DPB1*02:01 | HLA00499/HLA00517 |
| 21. | HLA-DPA1*01:03/DPB1*04:01 | HLA00499/HLA00521 |
| 22. | HLA-DPA1*03:01/DPB1*04:02 | HLA00511/HLA00522 |
| 23. | HLA-DPA1*02:01/DPB1*05:01 | HLA00504/HLA00523 |
| 24. | HLA-DPA1*02:01/DPB1*14:01 | HLA00504/HLA00531 |

**Table-S3:** MHC-I HLA alleles grid box center coordinates (x, y, z)

| | | **Grid Box Center** | | |
|---|---|---|---|---|
| **Sr #** | **MHC-I Allele** | **Center X (Å)** | **Center Y (Å)** | **Center Z (Å)** |
| 1. | HLA-A*01:01 | -55.574 | -24.492 | 20.573 |
| 2. | HLA-A*02:01 | 2.23 | -0.059 | 9.689 |
| 3. | HLA-A*02:03 | 6.815 | -20.354 | -13.941 |
| 4. | HLA-A*02:06 | -27.476 | -0.495 | -19.894 |
| 5. | HLA-A*03:01 | -57.476 | -19.071 | 22.837 |
| 6. | HLA-A*11:01 | -32.724 | 8.392 | 115.505 |
| 7. | HLA-A*30:01 | -23.558 | 4.852 | -19.515 |

| | | | | |
|---|---|---|---|---|
| 8. | HLA-A*68:01 | -10.038 | 3.706 | -30.638 |
| 9. | HLA-A*68:02 | -13.745 | -11.924 | -16.532 |
| 10. | HLA-B*07:02 | -12.423 | 9.754 | -18.651 |
| 11. | HLA-B*08:01 | -13.256 | 13.146 | 28.324 |
| 12. | HLA-B*15:01 | 12.721 | 31.868 | 18.347 |
| 13. | HLA-B*35:01 | -12.79 | -9.075 | 18.22 |
| 14. | HLA-B*44:02 | 12.967 | 9.055 | 36.83 |
| 15. | HLA-B*44:03 | 11.943 | -9.009 | 18.696 |
| 16. | HLA-B*51:01 | 12.439 | 32.17 | 37.18 |
| 17. | HLA-B*53:01 | -12.314 | 8.942 | -18.164 |
| 18. | HLA-B*58:01 | -12.613 | -8.841 | 17.858 |

**Table-S4:** MHC-II HLA alleles grid box center coordinates (x, y, z)

| | | **Grid Box Center** | | |
|---|---|---|---|---|
| **Sr #** | **MHC-II Allele** | **Center X (Å)** | **Center Y (Å)** | **Center Z (Å)** |
| 1. | HLA-DRB1*01:01 | -8.034 | 6.374 | 3.952 |
| 2. | HLA-DRB1*03:01 | -10.326 | -1.024 | 0.2 |
| 3. | HLA-DRB1*04:01 | -6.077 | 7.818 | 2.557 |
| 4. | HLA-DRB1*04:05 | -4.712 | 8.267 | 6.894 |
| 5. | HLA-DRB1*07:01 | -10.218 | 3.291 | 0.716 |

| | | | | |
| --- | --- | --- | --- | --- |
| 6. | HLA-DRB1*09:01 | -10.565 | 0.523 | -0.988 |
| 7. | HLA-DRB1*12:01 | -8.388 | 6.077 | -0.891 |
| 8. | HLA-DRB1*13:02 | -1.782 | 8.156 | 5.141 |
| 9. | HLA-DRB1*15:01 | -9.992 | 2.84 | -1.153 |
| 10. | HLA-DRB3*02:02 | -2.103 | 1.059 | 10.348 |
| 11. | HLA-DRB4*01:01 | -10.137 | -4.818 | 1.074 |
| 12. | HLA-DRB5*01:01 | -2.184 | 2.366 | 8.967 |
| 13. | HLA-DQA1*05:01/DQB1*02:01 | 0.968 | 4.629 | 2.701 |
| 14. | HLA-DQA1*05:01/DQB1*03:01 | 1.496 | 4.48 | 1.349 |
| 15. | HLA-DQA1*03:01/DQB1*03:02 | -2.704 | 4.971 | -0.369 |
| 16. | HLA-DQA1*04:01/DQB1*04:02 | 0.104 | 5.156 | -1.94 |
| 17. | HLA-DQA1*01:01/DQB1*05:01 | 4.134 | 3.904 | -0.418 |
| 18. | HLA-DQA1*01:02/DQB1*06:02 | -3.757 | 3.962 | 1.306 |
| 19. | HLA-DPA1*02:01/DPB1*01:01 | -4.77 | 3.432 | 1.681 |
| 20. | HLA-DPA1*01:03/DPB1*02:01 | 3.537 | 3.972 | 1.839 |
| 21. | HLA-DPA1*01:03/DPB1*04:01 | 1.187 | 5.302 | -0.608 |
| 22. | HLA-DPA1*03:01/DPB1*04:02 | -3.885 | 3.259 | 2.738 |
| 23. | HLA-DPA1*02:01/DPB1*05:01 | -4.634 | 3.348 | 1.608 |
| 24. | HLA-DPA1*02:01/DPB1*14:01 | -4.633 | 3.362 | 1.878 |

**Table S5: Distribution of predicted B-cell epitopes across HEV genotypes (1-4)**

| HEV Genotypes | Sequence based Prediction (n) | | Structure based prediction (n) | |
| --- | --- | --- | --- | --- |
| | ORF2 | ORF3 | ORF2 | ORF3 |
| G1 | 15 | 4 | 12 | 4 |
| G2 | 14 | 4 | 14 | 2 |
| G3 | 16 | 5 | 16 | 5 |
| G4 | 17 | 4 | 13 | 4 |

**Table S6: B-cell conformational epitopes of ORF2 and ORF3 across HEV (G1-G4)**

| Proteins | Genotypes | Epitopes | No. of Residues |
| --- | --- | --- | --- |
| ORF2 | G1 | A:R2, A:P3, A:R4 | 3 |
| | | A:L17, A:P18, A:A19, A:P20, A:P21, A:P22, A:G23, A:Q24, A:P25, A:S26, A:G27, A:R28, A:R29 | 13 |
| | | A:H57, A:P58, A:T59, A:N60, A:P61, A:F62 | 6 |
| | | A:L14, A:P15, A:M16 | 3 |
| | | A:P5, A:I6, A:L7, A:L8, A:L9, A:L10, A:L11, A:M12, A:F13 | 9 |
| | | A:G31, A:R32, A:R33, A:S34, A:G35, A:G36, A:S37, A:G38, A:G39, A:G40, A:F41, A:G43, A:D44 | 13 |
| | | A:Y616, A:P617, A:A618, A:R619, A:A620, A:H621, A:T622, A:F623, A:D624, A:D625, A:F626, A:C627, A:P628, A:E629, A:C630, A:R631, A:P632, A:L633, A:G634, A:L635, A:G637, A:C638, A:A639, A:F640, A:Q641, A:S642, A:T643, A:V644, A:A645, A:E646, A:L647, A:Q648, A:R649, A:L650, A:K653 | 35 |
| | | A:V654, A:G655, A:K656, A:T657 | 4 |
| | | A:A63, A:P64, A:D65, A:V66, A:T67, A:A68, A:A69, A:A70, A:G71, A:A72, A:G73, A:P74, A:R75 | 13 |
| | | A:V46, A:D47, A:S48, A:Q49, A:P50, A:F51, A:A52, A:I53, A:P54, A:Y55, A:I56 | 11 |

| | |
| --- | --- |
| A:Q90, A:R93, A:P94, A:A95, A:A96, A:A97, A:S98, A:R99 | 8 |
| A:R101, A:P102, A:T103, A:T104, A:A105, A:G106, A:A107, A:A108, A:P109, A:L110, A:T111, A:A112, A:V113, A:A114, A:P115, A:A116, A:H117, A:D118, A:T119, A:P120, A:P121, A:V122, A:P123, A:D124, A:V125, A:D126, A:S127, A:R128, A:G129, A:A130, A:I131, A:L132 | 32 |
| A:Y354, A:F355, A:T356, A:S357, A:T358, A:N359, A:G360, A:N405, A:S463, A:V464, A:L465, A:R466, A:T476, A:A477, A:A478, A:E479, A:Y480, A:D481, A:Q482, A:S483, A:T484, A:Y485, A:G486, A:S487, A:S488, A:T489, A:G490, A:P491, A:V492, A:Y493, A:V494, A:S495, A:D496, A:S497, A:A511, A:R512, A:L514, A:D515, A:W516, A:T517, A:K518, A:V519, A:T520, A:L521, A:D522, A:G523, A:R524, A:P525, A:L526, A:S527, A:T528, A:I529, A:Q530, A:Q531, A:Y532, A:S533, A:K534, A:T535, A:F536, A:F537, A:V538, A:L541, A:G543, A:K544, A:L545, A:F547, A:E549, A:A550, A:G551, A:T552, A:T553, A:K554, A:A555, A:G556, A:Y557, A:P558, A:Y559, A:N560, A:Y561, A:N562, A:T563, A:T564, A:A565, A:S566, A:D567, A:Q568, A:L570, A:V571, A:E572, A:N573, A:A574, A:A575, A:G576, A:H577, A:R578, A:V579, A:A580, A:I581, A:S582, A:T583, A:Y584, A:T585, A:T586, A:S587, A:L588, A:G589, A:A590, A:G591, A:P592, A:V593, A:S594, A:A602, A:P603, A:H604, A:S605, A:V606, A:L607, A:A608, A:L609, A:L610, A:E611, A:D612, A:T613, A:M614 | 124 |
| A:A148, A:G150, A:L197, A:V198, A:P199, A:N200, A:A201, A:V202, A:G203, A:G204, A:S283, A:P284, A:V285, A:N286, A:S287, A:Y288, A:T289, A:N290, A:T291, A:P292, A:Y293, A:T294, A:G295, A:L297 | 24 |
| A:Q78, A:P79, A:A80, A:R81, A:P82 | 5 |

| | | | |
|---|---|---|---|
| | | A:G84, A:S85, A:A86, A:W87 | 4 |
| | | A:Q237, A:P238, A:G239, A:I240, A:A241 | 5 |
| | | A:S180, A:N181, A:N310, A:L311, A:T312, A:P313, A:G314, A:N315 | 8 |
| | | A:R333, A:G334, A:A335, A:D336, A:G337, A:T338, A:I425, A:A426, A:I427, A:P428, A:H429, A:D430 | 12 |
| | | A:G381, A:G382, A:L383, A:P384, A:T385 | 5 |
| ORF2 | G2 | A:R2, A:P3, A:P5, A:L6, A:L7, A:L8, A:L9, A:F10, A:L11, A:L12, A:F13 | 11 |
| | | A:G31, A:R32, A:R33, A:S34, A:G35, A:G36, A:T37, A:G38, A:G39, A:G40, A:F41, A:W42, A:G43, A:D44, A:R45, A:V46, A:D47, A:S48, A:Q49, A:P50, A:F51, A:A52, A:I53, A:P54, A:Y55, A:I56 | 26 |
| | | A:L14, A:P15, A:M16, A:L17, A:P18, A:A19, A:P20, A:P21, A:T22, A:G23, A:Q24, A:P25, A:S26, A:G27, A:R28 | 15 |
| | | A:H57, A:P58, A:T59, A:N60, A:P61, A:F62, A:A63, A:P64, A:D65, A:V66, A:A67, A:A68, A:A69, A:S70, A:G71, A:S72, A:G73, A:P74, A:R75 | 19 |
| | | A:V653, A:G654, A:K655, A:T656, A:R657 | 5 |
| | | A:R88, A:D89, A:Q90, A:A91, A:Q92, A:R93, A:P94, A:S95, A:A96, A:A97, A:S98, A:R99 | 12 |
| | | A:L76, A:R77, A:Q78, A:P79, A:A80, A:R81, A:P82, A:L83, A:G84, A:S85, A:T86 | 11 |
| | | A:R459, A:P460, A:F461, A:S462, A:V463, A:L464, A:R465, A:A476, A:A477, A:E478, A:Y479, A:D480, A:Q481, A:S482, A:T483, A:Y484, A:G485, A:S486, A:S487, A:T488, A:G489, A:P490, A:V491, A:Y492, A:I493, A:S494, A:D495, A:S496, A:V509, A:A510, A:R511, A:S512, A:L513, A:D514, A:W515, A:S516, A:K517, A:V518, A:T519, A:L520, A:D521, A:G522, A:R523, A:P524, A:L525, A:P526, A:T527, A:V528, A:E529, A:Q530, A:Y531, A:S532, A:K533, A:T534, A:F535, A:F536, A:V537, A:P557, A:Y558, A:N559, | 139 |

| | | | |
|---|---|---|---|
| | | A:Y560, A:N561, A:T562, A:T563, A:A564, A:S565, A:D566, A:Q567, A:L569, A:I570, A:E571, A:N572, A:A573, A:A574, A:G575, A:H576, A:R577, A:V578, A:A579, A:T582, A:Y583, A:T584, A:T585, A:L587, A:G588, A:A589, A:G590, A:P591, A:V592, A:A601, A:P602, A:R603, A:S604, A:A605, A:L606, A:A607, A:L608, A:L609, A:E610, A:D611, A:T612, A:F613, A:D614, A:Y615, A:P616, A:G617, A:R618, A:A619, A:H620, A:T621, A:F622, A:D623, A:D624, A:F625, A:C626, A:P627, A:E628, A:C629, A:A631, A:L632, A:G633, A:L634, A:G636, A:C637, A:A638, A:F639, A:Q640, A:S641, A:T642, A:V643, A:A644, A:E645, A:L646, A:Q647, A:R648, A:L649, A:K650, A:V651, A:K652 | |
| | | A:S330, A:A331, A:R332, A:G333, A:A334, A:D335, A:G336, A:T337, A:A338, A:T355, A:G356, A:L357, A:N358, A:G359, A:V360, A:G361, A:E362, A:G381, A:L382, A:P383, A:T384, A:E385, A:L386, A:I387, A:S388, A:S389, A:A390, A:G391, A:G392, A:Q393, A:L394, A:F395, A:Y396, A:R398, A:K410, A:L411, A:Y412, A:T413, A:S414, A:V415, A:E416, A:N417, A:A418, A:Q419, A:Q420, A:D421, A:K422, A:G423, A:V424, A:A425, A:I426, A:P427, A:H428, A:D429, A:I430 | 55 |
| | | A:A148, A:V198, A:P199, A:N200, A:A201, A:V202, A:G203, A:G204, A:V285, A:N286, A:S287, A:Y288, A:T289, A:N290, A:T291, A:P292, A:Y293 | 17 |
| | | A:R101, A:P102, A:A103, A:T104, A:A105, A:G106, A:A107, A:A108, A:A109, A:L110, A:T111, A:Q237, A:P238, A:G239, A:I240 | 15 |
| | | A:A116, A:H117, A:D118, A:T119 | 4 |
| | | A:P123, A:D124, A:V125, A:D126, A:S127, A:R128 | 6 |
| ORF2 | G3 | A:L17, A:P18, A:A19, A:P20, A:P21, A:A22, A:G23, A:Q24, A:P25, A:S26, A:G27, A:R28, A:R29, A:R30 | 14 |

| | |
|---|---|
| A:R93, A:P94, A:S95, A:A96, A:A97, A:P98, A:R99 | 7 |
| A:M652, A:V654, A:G655, A:K656 | 4 |
| A:G31, A:R32, A:R33, A:S34, A:G35, A:G36, A:A37, A:G38, A:G39, A:G40, A:F41, A:W42, A:G43, A:D44, A:R45, A:V46, A:D47, A:S48, A:Q49, A:P50, A:F51 | 21 |
| A:A5, A:V6, A:L7, A:L8, A:L9, A:L10, A:F11, A:V12, A:L13, A:L14, A:P15, A:M16 | 12 |
| A:H57, A:P58, A:T59, A:N60, A:A63, A:A64, A:D65, A:V66, A:V67, A:S68, A:Q69, A:P70, A:G71, A:A72, A:G73, A:T74, A:R75, A:P76, A:R77 | 19 |
| A:D89, A:S91, A:Q92 | 3 |
| A:R460, A:P461, A:F462, A:S463, A:V464, A:L465, A:L475, A:T476, A:A477, A:A478, A:E479, A:Y480, A:D481, A:Q482, A:T483, A:T484, A:Y485, A:G486, A:S487, A:S488, A:T489, A:N490, A:P491, A:M492, A:Y493, A:V494, A:S495, A:D496, A:T497, A:V498, A:A509, A:V510, A:A511, A:R512, A:S513, A:L514, A:D515, A:W516, A:S517, A:K518, A:V519, A:T520, A:L521, A:D522, A:G523, A:R524, A:P525, A:L526, A:T527, A:T528, A:I529, A:Q530, A:Q531, A:Y532, A:S533, A:K534, A:T535, A:F536, A:Y537, A:V538, A:E549, A:A550, A:G551, A:T552, A:T553, A:K554, A:A555, A:P558, A:Y559, A:N560, A:Y561, A:N562, A:T563, A:A565, A:L570, A:I571, A:E572, A:N573, A:A574, A:A575, A:G576, A:H577, A:R578, A:V579, A:A580, A:S582, A:T583, A:Y584, A:T585, A:T586, A:S587, A:L588, A:G589, A:A590, A:G591, A:P592, A:T593, A:S594, A:H604, A:S605, A:L607, A:A608, A:L610, A:E611, A:D612, A:T613, A:I614, A:D615, A:Y616, A:P617, A:A618, A:R619, A:A620, A:H621, A:T622, A:F623, A:D624, A:D625, A:F626, A:C627, A:P628, A:E629, A:C630, A:R631, A:T632, A:L633, A:G634, A:L635, A:G637, A:C638, A:A639, A:F640, | 144 |

| | | | |
|---|---|---|---|
| | | A:Q641, A:S642, A:T643, A:I644, A:A645, A:E646, A:L647, A:Q648, A:R649, A:L650, A:K651, A:K653 | |
| | | A:T342, A:T343, A:V401, A:V402, A:S403, A:A404, A:N405, A:G406, A:E407 | 9 |
| | | A:S145, A:V147, A:A148, A:S149, A:G150, A:T151, A:V198, A:P199, A:N200, A:A201, A:V202, A:G203, A:G204, A:G282, A:S283, A:P284, A:V285, A:N286, A:S287, A:Y288, A:T289, A:N290, A:T291, A:P292, A:Y293, A:T294, A:G295, A:R328, A:H329, A:R330, A:L331, A:R332, A:R333, A:G334, A:A335, A:D336, A:G337, A:T338, A:A339, A:E340, A:L375, A:A376, A:D377, A:T378, A:L379, A:L380, A:G381, A:G382, A:L383, A:P384, A:T385, A:E386, A:L387, A:I388, A:S389, A:S390, A:Q421, A:D422, A:K423, A:G424, A:I425, A:T426, A:I427, A:P428, A:H429, A:D430, A:I431, A:D432, A:L433, A:G434, A:D435 | 71 |
| | | A:A52, A:L53, A:P54, A:Y55, A:I56 | 5 |
| | | A:T218, A:P219, A:T220, A:S221, A:V222, A:D223, A:M224, A:N225, A:S226 | 9 |
| | | A:Q78, A:P79, A:P80 | 3 |
| | | A:G106, A:A107, A:A108, A:P109, A:L110, A:T111, A:Q237, A:P238, A:G239, A:I240, A:A241 | 11 |
| | | A:S102, A:A103, A:P104, A:A105 | 4 |
| | | A:A356, A:G357, A:T358, A:N359, A:G360, A:V361, A:G362, A:E363 | 8 |
| ORF2 | G4 | A:M1, A:N2, A:N3, A:M4 | 4 |
| | | A:F5, A:F6, A:C7, A:S8, A:V9, A:H10 | 6 |
| | | A:V26, A:L27, A:L28, A:P29, A:M30, A:L31, A:P32, A:A33, A:P34, A:P35, A:A36, A:G37, A:Q38, A:P39, A:S40, A:G41, A:R42, A:R43, A:R44 | 19 |
| | | A:G45, A:Q46, A:A47, A:G48, A:C49, A:G50, A:G51, A:G52, A:F53, A:W54, A:G55, A:D56, A:R57 | 13 |
| | | A:A19, A:L20, A:L21, A:L23, A:L24, A:F25 | 6 |
| | | A:G11, A:D12, A:A13, A:T14, A:M15 | 5 |

| | |
|---|---|
| A:A75, A:S76, A:D77, A:I78, A:P79, A:A80, A:A81, A:A82, A:G83, A:T84, A:G85, A:A86, A:R87, A:P88, A:R89 | 15 |
| A:V666, A:G667, A:K668, A:T669, A:R670, A:E671, A:Y672 | 7 |
| A:R105, A:P106, A:A107, A:A108, A:S109, A:T110 | 6 |
| A:H69, A:P70, A:T71, A:N72, A:P73, A:F74 | 6 |
| A:V58, A:D59, A:S60, A:Q61, A:P62, A:F63, A:A64, A:L65, A:P66, A:Y67, A:I68 | 11 |
| A:Q90, A:P91, A:I92 | 3 |
| A:P473, A:F474, A:S475, A:V476, A:L477, A:R478, A:T488, A:A489, A:A490, A:E491, A:Y492, A:D493, A:Q494, A:T495, A:T496, A:Y497, A:G498, A:S499, A:S500, A:T501, A:N502, A:P503, A:M504, A:Y505, A:V506, A:S507, A:D508, A:T509, A:S523, A:R524, A:S525, A:L526, A:D527, A:W528, A:S529, A:K530, A:V531, A:T532, A:L533, A:D534, A:G535, A:R536, A:P537, A:L538, A:T539, A:T540, A:I541, A:Q542, A:Q543, A:Y544, A:S545, A:K546, A:T547, A:F548, A:Y549, A:V550, A:L553, A:G555, A:K556, A:T564, A:T565, A:K566, A:A567, A:G568, A:Y569, A:P570, A:Y571, A:N572, A:Y573, A:N574, A:T575, A:T576, A:A577, A:S578, A:D579, A:Q580, A:L582, A:I583, A:E584, A:N585, A:A586, A:A587, A:G588, A:H589, A:R590, A:C592, A:S594, A:T595, A:Y596, A:T597, A:T598, A:N599, A:L600, A:G601, A:S602, A:G603, A:P604, A:V605, A:S606, A:A614, A:P615, A:H616, A:S617, A:A618, A:L619, A:A620, A:A621, A:L622, A:E623, A:D624, A:T625, A:A626, A:D627, A:Y628, A:P629, A:A630, A:R631, A:A632, A:H633, A:T634, A:F635, A:D636, A:D637, A:F638, A:C639, A:P640, A:E641, A:C642, A:A644, A:L645, A:G646, A:L647, A:G649, A:C650, A:A651, A:F652, A:Q653, A:S654, | 147 |

| | | | |
|---|---|---|---|
| | | A:T655, A:V656, A:G657, A:E658, A:L659, A:Q660, A:R661, A:L662, A:K665 | |
| | | A:D101, A:S103, A:Q104 | 3 |
| | | A:R340, A:H341, A:K342, A:L343, A:R344, A:R345, A:G346, A:P347, A:D348, A:G349, A:T350, A:N386, A:L387, A:A388, A:D389, A:T390, A:L391, A:L392, A:G393, A:G394, A:L395, A:P396, A:T397, A:E398, A:L399, A:I400, A:S401, A:S402, A:A403, A:G404, A:G405, A:Q406, A:T426, A:G436, A:V437, A:A438, A:I439, A:P440, A:H441, A:D442, A:I443, A:D444, A:L445, A:G446, A:E447, A:S448 | 46 |
| | | A:S157, A:T158, A:I159, A:A160, A:T161, A:G162, A:T163, A:N164, A:V210, A:P211, A:N212, A:A213, A:V214, A:G215, A:G216, A:P231, A:T232, A:S233, A:V234, A:D235, A:M236, A:N237, A:S238, A:T240, A:S241, A:T242, A:D243, A:P259, A:E261, A:R262, A:G294, A:S295, A:P296, A:V297, A:N298, A:S299, A:Y300, A:T301, A:N302, A:T303, A:P304, A:Y305 | 42 |
| | | A:R113, A:P114, A:A115, A:P116 | 4 |
| | | A:H264, A:R266, A:N267, A:Q268, A:W270, A:E282 | 6 |
| | | A:A128, A:P129, A:D130, A:T131 | 4 |
| ORF3 | G1 | A:N3, A:M4, A:S5 | 3 |
| | | A:P105, A:S106, A:A107, A:P108, A:P109, A:L110, A:P111, A:H112, A:V113, A:V114, A:D115, A:L116, A:P117, A:Q118, A:L119, A:G120, A:P121 | 17 |
| | | A:F6, A:A7, A:A8, A:P9, A:M10, A:G11, A:S12, A:R13, A:P14 | 9 |
| | | A:Q72, A:P73, A:T74, A:P75, A:S76, A:P77, A:P78, A:M79, A:S80, A:P81, A:L82, A:R83, A:P84, A:G85, A:L86, A:D87, A:L88, A:V89, A:F90, A:A91, A:N92, A:P93, A:P94, A:D95, A:H96 | 25 |
| | | A:S55, A:G56, A:V57, A:T58, A:G59, A:L60, A:I61, A:L62, A:S63 | 9 |

| | | | |
|---|---|---|---|
| ORF3 | G2 | A:R104, A:P105, A:S106, A:A107, A:P108, A:P109, A:L110, A:P111, A:P112, A:V113, A:A114, A:D115, A:L116, A:P117, A:Q118, A:P119, A:G120, A:L121, A:R122 | 19 |
| | | A:L76, A:P77, A:Q78, A:T79, A:L80, A:P81, A:L82, A:R83, A:P84, A:G85, A:L86, A:D87, A:L88, A:A89, A:F90, A:A91, A:N92 | 17 |
| | | A:Q93, A:P94, A:G95, A:H96, A:L97, A:A98, A:P99, A:L100, A:G101, A:E102, A:I103 | 11 |
| | | A:M4, A:F6, A:A7, A:A8, A:P9, A:M10, A:G11, A:S12, A:P13 | 9 |
| ORF3 | G3 | A:M1, A:N2, A:N3 | 3 |
| | | A:L87, A:A88, A:L89, A:D90, A:S91, A:R92, A:P93, A:A94, A:P95, A:L96 | 10 |
| | | A:L109, A:P110, A:P111, A:V112, A:V113, A:D114, A:L115, A:P116, A:Q117, A:L118, A:G119, A:L120 | 12 |
| | | A:M4, A:S5, A:F6, A:A7, A:S8, A:P9, A:M10 | 7 |
| | | A:G44, A:G45, A:A46, A:A47, A:A48, A:V49, A:P50, A:A51, A:V52, A:V53, A:S54, A:G55, A:V56 | 13 |
| | | A:H81, A:N82, A:P83, A:G84, A:L85 | 5 |
| | | A:P98, A:L99, A:G100, A:V101, A:T102 | 5 |
| | | A:G58, A:L59, A:I60, A:L61, A:S62, A:P63, A:S64, A:P65, A:S66, A:P67 | 10 |
| ORF3 | G4 | A:Q70, A:P71, A:P72, A:P73, A:G74, A:L75, A:E76, A:L77, A:A78, A:L79, A:G80, A:S81, A:Q82, A:S83, A:V84, A:H85, A:S86, A:A87, A:P88, A:L89, A:G90, A:V91, A:T92 | 23 |
| | | A:P101, A:V102, A:V103, A:D104, A:L105, A:P106, A:Q107, A:L108, A:G109, A:L110, A:R112 | 11 |
| | | A:G48, A:L49, A:I50, A:L51, A:S52, A:P53, A:S54, A:P55, A:S56, A:P57, A:I58 | 11 |
| | | A:S65, A:H66, A:L67, A:T68, A:F69 | 5 |
| | | A:A34, A:A35, A:G36, A:K37, A:R38, A:G39 | 6 |

**Table S7: Sequence based B-cell ORF2 and ORF3 (G1-G4) Predicted Epitopes Distribution and Immunogenic Score**

| Proteins | Genotypes | Epitopes | Length | Antigenicity Score | Allergenicity | Toxicity | Conservancy (%) |
| --- | --- | --- | --- | --- | --- | --- | --- |
| ORF2 | 1 | $^{29}$RRGRRSGGSGGGFWGDRV$^{46}$ | 18 | 0.5386 | Non-Allergenic | Non-Toxic | 75 |
| | | $^{83}$LGSAWRDQAQRPAAASRRRPTTAGAAPLT$^{111}$ | 29 | 0.6282 | Non-Allergenic | Non-Toxic | 25 |
| | | $^{135}$QYNLSTSPLTSSVATGTNLVL$^{155}$ | 21 | 0.5553 | Allergenic | Non-Toxic | 75 |
| | | $^{167}$QDGTNTHIMATEASNY$^{182}$ | 16 | 0.4580 | Non-Allergenic | Non-Toxic | 100 |
| | | $^{204}$GYAISISFWPQTTTTPTSVDMNSITSTDVR$^{233}$ | 30 | 0.9919 | Allergenic | Non-Toxic | 100 |
| | | $^{241}$ASELVIPSERLHYRNQGWRSVETSGVAEE<br>EATSGLVMLCIHGSPVNSYTNTPYTGAL$^{297}$ | 57 | 0.4880 | Non-Allergenic | Non-Toxic | 100 |
| | | $^{312}$TPGNTNTRVSRYSSTARHR$^{330}$ | 19 | 0.6141 | Non-Allergenic | Non-Toxic | 50 |
| | | $^{332}$RRGADGTAELTTTAATRFMK<br>DLYFTSTNGVGEIGRG$^{367}$ | 36 | 0.5747 | Non-Allergenic | Non-Toxic | 25 |
| | | $^{369}$ALTLFNLADT$^{378}$ | 10 | 1.1235 | Non-Allergenic | Non-Toxic | 100 |
| | | $^{385}$TELISSAGGQLFYSRPVVSANGEPTV<br>KLYTSVENAQQDKGIAIPHDIDLG$^{434}$ | 50 | 0.4702 | Non-Allergenic | Non-Toxic | 100 |

| | | | | | | | |
|---|---|---|---|---|---|---|---|
| | | $^{441}$QDYDNQHEQ$^{449}$ | 09 | 0.7214 | Non-Allergenic | Non-Toxic | 100 |
| | | $^{469}$DVWLSLTAAEYDQSTYGSSTGPVYVSDSV<br>TLVNVATGAQAVARSLDWTKVTLDGR$^{524}$ | 56 | 0.8413 | Allergenic | Toxic | 50 |
| | | $^{526}$LSTIQQY$^{532}$ | 07 | 0.3104 | Non-Allergenic | Non-Toxic | 25 |
| | | $^{546}$SFWEAGTTK$^{554}$ | 09 | 0.1515 | Non-Allergenic | Non-Toxic | 100 |
| | | $^{559}$YNYNTTASDQLLVENAAGHRVAISTYTT<br>SLGAGPVSISAVAVLAPHSVLALLED$^{612}$ | 54 | 0.4065 | Allergenic | Toxic | 25 |
| ORF2 | 02 | $^{26}$SRRRGRRSGGTGGGFWGDRV$^{46}$ | 21 | 0.5095 | Non-Allergenic | Non-Toxic | 75 |
| | | $^{66}$VAAASGSGP$^{74}$ | 09 | 0.0590 | Allergenic | Non-Toxic | 25 |
| | | $^{84}$GSTWRDQAQRPSAASRRRPATAGAA<br>ALTAVAPAHDTSPV$^{122}$ | 39 | 0.5924 | Non-Allergenic | Non-Toxic | 25 |
| | | $^{135}$QYNLSTSPLTSSVASGTNLVL$^{155}$ | 21 | 0.5132 | Allergenic | Non-Toxic | 75 |
| | | $^{167}$QDGTNTHIMATEASNY$^{182}$ | 16 | 0.4580 | Non-Allergenic | Non-Toxic | 100 |
| | | $^{203}$GGYAISISFWPQTTTTP<br>TSVDMNSITSTDVRI$^{234}$ | 24 | 0.9594 | Allergenic | Non-Toxic | 100 |
| | | $^{241}$ASELVIPSERLHYRNQGWRSVETSGVAEE<br>EATSGLVMLCIHGSPVNSYTNTPYTGAL$^{297}$ | 57 | 0.4880 | Non-Allergenic | Non-Toxic | 100 |

| | | | | | | | |
|---|---|---|---|---|---|---|---|
| | | $^{306}$EFRNLTTCNTNTRVSRYSSTARHSARGADGT<br>AELTTTAATRFMKDLHFTGLNGVGEVGRGIA<br>LTLLNLADT$^{377}$ | 72 | 0.7566 | Allergenic | Non-Toxic | 25 |
| | | $^{384}$TELISSAGGQLFYSRPVVSANGEPTVKLYTS<br>VENAQQDKGVAIPHDIDLGD$^{434}$ | 51 | 0.4743 | Non-Allergenic | Non-Toxic | 100 |
| | | $^{439}$IQDYDNQHEQD$^{449}$ | 11 | 0.7718 | Non-Allergenic | Non-Toxic | 100 |
| | | $^{466}$ANDVLWLSLTAAEYDQSTYGSSTGPVYISD<br>SVTLVNVATGAQAVARSLDWSKVTL$^{520}$ | 55 | 0.8173 | Allergenic | Toxic | 75 |
| | | $^{545}$SFWEAGTTKA$^{554}$ | 10 | 0.1697 | Non-Allergenic | Non-Toxic | 100 |
| | | $^{557}$PYNYNTTASDQILIENAAGHRVAISTYTTRL<br>GAGPVAISAAAVLAPRSALAL$^{608}$ | 52 | 0.5227 | Non-Allergenic | Toxic | 25 |
| | | $^{632}$LGLQGCAFQS$^{641}$ | 10 | 0.1166 | Non-Allergenic | Non-Toxic | 100 |
| ORF2 | 03 | $^{29}$RRGRRSGGAGGGFWGDRV$^{46}$ | 18 | 0.6427 | Allergenic | Non-Toxic | 75 |
| | | $^{64}$ADVVSQPGAGTR$^{75}$ | 12 | 0.4072 | Allergenic | Non-Toxic | 25 |
| | | $^{84}$GSAWRDQSQRPSAAPRRRSAPA<br>GAAPLTAVSPAPD$^{118}$ | 35 | 0.7472 | Non-Allergenic | Non-Toxic | 25 |
| | | $^{135}$QYNLSTSPLTSSVASGTNLVL$^{155}$ | 21 | 0.5132 | Allergenic | Non-Toxic | 75 |

| | | | | | |
|---|---|---|---|---|---|
| $^{167}$QDGTNTHIMATEASNY$^{182}$ | 16 | 0.4580 | Non-Allergenic | Non-Toxic | 100 |
| $^{204}$GYAISISFWPQTTTTPTSVDMNSITSTDVR$^{233}$ | 30 | 0.9919 | Allergenic | Non-Toxic | 100 |
| $^{241}$ASELVIPSERLHYRNQGWRSVETTGVAE<br>EEATSGLVMLCIHGSPVNSYTNTPYTGAL$^{297}$ | 57 | 0.5191 | Non-Allergenic | Non-Toxic | 100 |
| $^{312}$TPGNTNTRVSRYTSTARHR$^{330}$ | 19 | 0.5566 | Non-Allergenic | Non-Toxic | 50 |
| $^{332}$RRGADGTAELTTTAATRFMKDLHFAGT<br>NGVGEVGRGIALTLFNLADT$^{378}$ | 47 | 0.7223 | Allergenic | Toxic | 100 |
| $^{385}$TELISSAGGQLFYSRPVVSANGEPTVKL<br>YTSVENAQQDKGITIPHDIDLG$^{434}$ | 50 | 0.4502 | Non-Allergenic | Toxic | 100 |
| $^{441}$QDYDNQHEQ$^{449}$ | 09 | 0.7214 | Non-Allergenic | Non-Toxic | 100 |
| $^{469}$DVLWLSLTAAEYDQTTYGSSTNPMYVSD<br>TVTLVNVATGAQAVARSLDWSKVTLDG$^{523}$ | 55 | 0.8521 | Allergenic | Non-Toxic | 100 |
| $^{526}$LTTIQQYS$^{533}$ | 08 | 0.5724 | Allergenic | Non-Toxic | 50 |
| $^{546}$SFWEAGTTK$^{554}$ | 09 | 0.1515 | Non-Allergenic | Non-Toxic | 100 |
| $^{559}$YNYNTTASDQILIENAAGHRVAISTYTTSL<br>GAGPTSISAVGVLAPHSALAV$^{609}$ | 51 | 0.4477 | Allergenic | Non-Toxic | 25 |
| $^{633}$LGLQGCAFQ$^{641}$ | 09 | -0.0566 | Allergenic | Non-Toxic | 100 |

| | | | | | | | |
|---|---|---|---|---|---|---|---|
| ORF2 | 04 | $^{5}$FFCSVHGDATMR$^{16}$ | 12 | 0.4629 | Allergenic | Non-Toxic | 25 |
| | | $^{39}$PSGRRRGQAGCGGGFWGDRV$^{58}$ | 20 | 0.5363 | Allergenic | Non-Toxin | 25 |
| | | $^{80}$AAAGTGA$^{86}$ | 07 | 0.8161 | Allergenic | Non-Toxin | 25 |
| | | $^{96}$GSAWRDQSQRPAASTRRRPA$^{115}$ | 20 | 0.3718 | Allergenic | Non-Toxin | 25 |
| | | $^{147}$QYNLSTSPLTSTIATGTNFV$^{166}$ | 20 | 0.5231 | Allergenic | Non-Toxin | 25 |
| | | $^{179}$QDGTNTHIMATEASNY$^{194}$ | 16 | 0.4580 | Non-Allergenic | Non-Toxic | 100 |
| | | $^{216}$GYAISISFWPQTTTTPTSVDMNSITSTDVR$^{245}$ | 30 | 0.9919 | Allergenic | Non-Toxin | 100 |
| | | $^{253}$ASELVTPSERLHYRNQGWRSVETSGVA<br>EEEATSGLVMLCIHGSPVNSYTNTPYTGAL$^{309}$ | 57 | 0.4841 | Non-Allergenic | Non-Toxic | 100 |
| | | $^{325}$PGNTNTRVSRYSSSARHKLR$^{344}$ | 20 | 0.4463 | Non-Allergenic | Non-Toxic | 50 |
| | | $^{348}$DGTAELTTTAATRFMKDLHFTGTNGV<br>GEVGRGIALTLFNLADT$^{390}$ | 43 | 0.6824 | Allergenic | Toxic | 100 |
| | | $^{397}$TELISSAGGQLF$^{408}$ | 12 | -0.3151 | Allergenic | Non-Toxic | 100 |
| | | $^{410}$SRPVVSANGELTVKLYTSVENA<br>QQDKGVAIPHDIDLG$^{446}$ | 37 | 0.6888 | Non-Allergenic | Non-Toxic | 100 |

| | | | | | | | |
|---|---|---|---|---|---|---|---|
| | | $^{453}$QDYDNQHEQ$^{461}$ | 09 | 0.7214 | Non-Allergenic | Non-Toxic | 100 |
| | | $^{479}$ANDVLWLSLTAAEYDQTTYGSSTNPMYV<br>SDTVTFVNVATGAQGVSRSLDWSKVTLDG$^{535}$ | 57 | 0.7976 | Allergenic | Non-Toxic | 50 |
| | | $^{538}$LTTIQQYS$^{545}$ | 08 | 0.5724 | Allergenic | Non-Toxic | 50 |
| | | $^{558}$SFWEAGTTK$^{566}$ | 09 | 0.1515 | Non-Allergenic | Non-Toxic | 100 |
| | | $^{571}$YNYNTTASDQILIENAAGHRVCISTYTTNLGS<br>GPVSVSAVGVLAPHSALAALED$^{624}$ | 54 | 0.4067 | Allergenic | Toxic | 25 |
| | | $^{647}$LQGCAFQS$^{654}$ | 08 | -0.5632 | Allergenic | Non-Toxic | 100 |
| ORF3 | 01 | $^{5}$SFAAPMGSRPCALGLFCCCSSCFCLCC$^{31}$ | 27 | 0.2457 | Non-Allergenic | Toxic | 50 |
| | | $^{34}$HRPVSRLAA$^{42}$ | 09 | -0.4210 | Allergenic | Non-Toxic | 50 |
| | | $^{51}$PAVVSGVTGLILSPSQSPIF$^{70}$ | 20 | 0.4032 | Allergenic | Non-Toxic | 100 |
| | | $^{114}$VDLPQL$^{119}$ | 06 | -0.3443 | Non-Allergenic | Non-Toxic | 75 |
| ORF3 | 02 | $^{6}$FAAPMGSPP$^{14}$ | 09 | -0.2776 | Non-Allergenic | Non-Toxic | 25 |
| | | $^{17}$LGLFCCCSSCFCLCCPRHRPVSRLAA$^{42}$ | 26 | 0.2280 | Non-Allergenic | Toxic | 100 |

| | | | | | | | |
|---|---|---|---|---|---|---|---|
| | | $^{51}$PAVVSGVTGLILSPSQSPIF$^{70}$ | 20 | 0.4032 | Allergenic | Non-Toxic | 100 |
| | | $^{88}$LAFANQPGHLA$^{98}$ | 11 | 0.8904 | Non-Allergenic | Non-Toxic | 25 |
| ORF3 | 03 | $^{5}$SFASPMGSPCALGLFCCCSSCFC$^{27}$ | 23 | -0.1189 | Non-Allergenic | Toxic | 25 |
| | | $^{33}$HRPASRLAAVVGGAA$^{47}$ | 15 | 0.3558 | Non-Allergenic | Non-Toxic | 75 |
| | | $^{49}$VPAVVSGVTGLILSPSPSPI$^{68}$ | 20 | 0.5634 | Non-Allergenic | Non-Toxic | 100 |
| | | $^{78}$MSFHNPG$^{84}$ | 07 | 0.0772 | Non-Allergenic | Non-Toxic | 25 |
| | | $^{114}$DLPQLG$^{119}$ | 06 | -0.0396 | Allergenic | Non-Toxic | 75 |
| ORF3 | 04 | $^{6}$CALGLFCFCSSCFCLCCPRHRPVSRLAVAAGKR<br>GA<br>AVVSGVTGLILSPSPSPIF$^{59}$ | 53 | 0.6294 | Allergenic | Toxic | 25 |
| | | $^{62}$PTPSHLTFQ$^{70}$ | 09 | 1.4610 | Non-Allergenic | Non-Toxic | 25 |
| | | $^{73}$PGLELALGSQSVHSAPLGVTSPSAP$^{97}$ | 25 | 0.9109 | Non-Allergenic | Non-Toxic | 25 |
| | | $^{102}$VVDLPQLG$^{109}$ | 08 | 0.3097 | Allergenic | Non-Toxic | 75 |

**Table S8: Structure based B-cell ORF3 (G1-G4) Predicted Epitopes Distribution and Immunogenic Score**

| Proteins | Genotypes | Epitopes | Length | Antigenicity Score | Allergenicity | Toxicity | Conservancy (%) |
| --- | --- | --- | --- | --- | --- | --- | --- |
| ORF3 | G1 | $^{105}$PSAPPLPHVVDLPQLGPRR$^{123}$ | 19 | 0.7069 | Non-Allergen | Non-Toxin | 75 |
| | | $^{1}$MNNMSFAAPMGSR$^{13}$ | 13 | 0.7372 | Non-Allergen | Non-Toxin | 75 |
| | | $^{55}$SGVTGLILS$^{63}$ | 9 | 0.4286 | Non-Allergen | Non-Toxin | 100 |
| | | $^{69}$IFIQPTPSPPMSPLRPGLDLVFANPPDH$^{96}$ | 28 | 0.6116 | Non-Allergen | Non-Toxin | 25 |
| ORF3 | G2 | $^{76}$LPQTLPLRPGLDLAFANQPGHLAPLG<br>EIRPSAPPLPPVADLPQPGLRR$^{123}$ | 48 | 0.6772 | Non-Allergen | Non-Toxin | 25 |
| | | $^{1}$MNNMWFAAPMGSP$^{11}$ | 13 | 0.1599 | Non-Allergen | Non-Toxin | 75 |
| ORF3 | G3 | $^{109}$LPPVVDLPQLGLRR$^{122}$ | 14 | 0.5160 | Allergen | Non-Toxin | 100 |
| | | $^{1}$MNNMSFASPMG$^{11}$ | 11 | 0.6232 | Non-Allergen | Non-Toxin | 75 |
| | | $^{80}$FHNPGLELALDSRPAPLPLGV$^{101}$ | 21 | 1.2319 | Non-Allergen | Non-Toxin | 25 |
| | | $^{44}$GGAAAVPAVVSGV$^{56}$ | 13 | 0.4172 | Non-Allergen | Non-Toxin | 75 |

| | | | | | | | |
|---|---|---|---|---|---|---|---|
| | | $^{58}$GLILSPSPSP$^{67}$ | 10 | 0.4024 | Non-Allergen | Non-Toxin | 100 |
| ORF3 | G4 | $^{101}$PVVDLPQLGLRR$^{112}$ | 12 | 0.2609 | Allergen | Non-Toxin | 100 |
| | | $^{65}$SHLTFQPPPGLELALGSQSVHSAPLGVT$^{92}$ | 28 | 1.2254 | Non-Allergen | Non-Toxin | 25 |
| | | $^{48}$GLILSPSPSPIFI$^{60}$ | 13 | 0.4871 | Non-Allergen | Non-Toxin | 100 |
| | | $^{34}$AAGKRG$^{39}$ | 6 | 1.3805 | Non-Allergen | Non-Toxin | 25 |

**Table S9: MHC-I restricted CTL ORF2 (G1-G4) Predicted Epitopes with their Immunogenic Data**

| Genotypes | Epitopes | Positions | Alleles | Binding Affinity | % Rank-EL | Conservancy (%) | Antigenicity score | Allergenicity | Toxicity |
|---|---|---|---|---|---|---|---|---|---|
| G1,G2,G3,G4 | SSAGGQLFY | G1(389-397) | HLA-A*01:01 | 25.32 | 0.025 | 100 | 0.0876 | Non-Allergen | Non-Toxin |
| | | G2(388-396) | HLA-A*11:01 | 67.36 | 0.243 | | | | |
| | | G3(389-397) | HLA-A*26:01 | 1199.73 | 0.232 | | | | |
| | | G4(401-409) | HLA-A*30:02 | 32.05 | 0.03 | | | | |
| | | | HLA-B*58:01 | 151.28 | 0.348 | | | | |
| G1,G2 | AAEYDQSTY | G1(477-485) | HLA-A*01:01 | 824.12 | 0.093 | 50 | 0.1036 | Allergen | Non-Toxin |
| | | G2(476-484) | HLA-B*35:01 | 681.42 | 0.406 | | | | |
| G1 | ATGTNLVLY | G1(148-156) | HLA-A*01:01 | 152.21 | 0.104 | 25 | 0.3081 | Allergen | Non-Toxin |
| | | | HLA-A*30:02 | 107.42 | 0.112 | | | | |

| | | | | | | | | | |
|---|---|---|---|---|---|---|---|---|---|
| G1,G2,G3,G4 | NTNTRVSRY | G1(315-323) | HLA-A*01:01 | 295.65 | 0.11 | 100 | 0.0344 | Allergen | Non- |
| | | G2(315-323) | HLA-A*26:01 | 216.33 | 0.042 | | | | Toxin |
| | | G3(315-323) | HLA-A*30:02 | 193.88 | 0.174 | | | | |
| | | G4(327-335) | | | | | | | |
| G1, G2 | DSQPFAIPY | G1(47-55) | HLA-A*01:01 | 554.42 | 0.301 | 50 | 0.7441 | Non- | Non- |
| | | G2(47-55) | HLA-A*26:01 | 1275.67 | 0.192 | | | Allergen | Toxin |
| | | | HLA-B*35:01 | 78.98 | 0.212 | | | | |
| G1,G2,G3 | NGEPTVKLY | G1(405-413) | HLA-A*01:01 | 5633.39 | 0.308 | 75 | 0.7296 | Allergen | Non- |
| | | G2(404-412) | | | | | | | Toxin |
| | | G3(405-413) | | | | | | | |
| G1,G2 | RVARATIRY | G1(186-194) | HLA-A*01:01 | 2374.29 | 0.431 | 50 | 0.0776 | Non- | Non- |
| | | G2(186-194) | HLA-A*03:01 | 171.19 | 0.257 | | | Allergen | Toxin |
| | | | HLA-A*11:01 | 153.32 | 0.314 | | | | |
| | | | HLA-A*26:01 | 4100.76 | 0.401 | | | | |
| | | | HLA-A*30:01 | 316.98 | 0.307 | | | | |
| | | | HLA-A*30:02 | 26.54 | 0.011 | | | | |
| | | | HLA-A*32:01 | 206.96 | 0.083 | | | | |
| | | | HLA-B*15:01 | 85.11 | 0.106 | | | | |
| G1 | ATRFMKDLY | G1(346-354) | HLA-A*01:01 | 1039.53 | 0.479 | 25 | -0.6902 | Non- | Non- |
| | | | HLA-A*30:02 | 44.08 | 0.251 | | | Allergen | Toxin |
| G1,G2,G3,G4 | GLLDFALEL | G1(298-306) | HLA-A*02:01 | 4.38 | 0.011 | 100 | 1.2732 | Non- | Non- |
| | | G2(298-306) | HLA-A*02:03 | 27.27 | 0.133 | | | Allergen | Toxin |
| | | G3(298-306) | HLA-A*02:06 | 10.02 | 0.033 | | | | |
| | | G4(310-318) | | | | | | | |

| | | | | | | | | | |
|---|---|---|---|---|---|---|---|---|---|
| G1 | YVSDSVTLV | G1(493-501) | HLA-A*02:01 | 14.87 | 0.048 | 25 | 0.4866 | Non-Allergen | Non-Toxin |
| | | | HLA-A*02:03 | 3.97 | 0.016 | | | | |
| | | | HLA-A*02:06 | 5.85 | 0.013 | | | | |
| | | | HLA-A*26:01 | 1373.6 | 0.463 | | | | |
| | | | HLA-A*68:02 | 8.89 | 0.015 | | | | |
| G1 | QQYSKTFFV | G1(530-538) | HLA-A*02:01 | 11.23 | 0.125 | 25 | -0.0462 | Non-Allergen | Non-Toxin |
| | | | HLA-A*02:03 | 12.43 | 0.148 | | | | |
| | | | HLA-A*02:06 | 4.61 | 0.034 | | | | |
| G1 | SLDWTKVTL | G1(513-521) | HLA-A*02:01 | 155.88 | 0.135 | 25 | 2.0666 | Non-Allergen | Non-Toxin |
| | | | HLA-A*02:06 | 799.16 | 0.386 | | | | |
| G1,G2,G3,G4 | KLYTSVENA | G1(411-419) | HLA-A*02:01 | 58.31 | 0.164 | 100 | -0.2622 | Non-Allergen | Non-Toxin |
| | | G2(410-418) | HLA-A*02:03 | 16.9 | 0.084 | | | | |
| | | G3(411-419) | HLA-A*02:06 | 123.47 | 0.291 | | | | |
| | | G4(423-431) | | | | | | | |
| G1,G2,G3,G4 | LLGGLPTEL | G1(379-387) | HLA-A*02:01 | 118.09 | 0.183 | 100 | 0.2915 | Allergen | Non-Toxin |
| | | G2(378-386) | HLA-A*02:03 | 58.19 | 0.24 | | | | |
| | | G3(379-387) | | | | | | | |
| | | G4(391-399) | | | | | | | |
| G1 | VLAPHSVLA | G1(600-608) | HLA-A*02:01 | 67.32 | 0.193 | 25 | 0.1704 | Non-Allergen | Non-Toxin |
| | | | HLA-A*02:03 | 9.16 | 0.054 | | | | |
| | | | HLA-A*02:06 | 113.04 | 0.306 | | | | |
| G1 | SLGAGPVSI | G1(587-595) | HLA-A*02:01 | 203.41 | 0.243 | 25 | 1.5488 | Allergen | Non-Toxin |
| | | | HLA-A*02:03 | 40.07 | 0.159 | | | | |

| | | | | | | | | | |
|---|---|---|---|---|---|---|---|---|---|
| G1,G4 | YAAPLSPLL | G1(156-164) | HLA-A*02:01 | 165.5 | 0.369 | 50 | 0.5157 | Allergen | Non- |
| | | G4(168-176) | HLA-A*02:06 | 22.05 | 0.069 | | | | Toxin |
| | | | HLA-A*68:02 | 54.67 | 0.087 | | | | |
| | | | HLA-B*35:01 | 52.5 | 0.171 | | | | |
| | | | HLA-B*51:01 | 874.39 | 0.069 | | | | |
| | | | HLA-B*53:01 | 283.76 | 0.144 | | | | |
| | | | HLA-B*58:01 | 211.45 | 0.48 | | | | |
| G1,G3,G4 | TLFNLADTL | G1(371-379) | HLA-A*02:01 | 57.8 | 0.38 | 75 | 0.7286 | Allergen | Non- |
| | | G3(371-379) | | | | | | | Toxin |
| | | G4(383-391) | | | | | | | |
| G1,G2,G3 | | G1(139-147) | HLA-A*02:03 | 37.42 | 0.224 | 75 | 0.4273 | Allergen | Non- |
| | STSPLTSSV | G2(139-147) | HLA-A*02:06 | 74.94 | 0.12 | | | | Toxin |
| | | G3(139-147) | HLA-A*68:02 | 5.31 | 0.005 | | | | |
| G1,G3 | AISTYTTSL | G1(580-588) | HLA-A*02:03 | 62.94 | 0.377 | 50 | 0.1334 | Allergen | Non- |
| | | G3(580-588) | | | | | | | Toxin |
| G1 | SVATGTNLV | G1(146-154) | HLA-A*02:03 | 27.47 | 0.4 | 25 | 0.7323 | Allergen | Non- |
| | | | HLA-A*02:06 | 83.08 | 0.393 | | | | Toxin |
| | | | HLA-A*68:02 | 12.43 | 0.057 | | | | |
| G1,G2 | SQPFAIPYI | G1(48-56) | HLA-A*02:06 | 14.27 | 0.201 | 50 | 0.6948 | Allergen | Non- |
| | | G2(48-56) | | | | | | | Toxin |
| G1,G2 | FAIPYIHPT | G1(51-59) | HLA-A*02:06 | 7.59 | 0.35 | 50 | 1.2116 | Allergen | Non- |
| | | G2(51-59) | | | | | | | Toxin |
| G1,G2 | RVDSQPFAI | G1(45-53) | HLA-A*02:06 | 311.21 | 0.391 | 50 | 1.1617 | Allergen | Non- |
| | | G2(45-53) | HLA-A*32:01 | 389.84 | 0.399 | | | | Toxin |

| | | | | | | | | | |
|---|---|---|---|---|---|---|---|---|---|
| G1,G2,G3,G4 | YIHPTNPFA | G1(55-63)<br>G2(55-63)<br>G3(55-63)<br>G4(67-75) | HLA-A*02:06 | 93.65 | 0.403 | 100 | 0.4732 | Allergen | Non-Toxin |
| G1 | AQQDKGIAI | G1(419-427) | HLA-A*02:06 | 372.17 | 0.41 | 25 | 1.0299 | Allergen | Non-Toxin |
| G1,G2 | TVAELQRLK | G1(643-651)<br>G2(642-650) | HLA-A*03:01<br>HLA-A*11:01<br>HLA-A*30:01<br>HLA-A*68:01 | 156.23<br>31.16<br>717.59<br>13.92 | 0.159<br>0.052<br>0.354<br>0.044 | 50 | 0.5389 | Allergen | Non-Toxin |
| G1,G2 | KTFFVLPLR | G1(534-542)<br>G2(533-541) | HLA-A*03:01<br>HLA-A*11:01<br>HLA-A*30:01<br>HLA-A*31:01<br>HLA-A*33:01<br>HLA-A*68:01 | 72.74<br>24.4<br>101.05<br>6.75<br>213.83<br>22.65 | 0.188<br>0.137<br>0.352<br>0.021<br>0.393<br>0.309 | 50 | 0.9930 | Allergen | Non-Toxin |
| G1,G2,G3,G4 | TTAATRFMK | G1(343-351)<br>G2(342-350)<br>G3(343-351)<br>G4(355-363) | HLA-A*03:01<br>HLA-A*11:01<br>HLA-A*30:01<br>HLA-A*68:01 | 7.42<br>69.49<br>5.02<br>61.66 | 0.042<br>0.198<br>0.08<br>0.255 | 100 | -0.0772 | Non-Allergen | Non-Toxin |
| G1,G3 | STARHRLRR | G1(325-333)<br>G3(325-333) | HLA-A*11:01<br>HLA-A*31:01<br>HLA-A*33:01<br>HLA-A*68:01 | 78.46<br>12.29<br>216.69<br>33.38 | 0.347<br>0.061<br>0.358<br>0.373 | 50 | -0.6454 | Non-Allergen | Non-Toxin |

| | | | | | | | | | |
|---|---|---|---|---|---|---|---|---|---|
| G1,G2,G3 | ATGAQAVAR | G1(504-512)<br>G2(503-511)<br>G3(504-512) | HLA-A*11:01<br>HLA-A*31:01 | 204.37<br>146.42 | 0.372<br>0.462 | 75 | 0.4333 | Allergen | Non-Toxin |
| G1,G2,G3 | SANGEPTVK | G3(403-411)<br>G3(402-410)<br>G3(403-411) | HLA-A*11:01 | 492.95 | 0.386 | 75 | 1.1138 | Non-allergen | Non-Toxin |
| G1,G2 | QYSKTFFVL | G1(531-539)<br>G2(530-538) | HLA-A*23:01<br>HLA-A*24:02 | 16.43<br>17.67 | 0.051<br>0.028 | 50 | 0.3093 | Non-Allergen | Non-Toxin |
| G1 | VYVSDSVTL | G1(492-500) | HLA-A*23:01<br>HLA-A*24:02 | 125.02<br>123.15 | 0.069<br>0.051 | 25 | 0.4203 | Allergen | Non-Toxin |
| G1,G3,G4 | DYPARAHTF | G1(615-623)<br>G3(615-623)<br>G4(627-635) | HLA-A*23:01<br>HLA-A*24:02 | 276.89<br>162.14 | 0.074<br>0.048 | 75 | -0.0246 | Non-allergen | Non-Toxin |
| G1,G2,G3,G4 | PYIHPTNPF | G1(54-62)<br>G2(54-62)<br>G3(54-62)<br>G4(66-74) | HLA-A*23:01<br>HLA-A*24:02 | 60.56<br>69.84 | 0.086<br>0.077 | 100 | 0.6483 | Allergen | Non-Toxin |
| G1,G2,G3,G4 | GYAISISFW | G1(204-212)<br>G2(204-212)<br>G3(204-212)<br>G4(216-224) | HLA-A*23:01<br>HLA-A*24:02 | 111.92<br>123.6 | 0.197<br>0.167 | 100 | 0.4879 | Allergen | Non-Toxin |
| G1,G4 | LYAAPLSPL | G1(155-163)<br>G4(167-175) | HLA-A*24:02 | 205.14 | 0.478 | 50 | 0.6711 | Allergen | Non-Toxin |

| | | | | | | | | | |
|---|---|---|---|---|---|---|---|---|---|
| G1,G2,G3,G4 | LVPNAVGGY | G1(197-205)<br>G2(197-205)<br>G3(197-205)<br>G4(209-217) | HLA-A*68:01 | 69.63 | 0.118 | 100 | 0.3911 | Non-Allergen | Non-Toxin |
| G1,G4 | ESRVVIQDY | G1(435-443)<br>G4(447-455) | HLA-A*26:01 | 1124.35 | 0.199 | 50 | 0.6128 | Allergen | Non-Toxin |
| G1,G2,G3,G4 | EAGTTKAGY | G1(549557)<br>G2(548-556)<br>G3(549-557)<br>G4(561-569) | HLA-A*26:01 | 3203.91 | 0.35 | 100 | 0.5544 | Allergen | Non-Toxin |
| G1,G2,G3,G4 | RYRPLVPNA | G1(193-201)<br>G2(193-201)<br>G3(193-201)<br>G4(205-213) | HLA-A*30:01 | 6.28 | 0.012 | 100 | 0.7326 | Non-Allergen | Non-Toxin |
| G1 | RVRQPARPL | G1(75-83) | HLA-A*30:01<br>HLA-B*07:02 | 9.7<br>5.87 | 0.016<br>0.046 | 25 | 0.3036 | Allergen | Non-Toxin |
| G1 | ASRRRPTTA | G1(97-105) | HLA-A*30:01 | 21.76 | 0.125 | 25 | 0.4207 | Non-Allergen | Non-Toxin |
| G1 | AQRPAAASR | G1(91-99) | HLA-A*30:01<br>HLA-A*31:01 | 129.17<br>33.94 | 0.146<br>0.087 | 25 | 0.7459 | Non-Allergen | Non-Toxin |
| G1 | VARSLDWTK | G1(510-518) | HLA-A*30:01 | 66.01 | 0.331 | 25 | 1.4939 | Allergen | Non-Toxin |
| G1,G2,G3,G4 | SFWEAGTTK | G1(546-554)<br>G2(545-553) | HLA-A*30:01 | 512.58 | 0.338 | 100 | 0.1515 | Non-Allergen | Non-Toxin |

| | | | | | | | | | |
|---|---|---|---|---|---|---|---|---|---|
| | | G3(546-554)<br>G4(558-566) | | | | | | | |
| G1 | ALLEDTMDY | G1(608-616) | HLA-A*30:02<br>HLA-B*15:01 | 369.95<br>383.75 | 0.322<br>0.393 | 25 | 0.0575 | Allergen | Non-Toxin |
| G1,G2,G3,G4 | RGAILRRQY | G1(128-136)<br>G2(128-136)<br>G3(128-136)<br>G4(140-148) | HLA-A*30:02 | 144.09 | 0.347 | 100 | 0.4880 | Allergen | Non-Toxin |
| G1,G2,G3,G4 | IHGSPVNSY | G1(280-288)<br>G2(280-288)<br>G3(280-288)<br>G4(292-300) | HLA-A*30:02 | 686.12 | 0.348 | 100 | 0.0764 | Allergen | Non-Toxin |
| G1,G2,G3 | VIPSERLHY | G1(245-253)<br>G2(245-253)<br>G3(245-253) | HLA-A*30:02<br>HLA-B*15:01 | 1014.89<br>798.7 | 0.348<br>0.409 | 75 | 0.9841 | Allergen | Non-Toxin |
| G1,G2 | YGSSTGPVY | G1(485-493)<br>G2(484-492) | HLA-A*30:02<br>HLA-B*35:01 | 170.64<br>42.68 | 0.356<br>0.147 | 50 | 0.2451 | Non-Allergen | Non-Toxin |
| G1,G2,G3,G4 | TKAGYPYNY | G1(553-561)<br>G2(552-560)<br>G3(553-561)<br>G4(565-573) | HLA-A*30:02 | 526.05 | 0.401 | 100 | 1.1524 | Non-Allergen | Non-Toxin |
| G1,G2,G3,G4 | GTTKAGYPY | G1(551-559)<br>G2(550-558)<br>G3(551-559) | HLA-A*30:02 | 86.72 | 0.468 | 100 | 0.5202 | Non-Allergen | Non-Toxin |

| | | | | | | | | | |
|---|---|---|---|---|---|---|---|---|---|
| | | G4(563-571) | | | | | | | |
| G1 | RYSSTARHR | G1(322-330) | HLA-A*31:01 | 43.2 | 0.158 | 25 | 1.0103 | Non-Allergen | Non-Toxin |
| G1,G2 | VARATIRYR | G1(187-195)<br>G2(187-195) | HLA-A*31:01<br>HLA-A*33:01 | 22.27<br>263.78 | 0.22<br>0.421 | 50 | 1.1725 | Non-Allergen | Non-Toxin |
| G1,G2 | VSRYSSTAR | G1(320-328)<br>G2(320-328) | HLA-A*31:01 | 23.76 | 0.281 | 50 | 0.0870 | Allergen | Non-Toxin |
| G1 | SSTARHRLR | G1(324-332) | HLA-A*31:01 | 28.36 | 0.351 | 25 | 0.7405 | Non-Allergen | Non-Toxin |
| G1 | SAWRDQAQR | G1(85-93) | HLA-A*31:01<br>HLA-A*68:01 | 100.9<br>53.41 | 0.406<br>0.329 | 25 | -0.8695 | Allergen | Non-Toxin |
| G1,G2,G3,G4 | PSRPFSVLR | G1(458-466)<br>G2(457-465)<br>G3(458-466)<br>G4(470-478) | HLA-A*31:01 | 66.37 | 0.477 | 100 | -0.1727 | Allergen | Non-Toxin |
| G1,G2,G3,G4 | RLHYRNQGW | G1(250-258)<br>G2(250-258)<br>G3(250-258)<br>G4(262-270) | HLA-A*32:01 | 32.45 | 0.029 | 100 | 2.0994 | Non-Allergen | Non-Toxin |
| G1,G2,G3,G4 | VLRANDVLW | G1(464-472)<br>G2(463-471)<br>G3(464-472)<br>G4(476-484) | HLA-A*32:01<br>HLA-B*57:01<br>HLA-B*58:01 | 180.59<br>100.26<br>72.7 | 0.165<br>0.259<br>0.278 | 100 | 0.8273 | Allergen | Non-Toxin |

| | | | | | | | | | |
|---|---|---|---|---|---|---|---|---|---|
| G1,G2 | NYAQYRVAR | G1(181-189)<br>G2(181-189) | HLA-A*31:01 | 13.95 | 0.03 | 50 | -0.5054 | Non-Allergen | Non-Toxin |
| G1,G2,G3,G4 | DSRGAILRR | G1(126-134)<br>G2(126-134)<br>G2(126-134)<br>G4(138-146) | HLA-A*33:01<br>HLA-A*68:01 | 78.17<br>156.62 | 0.043<br>0.373 | 100 | 0.0185 | Allergen | Non-Toxin |
| G1,G2,G3,G4 | DFALELEFR | G1(301-309)<br>G2(301-309)<br>G3(301-309)<br>G4(313-321) | HLA-A*33:01 | 29.21 | 0.089 | 100 | 2.5627 | Allergen | Non-Toxin |
| G1,G2,G3,G4 | EASNYAQYR | G1(178-186)<br>G2(178-186)<br>G3(178-186)<br>G4(190-198) | HLA-A*33:01<br>HLA-A*68:01 | 48.41<br>5.9 | 0.099<br>0.047 | 100 | 0.4418 | Allergen | Non-Toxin |
| G1,G2,G3 | IPSERLHYR | G1(246-254)<br>G2(246-254)<br>G3(246-254) | HLA-A*33:01 | 113.7 | 0.111 | 75 | 0.8831 | Allergen | Non-Toxin |
| G1,G2,G3,G4 | ELTTTAATR | G1(340-348)<br>G2(339-347)<br>G3(340-348)<br>G4(352-360) | HLA-A*33:01<br>HLA-A*68:01 | 225.2<br>39.09 | 0.257<br>0.334 | 100 | 0.8807 | Allergen | Non-Toxin |
| G1,G2,G3,G4 | NSITSTDVR | G1(225-233)<br>G2(225-233)<br>G3(225-233) | HLA-A*68:01 | 18.36 | 0.305 | 100 | 1.1335 | Non-Allergen | Non-Toxin |

| | | | | | | | | | |
|---|---|---|---|---|---|---|---|---|---|
| | | G4(237-245) | | | | | | | |
| G1 | TAAAGAGPR | G1(67-75) | HLA-A*68:01 | 9.45 | 0.375 | 25 | 0.6977 | Non-Allergen | Non-Toxin |
| G1,G2,G3,G4 | TSTDVRILV | G1(228-236)<br>G2(228-236)<br>G3(228-236)<br>G4(240-248) | HLA-A*68:02 | 18.76 | 0.072 | 100 | 0.2199 | Non-Allergen | Non-Toxin |
| G1 | DTMDYPARA | G1(612-620) | HLA-A*68:02 | 34.86 | 0.088 | 25 | 0.1649 | Non-Allergen | Non-Toxin |
| G1 | TTASDQLLV | G1(563-571) | HLA-A*68:02 | 30.45 | 0.099 | 25 | 0.1021 | Non-Allergen | Non-Toxin |
| G1,G2,G3,G4 | EATSGLVML | G1(270-278)<br>G2(270-278)<br>G3(270-278)<br>G4(282-290) | HLA-A*68:02 | 144.92 | 0.139 | 100 | 0.5691 | Non-Allergen | Non-Toxin |
| G1,G2,G3 | NVATGAQAV | G1(502-510)<br>G2(501-509)<br>G3(502-510) | HLA-A*68:02 | 47.93 | 0.155 | 75 | 0.7834 | Non-Allergen | Non-Toxin |
| G1,G2,G3,G4 | QTTTTPTSV | G1(214-222)<br>G2(214-222)<br>G3(214-222)<br>G4(226-234) | HLA-A*68:02 | 211.9 | 0.169 | 100 | 0.7354 | Allergen | Non-Toxin |
| G1,G2,G3,G4 | YTNTPYTGA | G1(288-296)<br>G2(288-296) | HLA-A*68:02 | 45.33 | 0.337 | 100 | 0.3254 | Non-Allergen | Non-Toxin |

| | | | | | | | | | |
|---|---|---|---|---|---|---|---|---|---|
| | | G3(288-296)<br>G4(300-308) | | | | | | | |
| G1 | FAPDVTAAA | G1(62-70) | HLA-A*68:02 | 37.35 | 0.361 | 25 | 0.7471 | Non-Allergen | Non-Toxin |
| G1,G2,G3,G4 | GTAELTTTA | G1(337-345)<br>G2(336-344)<br>G3(337-345)<br>G4(349-357) | HLA-A*68:02 | 186.68 | 0.433 | 100 | 0.9130 | Non-Allergen | Non-Toxin |
| G1,G2,G3,G4 | APSRPFSVL | G1(457-465)<br>G2(456-464)<br>G3(457-465)<br>G4(469-477) | HLA-B*07:02<br>HLA-B*08:01 | 4.61<br>2150.82 | 0.004<br>0.458 | 100 | -0.0830 | Non-Allergen | Non-Toxin |
| G1 | RPRPILLLL | G1(2-10) | HLA-B*07:02<br>HLA-B*08:01<br>HLA-B*51:01<br>HLA-B*53:01 | 4.33<br>798.08<br>3630.08<br>2561.1 | 0.004<br>0.235<br>0.312<br>0.465 | 25 | 1.2418 | Allergen | Non-Toxin |
| G1,G4 | APLSPLLPL | G1(158-166)<br>G4(170-178) | HLA-B*07:02 | 9.1 | 0.019 | 50 | 0.6673 | Allergen | Non-Toxin |
| G1 | APHSVLALL | G1(602-610) | HLA-B*07:02<br>HLA-B*51:01<br>HLA-B*53:01 | 25.78<br>5724.26<br>1759.31 | 0.05<br>0.476<br>0.498 | 25 | 0.2609 | Non-Allergen | Non-Toxin |
| G1,G2,G3,G4 | LPLRGKLSF | G1(539-547)<br>G2(538-546)<br>G3(539-547) | HLA-B*07:02<br>HLA-B*08:01<br>HLA-B*35:01 | 28.92<br>664.12<br>28.31 | 0.072<br>0.281<br>0.06 | 100 | 1.7527 | Allergen | Non-Toxin |

| | | | | | | | | | |
|---|---|---|---|---|---|---|---|---|---|
| | | G4(551-559) | HLA-B*51:01<br>HLA-B*53:01 | 2455.38<br>117.06 | 0.428<br>0.065 | | | | |
| G1,G2,G3,G4 | TPYTGALGL | G1(291-299)<br>G2(291-299)<br>G3(291-299)<br>G4(303-311) | HLA-B*07:02<br>HLA-B*35:01<br>HLA-B*51:01<br>HLA-B*53:01 | 56.96<br>190.36<br>2079.53<br>686.12 | 0.079<br>0.268<br>0.226<br>0.354 | 100 | 0.8121 | Non-Allergen | Non-Toxin |
| G1 | APAHDTPPV | G1(114-122) | HLA-B*07:02 | 47.71 | 0.26 | 25 | 0.4790 | Allergen | Non-Toxin |
| G1 | QPARPLGSA | G1(78-86) | HLA-B*07:02 | 64.49 | 0.287 | 25 | -0.2765 | Non-Allergen | Non-Toxin |
| G1 | AVLAPHSVL | G1(599-607) | HLA-B*07:02 | 400.04 | 0.386 | 25 | 0.2061 | Allergen | Non-Toxin |
| G1 | RPILLLLLM | G4(04-12) | HLA-B*07:02 | 156.17 | 0.438 | 25 | 0.4715 | Non-Allergen | Non-Toxin |
| G1,G2,G3,G4 | AILRRQYNL | G1(130-138)<br>G2(130-138)<br>G3(130-138)<br>G4(142-150) | HLA-B*08:01 | 182.31 | 0.17 | 100 | 1.0610 | Non-Allergen | Non-Toxin |
| G1,G2,G3,G4 | IMATEASNY | G1(174-182)<br>G2(174-182)<br>G3(174-182)<br>G4(186-194) | HLA-B*15:01<br>HLA-A*30:02 | 31.91<br>35.26 | 0.093<br>0.125 | 100 | 0.7715 | Non-Allergen | Non-Toxin |
| G1 | IQQYSKTFF | G1(529-537) | HLA-B*15:01 | 72.52 | 0.143 | 25 | -0.1208 | Allergen | Non-Toxin |

| | | | | | | | | | |
|---|---|---|---|---|---|---|---|---|---|
| G1 | RPLSTIQQY | G1(524-532) | HLA-B*35:01<br>HLA-B*53:01 | 181.07<br>1061.78 | 0.051<br>0.078 | 25 | 0.1915 | Allergen | Non-Toxin |
| G1,G2,G3,G4 | YPYNYNTTA | G1(557-565)<br>G2(556-564)<br>G3(557-565)<br>G4(569-577) | HLA-B*35:01<br>HLA-B*51:01 | 43.36<br>788.51 | 0.299<br>0.183 | 100 | 0.7978 | Allergen | Non-Toxin |
| G1,G2 | QPFAIPYIH | G1(49-57)<br>G2(49-57) | HLA-B*35:01 | 236.8 | 0.301 | 50 | 0.9722 | Non-Allergen | Non-Toxin |
| G1,G2,G3,G4 | LPTELISSA | G1(383-391)<br>G2(382-390)<br>G3(383-391)<br>G4(395-403) | HLA-B*35:01<br>HLA-B*51:01 | 232.84<br>2742.74 | 0.467<br>0.404 | 100 | -0.2939 | Non-Allergen | Non-Toxin |
| G1 | NPFAPDVTA | G1(60-68) | HLA-B*35:01 | 352.03 | 0.472 | 25 | 0.6467 | Non-Allergen | Non-Toxin |
| G1 | GEIGRGIAL | G1(362-370) | HLA-B*40:01<br>HLA-B*44:02<br>HLA-B*44:03 | 8.37<br>958.44<br>1016.4 | 0.009<br>0.274<br>0.27 | 25 | 0.8137 | Allergen | Non-Toxin |
| G1,G2,G3,G4 | AEEEATSGL | G1(267-275)<br>G2(267-275)<br>G3(267-275)<br>G4(279-287) | HLA-B*40:01<br>HLA-B*44:02<br>HLA-B*44:03 | 22.53<br>1261.19<br>1569.39 | 0.041<br>0.314<br>0.334 | 100 | 0.6110 | Allergen | Non-Toxin |
| G1,G2,G3,G4 | EEATSGLVM | G1(269-277)<br>G2(269-277) | HLA-B*40:01<br>HLA-B*44:02 | 142.94<br>354.71 | 0.274<br>0.253 | 100 | 0.4195 | Non-Allergen | Non-Toxin |

| | | | | | | | | | |
|---|---|---|---|---|---|---|---|---|---|
| | | G3(269-277)<br>G4(281-289) | HLA-B*44:03 | 275.13 | 0.189 | | | | |
| G1 | VENAAGHRV | G1(571-579) | HLA-B*40:01<br>HLA-B*44:02<br>HLA-B*44:03 | 425.67<br>782.71<br>1119.06 | 0.364<br>0.347<br>0.357 | 25 | -0.3243 | Allergen | Non-Toxin |
| G1,G2,G3,G4 | TEASNYAQY | G1(177-185)<br>G2(177-185)<br>G3(177-185)<br>G4(189-197) | HLA-B*44:02<br>HLA-B*44:03 | 60.66<br>52.37 | 0.042<br>0.031 | 100 | 0.6432 | Non-Allergen | Non-Toxin |
| G1 | VAVLAPHSV | G1(598-606) | HLA-B*51:01 | 1046.66 | 0.066 | 25 | 0.3964 | Allergen | Non-Toxin |
| G1,G2,G3 | QAVARSLDW | G1(508-516)<br>G2(507-515)<br>G3(508-516) | HLA-B*53:01<br>HLA-B*57:01<br>HLA-B*58:01 | 429.41<br>204.24<br>36.67 | 0.321<br>0.398<br>0.22 | 75 | 1.5752 | Allergen | Non-Toxin |
| G1,G2,G3,G4 | ISSAGGQLF | G1(388-396)<br>G2(387-395)<br>G3(388-396)<br>G4(400-408) | HLA-B*57:01<br>HLA-B*58:01 | 284.74<br>28.45 | 0.419<br>0.138 | 100 | -0.2639 | Non-Allergen | Non-Toxin |
| G1 | PARPLGSAW | G1(79-87) | HLA-B*57:01 | 839.21 | 0.489 | 25 | -0.4002 | Non-Allergen | Non-Toxin |
| G1,G2,G3,G4 | LTTTAATRF | G1(341-349)<br>G2(340-348)<br>G3(341-349)<br>G4(353-361) | HLA-B*58:01 | 169.15 | 0.485 | 100 | 0.5458 | Non-Allergen | Non-Toxin |

| | | | | | | | | | |
|---|---|---|---|---|---|---|---|---|---|
| G2,G3 | ASGTNLVLY | G1(148-156) | HLA-A*01:01 | 310.07 | 0.171 | 50 | 0.0718 | Non-Allergen | Non-Toxin |
| | | G2(148-156) | HLA-A*30:02 | 110.37 | 0.151 | | | | |
| G2 | YISDSVTLV | G2(492-500) | HLA-A*02:01 | 7.94 | 0.028 | 25 | 0.4474 | Non-Allergen | Non-Toxin |
| | | | HLA-A*02:03 | 2.84 | 0.008 | | | | |
| | | | HLA-A*02:06 | 5.64 | 0.016 | | | | |
| | | | HLA-A*68:02 | 19.68 | 0.062 | | | | |
| G2,G3,G4 | SLDWSKVTL | G1(512-520) | HLA-A*02:01 | 173.48 | 0.15 | 75 | 1.6702 | Non-Allergen | Non-Toxin |
| | | G3(513-521) | HLA-A*02:06 | 821.67 | 0.392 | | | | |
| | | G4(525-533) | | | | | | | |
| G2 | VLAPRSALA | G2(599-607) | HLA-A*02:03 | 12.44 | 0.147 | 25 | 0.3919 | Non-Allergen | Non-Toxin |
| G2,G3 | SVASGTNLV | G2(146-154) | HLA-A*02:03 | 19.54 | 0.272 | 50 | 0.6202 | Allergen | Non-Toxin |
| | | G3(146-154) | HLA-A*02:06 | 58.28 | 0.284 | | | | |
| | | | HLA-A*68:02 | 9.32 | 0.038 | | | | |
| G2 | EQYSKTFFV | G2(529-537) | HLA-A*02:03 | 58.85 | 0.5 | 25 | -0.1040 | Allergen | Non-Toxin |
| | | | HLA-A*02:06 | 20.6 | 0.164 | | | | |
| | | | HLA-A*68:02 | 40.73 | 0.195 | | | | |
| G2 | YAAPLNPPL | G2(156-164) | HLA-A*02:06 | 20.81 | 0.29 | 25 | 0.2467 | Allergen | Non-Toxin |
| | | | HLA-A*68:02 | 44.68 | 0.247 | | | | |
| | | | HLA-B*35:01 | 16.3 | 0.186 | | | | |
| | | | HLA-B*51:01 | 2372 | 0.324 | | | | |
| G2,G4 | AQQDKGVAI | G2(418-426) | HLA-A*02:06 | 399.49 | 0.413 | 50 | 0.9062 | Allergen | Non-Toxin |
| | | G4(431-439) | | | | | | | |

| | | | | | | | | | |
|---|---|---|---|---|---|---|---|---|---|
| G2 | STWRDQAQR | G2(85-93) | HLA-A*11:01<br>HLA-A*31:01<br>HLA-A*33:01<br>HLA-A*68:01 | 133.78<br>30.89<br>222.86<br>20.13 | 0.243<br>0.101<br>0.26<br>0.126 | 25 | -0.8063 | Allergen | Non-Toxin |
| G2 | VYISDSVTL | G2(491-499) | HLA-A*23:01<br>HLA-A*24:02 | 54.49<br>58.72 | 0.026<br>0.021 | 25 | 0.4744 | Non-Allergen | Non-Toxin |
| G2 | DYPGRAHTF | G2(614-622) | HLA-A*23:01<br>HLA-A*24:02 | 425.98<br>255.42 | 0.076<br>0.049 | 25 | -0.3662 | Non-Allergen | Non-Toxin |
| G2,G3 | DSRVVIQDY | G2(434-442)<br>G3(435-434) | HLA-A*26:01 | 2156.71 | 0.324 | 50 | 0.6486 | Non-Allergen | Non-Toxin |
| G2 | AQRPSAASR | G2(91-99) | HLA-A*30:02<br>HLA-A*31:01 | 125.96<br>32.23 | 0.114<br>0.072 | 25 | 0.7931 | Non-Allergen | Non-Toxin |
| G2 | RLRQPARPL | G2(75-83) | HLA-A*30:01<br>HLA-B*07:02 | 36.91<br>13.06 | 0.164<br>0.185 | 25 | 0.1748 | Allergen | Non-Toxin |
| G2 | STYTTRLGA | G2(581-589) | HLA-A*30:01 | 27.07 | 0.187 | 25 | 0.8766 | Non-Allergen | Non-Toxin |
| G2 | ASRRRPATA | G2(97-105) | HLA-A*30:01 | 18.57 | 0.191 | 25 | 0.3956 | Non-Allergen | Non-Toxin |
| G2,G3 | VARSLDWSK | G2(509-517)<br>G3(510-518) | HLA-A*30:01 | 59.65 | 0.353 | 50 | 1.4442 | Allergen | Non-Toxin |
| G2 | ALLEDTFDY | G2(607-615) | HLA-A*30:02 | 227.39 | 0.295 | 25 | 0.0540 | Allergen | Non-Toxin |
| G2 | SAAAVLAPR | G2(595-603) | HLA-A*31:01<br>HLA-A*33:01 | 11.69<br>29.26 | 0.207<br>0.125 | 25 | 0.9064 | Non-Allergen | Non-Toxin |

| | | | | | | | | | |
|---|---|---|---|---|---|---|---|---|---|
| | | | HLA-A*68:01 | 3.4 | 0.052 | | | | |
| G2 | VAISTYTTR | G2(578-586) | HLA-A*31:01<br>HLA-A*33:01<br>HLA-A*68:01 | 80.5<br>406.55<br>42.18 | 0.251<br>0.305<br>0.271 | 25 | 0.8881 | Non-Allergen | Non-Toxin |
| G2 | SSTARHSAR | G2(324-332) | HLA-A*31:01<br>HLA-A*33:01 | 21.44<br>133.09 | 0.335<br>0.425 | 25 | 0.4960 | Non-Allergen | Non-Toxin |
| G2 | ASGSGPRLR | G2(69-77) | HLA-A*31:01 | 463.37 | 0.475 | 25 | 0.5217 | Allergen | Non-Toxin |
| G2,G3,G4 | TTASDQILI | G2(562-570)<br>G3(563-571)<br>G4(575-583) | HLA-A*68:02 | 50.22 | 0.165 | 75 | 0.0917 | Non-Allergen | Non-Toxin |
| G2 | DTFDYPGRA | G2(611-619) | HLA-A*68:02 | 83.56 | 0.216 | 25 | -0.0261 | Allergen | Non-Toxin |
| G2 | APRSALALL | G2(601-609) | HLA-B*07:02 | 3.98 | 0.007 | 25 | 0.1803 | Allergen | Non-Toxin |
| G2 | APLNPPLPL | G2(158-166) | HLA-B*07:02<br>HLA-B*35:01 | 15.7<br>726.11 | 0.013<br>0.421 | 25 | 0.3748 | Allergen | Non-Toxin |
| G2 | RPRPLLLLF | G2(2-10) | HLA-B*07:02<br>HLA-B*08:01<br>HLA-B*35:01<br>HLA-B*53:01 | 7.74<br>1407.49<br>367.66<br>390.96 | 0.018<br>0.475<br>0.235<br>0.109 | 25 | 1.1136 | Allergen | Non-Toxin |
| G2 | AVLAPRSAL | G2(598-606) | HLA-B*07:02 | 32.5 | 0.082 | 25 | 0.6495 | Non-Allergen | Non-Toxin |

| | | | | | | | | | |
|---|---|---|---|---|---|---|---|---|---|
| G2 | RPATAGAAA | G2(101-109) | HLA-B*07:02 | 6.64 | 0.093 | 25 | 1.0339 | Allergen | Non-Toxin |
| G2 | APAHDTSPV | G2(114-122) | HLA-B*07:02 | 19.77 | 0.206 | 25 | 0.5456 | Non-Allergen | Non-Toxin |
| G2 | RPLPTVEQY | G2(523-531) | HLA-B*07:02<br>HLA-B*35:01<br>HLA-B*53:01 | 4852.82<br>153.91<br>767.92 | 0.476<br>0.033<br>0.044 | 25 | 0.4890 | Allergen | Non-Toxin |
| G2 | NPFAPDVAA | G2(60-68) | HLA-B*35:01 | 153.34 | 0.461 | 25 | 0.3506 | Allergen | Non-Toxin |
| G2,G3,G4 | GEVGRGIAL | G2(361-369)<br>G3(362-370)<br>G4(374-382) | HLA-B*40:01<br>HLA-B*44:02<br>HLA-B*44:03 | 10.02<br>1681.25<br>1764.83 | 0.016<br>0.38<br>0.379 | 75 | 0.9078 | Allergen | Non-Toxin |
| G2,G3,G4 | IENAAGHRV | G2(570-578)<br>G3(571-579)<br>G4(583-591) | HLA-B*40:01 | 441.19 | 0.406 | 75 | -0.3547 | Allergen | Non-Toxin |
| G2 | VEQYSKTFF | G2(528-536) | HLA-B*44:02<br>HLA-B*44:03 | 491.65<br>766.78 | 0.233<br>0.27 | 25 | -0.1939 | Allergen | Non-Toxin |
| G2 | PARPLGSTW | G2(79-87) | HLA-B*53:01<br>HLA-B*57:01<br>HLA-B*58:01 | 4659.76<br>360.51<br>613.6 | 0.485<br>0.266<br>0.286 | 25 | -0.5260 | Non-Allergen | Non-Toxin |
| G3,G4 | AAEYDQTTY | G3(477-485)<br>G4(489-497) | HLA-A*01:01<br>HLA-B*35:01 | 904.91<br>697.44 | 0.087<br>0.363 | 50 | 0.3985 | Allergen | Non-Toxin |
| G3,G4 | DSQPFALPY | G3(47-55)<br>G4(59-67) | HLA-A*01:01<br>HLA-A*26:01 | 169.23<br>987.37 | 0.182<br>0.205 | 50 | 0.7453 | Allergen | Non-Toxin |

| | | | | | | | | | |
|---|---|---|---|---|---|---|---|---|---|
| | | | HLA-B*35:01 | 62.2 | 0.21 | | | | |
| G3,G4 | YGSSTNPMY | G3(485-493) | HLA-A*01:01 | 1826.53 | 0.388 | 50 | 0.5036 | Allergen | Non- |
| | | G4(497-505) | HLA-A*30:02 | 146.87 | 0.361 | | | | Toxin |
| | | | HLA-B*35:01 | 137.2 | 0.318 | | | | |
| G3 | YVSDTVTLV | G3(493-501) | | 13.97 | 0.04 | 25 | 0.4878 | Allergen | Non- |
| | | | HLA-A*02:01 | 4.33 | 0.018 | | | | Toxin |
| | | | HLA-A*02:03 | 6.24 | 0.013 | | | | |
| | | | HLA-A*02:06 | 1201.4 | 0.433 | | | | |
| | | | HLA-A*26:01 | 9.52 | 0.014 | | | | |
| | | | HLA-A*68:02 | | | | | | |
| G3,G4 | QQYSKTFYV | G3(530-538) | HLA-A*02:01 | 8.55 | 0.072 | 50 | -0.0211 | Non- | Non- |
| | | G4(542-550) | HLA-A*02:03 | 8.95 | 0.084 | | | Allergen | Toxin |
| | | | HLA-A*02:06 | 3.77 | 0.018 | | | | |
| G3,G4 | VLAPHSALA | G3(600-608) | HLA-A*02:01 | 70.47 | 0.351 | 50 | 0.1324 | Allergen | Non- |
| | | G4(612-620) | HLA-A*02:03 | 6.32 | 0.072 | | | | Toxin |
| G3 | YAAPLNPLL | G3(156-164) | HLA-A*02:01 | 195.45 | 0.393 | 25 | 0.3541 | Allergen | Non- |
| | | | HLA-A*02:06 | 26.17 | 0.079 | | | | Toxin |
| | | | HLA-A*68:02 | 60.56 | 0.101 | | | | |
| | | | HLA-B*35:01 | 99.97 | 0.244 | | | | |
| | | | HLA-B*51:01 | 1334.5 | 0.117 | | | | |
| | | | HLA-B*53:01 | 394.79 | 0.196 | | | | |
| | | | HLA-B*58:01 | 209.8 | 0.491 | | | | |

| | | | | | | | | | |
|---|---|---|---|---|---|---|---|---|---|
| G3,G4 | RVDSQPFAL | G3(45-53) | HLA-A*02:01 | 682.57 | 0.407 | 50 | 1.1623 | Allergen | Non-Toxin |
| | | G4(57-65) | HLA-A*02:06 | 337.57 | 0.239 | | | | |
| | | | HLA-A*32:01 | 906.73 | 0.357 | | | | |
| G3 | SLGAGPTSI | G3(587-595) | HLA-A*02:01 | 524.56 | 0.427 | 25 | 1.3201 | Allergen | Non-Toxin |
| | | | HLA-A*02:03 | 36.21 | 0.166 | | | | |
| G3 | STIAELQRL | G3(642-650) | HLA-A*02:06 | 155.71 | 0.221 | 25 | 0.4050 | Allergen | Non-Toxin |
| | | | HLA-A*26:01 | 1321.82 | 0.375 | | | | |
| | | | HLA-A*68:02 | 391.56 | 0.289 | | | | |
| G3,G4 | SQPFALPYI | G3(48-56) | HLA-A*02:06 | 13.19 | 0.278 | 50 | 0.6905 | Allergen | Non-Toxin |
| | | G4(60-68) | | | | | | | |
| G3 | AQQDKGITI | G3(419-427) | HLA-A*02:06 | 426.6 | 0.3 | 25 | 0.9034 | Allergen | Non-Toxin |
| G3,G4 | KTFYVLPLR | G3(534-542) | HLA-A*03:01 | 73.29 | 0.169 | 50 | 0.9864 | Allergen | Non-Toxin |
| | | G4(546-554) | HLA-A*11:01 | 28.2 | 0.132 | | | | |
| | | | HLA-A*30:01 | 98.07 | 0.308 | | | | |
| | | | HLA-A*31:01 | 6.42 | 0.016 | | | | |
| | | | HLA-A*33:01 | 234.56 | 0.399 | | | | |
| | | | HLA-A*68:01 | 22.48 | 0.286 | | | | |
| G3 | TIAELQRLK | G3(643-651) | HLA-A*03:01 | 136.71 | 0.187 | 25 | 0.5667 | Allergen | Non-Toxin |
| | | | HLA-A*11:01 | 39.49 | 0.102 | | | | |
| | | | HLA-A*68:01 | 23.61 | 0.151 | | | | |
| G3,G4 | RVVRATIRY | G3(186-194) | HLA-A*03:01 | 345.47 | 0.424 | 50 | 0.1178 | Non-Allergen | Non-Toxin |
| | | G4(198-206) | HLA-A*11:01 | 225.25 | 0.446 | | | | |
| | | | HLA-A*26:01 | 4105.69 | 0.425 | | | | |

| | | | | | | | | | |
|---|---|---|---|---|---|---|---|---|---|
| | | | HLA-A*30:01 | 582.74 | 0.479 | | | | |
| | | | HLA-A*30:02 | 47.31 | 0.025 | | | | |
| | | | HLA-A*32:01 | 327.71 | 0.119 | | | | |
| | | | HLA-B*15:01 | 95.76 | 0.12 | | | | |
| G3,G4 | QYSKTFYVL | G3(531-539) | HLA-A*23:01 | 15.73 | 0.03 | 50 | 0.1928 | Allergen | Non-Toxin |
| | | G4(543-551) | HLA-A*24:02 | 15.56 | 0.017 | | | | |
| G3 | MYVSDTVTL | G3(492-500) | HLA-A*23:01 | 64.74 | 0.089 | 25 | 0.4870 | Non-Allergen | Non-Toxin |
| | | | HLA-A*24:02 | 75.92 | 0.068 | | | | |
| G3 | LYAAPLNPL | G3(155-163) | HLA-A*24:02 | 202.42 | 0.394 | 25 | 0.5124 | Allergen | Non-Toxin |
| G3 | AVLEDTIDY | G3(608-616) | HLA-A*26:01 | 6272.01 | 0.457 | 25 | 0.0495 | Non-Allergen | Non-Toxin |
| | | | HLA-A*30:02 | 399.33 | 0.228 | | | | |
| G3 | GTRPRQPPR | G3(73-81) | HLA-A*30:01 | 35.41 | 0.078 | 25 | 1.3409 | Allergen | Non-Toxin |
| | | | HLA-A*31:01 | 15.26 | 0.05 | | | | |
| G3 | SQRPSAAPR | G3(91-99) | HLA-A*30:01 | 71.99 | 0.155 | 25 | 1.0674 | Allergen | Non-Toxin |
| | | | HLA-A*31:01 | 18.26 | 0.098 | | | | |
| G3,G4 | VVRATIRYR | G3(187-195) | HLA-A*30:01 | 89.18 | 0.269 | 50 | 1.2896 | Non-Allergen | Non-Toxin |
| | | G4(199-207) | HLA-A*31:01 | 10.15 | 0.049 | | | | |
| | | | HLA-A*33:01 | 115.11 | 0.183 | | | | |
| G3,G4 | IQQYSKTFY | G3(529-537) | HLA-A*30:02 | 49.53 | 0.089 | 50 | -0.0865 | Allergen | Non-Toxin |
| | | G4(541-549) | HLA-B*15:01 | 86.19 | 0.067 | | | | |
| G3 | VSRYTSTAR | G3(320-328) | HLA-A*31:01 | 25.83 | 0.27 | 25 | 0.1177 | Allergen | Non-Toxin |

| | | | | | | | | | |
|---|---|---|---|---|---|---|---|---|---|
| G3 | RYTSTARHR | G3(322-330) | HLA-A*31:01 | 63.81 | 0.271 | 25 | 1.1345 | Non-Allergen | Non-Toxin |
| G3,G4 | SAWRDQSQR | G3(85-93)<br>G4(97-105) | HLA-A*31:01<br>HLA-A*68:01 | 129.96<br>73.53 | 0.418<br>0.354 | 50 | -0.5414 | Allergen | Non-Toxin |
| G3,G4 | NYAQYRVVR | G3(181-189)<br>G4(193-201) | HLA-A*33:01 | 23.77 | 0.053 | 50 | -0.4795 | Allergen | Non-Toxin |
| G1,G3 | LTPGNTNTR | G1(311-319)<br>G3(311-319) | HLA-A*68:01 | 90.05 | 0.451 | 75 | 1.4464 | Non-Allergen | Non-Toxin |
| G3 | DTIDYPARA | G3(612-620) | HLA-A*68:02 | 34.45 | 0.056 | 25 | 0.1793 | Non-Allergen | Non-Toxin |
| G3 | YTSTARHRL | G3(323-331) | HLA-A*68:02 | 82.34 | 0.273 | 25 | 0.4710 | Non-Allergen | Non-Toxin |
| G3 | DTVTLVNVA | G3(496-504) | HLA-A*68:02 | 132.1 | 0.469 | 25 | 0.7698 | Non-Allergen | Non-Toxin |
| G3 | RPRQPPRPL | G3(75-83) | HLA-B*07:02<br>HLA-B*08:01 | 2.2<br>528.63 | 0.001<br>0.154 | 25 | 1.0982 | Allergen | Non-Toxin |
| G3 | RPRAVLLLL | G3(2-10) | HLA-B*07:02 | 3.91 | 0.01 | 25 | 0.7851 | Non-Allergen | Non-Toxin |
| G3 | APHSALAVL | G3(602-610) | HLA-B*07:02<br>HLA-B*35:01 | 6.35<br>565.52 | 0.011<br>0.407 | 25 | 0.2821 | Non-Allergen | Non-Toxin |
| G3 | APLNPLLPL | G3(158-166) | HLA-B*07:02 | 9.95 | 0.026 | 25 | 0.5871 | Allergen | Non-Toxin |
| G3 | APRRRSAPA | G3(97-105) | HLA-B*07:02 | 5.81 | 0.117 | 25 | 1.4380 | Non-Allergen | Non-Toxin |

| | | | | | | | | | |
|---|---|---|---|---|---|---|---|---|---|
| G3 | SPAPDTAPV | G3(114-122) | HLA-B*07:02<br>HLA-B*35:01 | 20.51<br>138.53 | 0.132<br>0.471 | 25 | 0.5560 | Non-Allergen | Non-Toxin |
| G3,G4 | LPMLPAPPA | G3(14-22)<br>G4(28-36) | HLA-B*07:02 | 31.13 | 0.434 | 50 | 0.4377 | Allergen | Non-Toxin |
| G3,G4 | GVLAPHSAL | G3(599-607)<br>G4(611-619) | HLA-B*07:02 | 401.6 | 0.497 | 50 | 0.3262 | Allergen | Non-Toxin |
| G3 | SAAPRRRSA | G3(95-103) | HLA-B*08:01 | 252.72 | 0.404 | 25 | 1.3541 | Allergen | Non-Toxin |
| G3,G4 | RPLTTIQQY | G3(524-532)<br>G4(536-544) | HLA-B*35:01<br>HLA-B*53:01 | 314.15<br>1626 | 0.072<br>0.11 | 50 | 0.1242 | Allergen | Non-Toxin |
| G3,G4 | QPFALPYIH | G3(49-57)<br>G4(61-69) | HLA-B*35:01 | 259.66 | 0.366 | 50 | 0.9404 | Allergen | Non-Toxin |
| G3,G4 | NPMYVSDTV | G3(490-498)<br>G4(502-510) | HLA-B*51:01 | 604.42 | 0.199 | 50 | 0.9297 | Allergen | Non-Toxin |
| G3 | PPRPLGSAW | G3(79-87) | HLA-B*53:01 | 1823.07 | 0.168 | 25 | -0.0059 | Non-Allergen | Non-Toxin |
| G4 | ATGTNFVLY | G3(160-168) | HLA-A*01:01<br>HLA-A*11:01<br>HLA-A*30:02 | 125.99<br>104.07<br>64.11 | 0.108<br>0.426<br>0.078 | 25 | 0.4157 | Allergen | Non-Toxin |
| G4 | VTPSERLHY | G4(257-265) | HLA-A*01:01<br>HLA-A*26:01<br>HLA-A*30:02 | 1549.38<br>6615.01<br>888.82 | 0.179<br>0.465<br>0.274 | 25 | 1.2534 | Allergen | Non-Toxin |
| G4 | YVSDTVTFV | G4(505-513) | HLA-A*02:01<br>HLA-A*02:03 | 6.45<br>3.29 | <br>0.028 | 25 | 0.3771 | Allergen | Non-Toxin |

| | | | | | | | | | |
|---|---|---|---|---|---|---|---|---|---|
| | | | HLA-A*02:06 | 3.44 | 0.018 | | | | |
| | | | HLA-A*26:01 | 998.92 | 0.01 | | | | |
| | | | HLA-A*68:02 | 5.54 | 0.462 | | | | |
| | | | | | 0.012 | | | | |
| G4 | NLGSGPVSV | G4(599-607) | HLA-A*02:01 | 97.07 | 0.144 | 25 | 1.2649 | Allergen | Non-Toxin |
| | | | HLA-A*02:03 | 35.74 | 0.138 | | | | |
| | | | HLA-A*02:06 | 552.08 | 0.429 | | | | |
| G4 | STVGELQRL | G4(654-662) | HLA-A*02:06 | 345.09 | 0.346 | 25 | 0.5377 | Allergen | Non-Toxin |
| | | | HLA-A*26:01 | 1223.91 | 0.322 | | | | |
| | | | HLA-A*68:02 | 597.68 | 0.334 | | | | |
| G4 | FASDIPAAA | G4(74-82) | HLA-A*02:06 | 65.6 | 0.468 | 25 | -0.3693 | Allergen | Non-Toxin |
| | | | HLA-A*68:02 | 27.23 | 0.221 | | | | |
| G4 | TVGELQRLK | G4(655-663) | HLA-A*03:01 | 508.81 | 0.393 | 25 | 0.6314 | Allergen | Non-Toxin |
| | | | HLA-A*11:01 | 96.04 | 0.155 | | | | |
| | | | HLA-A*68:01 | 157.05 | 0.483 | | | | |
| G4 | SANGELTVK | G4(415-423) | HLA-A*11:01 | 141.76 | 0.26 | 25 | 1.3481 | Non-Allergen | Non-Toxin |
| G4 | ATGAQGVSR | G4(516-524) | HLA-A*11:01 | 260 | 0.295 | 25 | 0.4403 | Allergen | Non-Toxin |
| | | | HLA-A*31:01 | 177.3 | 0.363 | | | | |
| G4 | MYVSDTVTF | G4(504-512) | HLA-A*23:01 | 8.49 | 0.005 | 25 | 0.3988 | Non-Allergen | Non-Toxin |
| | | | HLA-A*24:02 | 9.87 | 0.006 | | | | |
| G4 | STIATGTNF | G4(157-165) | HLA-A*26:01 | 253.81 | 0.105 | 25 | 0.5683 | Allergen | Non-Toxin |
| | | | HLA-A*32:01 | 581.19 | 0.287 | | | | |

| | | | | | | | | | |
|---|---|---|---|---|---|---|---|---|---|
| | | | HLA-B*15:01 | 35.04 | 0.223 | | | | |
| G4 | RSRALLFLL | G4(16-24) | HLA-A*30:01 | 6.58 | 0.092 | 25 | 0.8874 | Non-Allergen | Non-Toxin |
| | | | HLA-A*32:01 | 53.71 | 0.327 | | | | |
| | | | HLA-B*57:01 | 35.05 | 0.391 | | | | |
| G4 | SQRPAASTR | G4(103-111) | HLA-A*30:01 | 123.26 | 0.11 | 25 | 0.7163 | Non-Allergen | Non-Toxin |
| | | | HLA-A*31:01 | 46.11 | 0.089 | | | | |
| G4 | RYSSSARHK | G4(334-342) | HLA-A*30:01 | 97.57 | 0.131 | 25 | 0.7724 | Non-Allergen | Non-Toxin |
| G4 | VSRSLDWSK | G4(522-530) | HLA-A*30:01 | 26.85 | 0.161 | 25 | 1.4409 | Non-Allergen | Non-Toxin |
| G4 | STRRRPAPA | G4(109-117) | HLA-A*30:01 | 8.07 | 0.174 | 25 | 1.3811 | Non-Allergen | Non-Toxin |
| G4 | GARPRQPIR | G4(85-93) | HLA-A*30:01 | 216.27 | 0.363 | 25 | 0.6837 | Non-Allergen | Non-Toxin |
| G4 | ATMRSRALL | G4(13-21) | HLA-A*30:01 | 46.29 | 0.438 | 25 | 1.0875 | Non-Allergen | Non-Toxin |
| G4 | AALEDTADY | G4(620-628) | HLA-A*30:02 | 284.26 | 0.486 | 25 | 0.5086 | Allergen | Non-Toxin |
| | | | HLA-B*35:01 | 151.58 | 0.321 | | | | |
| G4 | SSARHKLRR | G4(337-345) | HLA-A*31:01 | 45.18 | 0.212 | 25 | -0.7214 | Non-Allergen | Non-Toxin |
| G4 | SSSARHKLR | G4(336-344) | HLA-A*31:01 | 28.74 | 0.284 | 25 | 0.6404 | Non-Allergen | Non-Toxin |
| G4 | VSRYSSSAR | G4(332-340) | HLA-A*31:01 | 24.14 | 0.379 | 25 | -0.0539 | Allergen | Non-Toxin |

| | | | | | | | | | |
|---|---|---|---|---|---|---|---|---|---|
| G4 | STSPLTSTI | G4(151-159) | HLA-A*32:01 | 132.3 | 0.148 | 25 | 0.4656 | Allergen | Non-Toxin |
| | | | HLA-A*68:02 | 16.6 | 0.02 | | | | |
| | | | HLA-B*58:01 | 199.57 | 0.483 | | | | |
| G4 | TMRSRALLF | G4(14-22) | HLA-A*32:01 | 277.33 | 0.383 | 25 | 1.1537 | Non-Allergen | Non-Toxin |
| | | | HLA-B*08:01 | 43.65 | 0.151 | | | | |
| | | | HLA-B*15:01 | 24.72 | 0.225 | | | | |
| G4 | TPSERLHYR | G4(258-266) | HLA-A*33:01 | 128.84 | 0.099 | 25 | 0.9733 | Allergen | Non-Toxin |
| | | | HLA-A*68:01 | 115.34 | 0.489 | | | | |
| G4 | SVHGDATMR | G4(8-16) | HLA-A*68:01 | 29.58 | 0.108 | 25 | 0.4918 | Allergen | Non-Toxin |
| G4 | TIATGTNFV | G4(158-166) | HLA-A*68:02 | 9.22 | 0.096 | 25 | 0.4795 | Allergen | Non-Toxin |
| G4 | DTADYPARA | G4(624-632) | HLA-A*68:02 | 42.23 | 0.1 | 25 | 0.3311 | Allergen | Non-Toxin |
| G4 | NVATGAQGV | G4(514-522) | HLA-A*68:02 | 27.26 | 0.103 | 25 | 0.8167 | Allergen | Non-Toxin |
| G4 | DTVTFVNVA | G4(508-516) | HLA-A*68:02 | 51.21 | 0.29 | 25 | 0.7270 | Allergen | Non-Toxin |
| G4 | LTVKLYTSV | G4(420-428) | HLA-A*68:02 | 25.24 | 0.292 | 25 | 0.0546 | Non-Allergen | Non-Toxin |
| G4 | ELVTPSERL | G4(255-263) | HLA-A*68:02 | 546.37 | 0.349 | 25 | 0.2873 | Allergen | Non-Toxin |
| G4 | SVSAVGVLA | G4(606-614) | HLA-A*68:02 | 68.4 | 0.371 | 25 | 0.8373 | Non-Allergen | Non-Toxin |

| | | | | | | | | | |
|---|---|---|---|---|---|---|---|---|---|
| G4 | RPRQPIRPL | G4(87-95) | HLA-B*07:02 | 1.95 | 0.001 | 25 | 0.6403 | Allergen | Non-Toxin |
| | | | HLA-B*08:01 | 288.09 | 0.169 | | | | |
| G4 | APHSALAAL | G4(614-622) | HLA-B*07:02 | 3.95 | 0.005 | 25 | 0.2903 | Allergen | Non-Toxin |
| | | | HLA-B*35:01 | 235.4 | 0.27 | | | | |
| G4 | APAPDTAPV | G4(126-134) | HLA-B*07:02 | 22.51 | 0.123 | 25 | 0.4772 | Non-Allergen | Non-Toxin |
| G4 | RPAPAGASP | G4(113-121) | HLA-B*07:02 | 102.46 | 0.225 | 25 | 1.3210 | Allergen | Non-Toxin |
| G4 | QPIRPLGSA | G4(90-98) | HLA-B*07:02 | 121.15 | 0.374 | 25 | -0.1783 | Non-Allergen | Non-Toxin |
| G4 | DATMRSRAL | G4(12-20) | HLA-B*08:01 | 103.34 | 0.056 | 25 | 1.2749 | Allergen | Non-Toxin |

**Table S10: MHC-I restricted CTL ORF3 Genotypes 1-4 all Predicted Epitopes with their Immunogenic Data**

| Genotypes | Epitopes | Start-End Positions | Alleles | Binding Affinity | %Rank-EL | Conservancy (%) | Antigenicity Score | Allergenicity | Toxicity |
|---|---|---|---|---|---|---|---|---|---|
| G1,G2,G3 | AVPAVVSGV | G1(49-57) | HLA-A*02:03 | 17.1 | 0.271 | 75 | 0.5575 | Non-Allergen | Non-Toxin |
| | | G2(49-57) | HLA-A*02:06 | 30.29 | 0.229 | | | | |
| | | G3(48-56) | HLA-A*68:02 | 35.64 | 0.173 | | | | |
| G1,G2,G3 | AVVGGAAAV | G1(42-50) | HLA-A*02:03 | 15.51 | 0.291 | 75 | 0.6468 | Non-Allergen | Non-Toxin |
| | | G2(42-50) | HLA-A*02:06 | 17.83 | 0.231 | | | | |
| | | G3(41-49) | HLA-A*68:02 | 96.89 | 0.49 | | | | |
| G1,G2 | ILSPSQSPI | G1(61-69) | HLA-A*02:03 | 12.94 | 0.338 | 100 | 0.1343 | Allergen | Non-Toxin |

| | | | | | | | | | |
|---|---|---|---|---|---|---|---|---|---|
| | | G2(61-69) | | | | | | | |
| G1,G2,G3,G4 | AVVSGVTGL | G1(52-60) | HLA-A*02:03 | 91.8 | 0.358 | 100 | 0.8755 | Non-Allergen | Non-Toxin |
| | | G2(52-60) | HLA-A*02:06 | 102.17 | 0.192 | | | | |
| | | G3(51-59) | | | | | | | |
| | | G4(41-49) | | | | | | | |
| G1 | SAPPLPHVV | G1(106-114) | HLA-A*02:06 | 1567.85 | 0.369 | 75 | 0.6058 | Non-Allergen | Non-Toxin |
| | | | HLA-A*68:02 | 906.47 | 0.225 | | | | |
| | | | HLA-B*51:01 | 2361.71 | 0.062 | | | | |
| G1 | HSAPLGVTR | G1(96-104) | HLA-A*11:01 | 398.29 | 0.318 | 50 | 1.4095 | Allergen | Non-Toxin |
| | | | HLA-A*31:01 | 49.96 | 0.061 | | | | |
| | | | HLA-A*33:01 | 152.86 | 0.067 | | | | |
| | | | HLA-A*68:01 | 8.29 | 0.01 | | | | |
| G1 | VTRPSAPPL | G1(102-110) | HLA-A*30:01 | 12.12 | 0.046 | 75 | 0.5426 | Non-Allergen | Non-Toxin |
| | | | HLA-B*07:02 | 116.65 | 0.32 | | | | |
| G1 | SFAAPMGSR | G1(5-13) | HLA-A*31:01 | 68.49 | 0.482 | 25 | 0.4133 | Non-Allergen | Non-Toxin |
| | | | HLA-A*33:01 | 83.33 | 0.183 | | | | |
| G1 | DLPQLGPRR | G1(115-123) | HLA-A*33:01 | 921.49 | 0.383 | 75 | 0.6664 | Non-Allergen | Non-Toxin |
| G1 | TPSPPMSPL | G1(74-82) | HLA-B*07:02 | 7.95 | 0.007 | 25 | 0.3156 | Non-Allergen | Non-Toxin |
| | | | HLA-B*35:01 | 92.62 | 0.111 | | | | |
| | | | HLA-B*51:01 | 3870.63 | 0.253 | | | | |

| | | | | | | | | | |
|---|---|---|---|---|---|---|---|---|---|
| | | | HLA-B*53:01 | 1296.62 | 0.279 | | | | |
| G1,G2 | RPVSRLAAV | G1(35-43) | HLA-B*07:02 | 4.02 | 0.024 | 75 | 0.2097 | Non-Allergen | Non-Toxin |
| | | G2(35-43) | HLA-B*08:01 | 84.48 | 0.197 | | | | |
| G1 | SPLRPGLDL | G1(80-88) | HLA-B*07:02 | 17.92 | 0.033 | 50 | 0.7262 | Non-Allergen | Non-Toxin |
| G1 | APMGSRPCA | G1(8-16) | HLA-B*07:02 | 38.59 | 0.248 | 50 | 0.2408 | Allergen | Non-Toxin |
| G1 | NPPDHSAPL | G1(92-100) | HLA-B*07:02 | 179.18 | 0.274 | 25 | 0.3699 | Non-Allergen | Non-Toxin |
| G1,G2 | SPSQSPIFI | G1(63-71) | HLA-B*07:02 | 463.59 | 0.289 | 100 | 0.3737 | Non-Allergen | Non-Toxin |
| | | | HLA-B*51:01 | 2185.66 | 0.136 | | | | |
| | | | HLA-B*53:01 | 441.88 | 0.231 | | | | |
| G1 | RPSAPPLPH | G1(104-112) | HLA-B*07:02 | 737.73 | 0.397 | 50 | 0.8012 | Allergen | Non-Toxin |
| G1 | FANPPDHSA | G1(90-98) | HLA-B*35:01 | 398.81 | 0.499 | 25 | -0.0570 | Non-Allergen | Non-Toxin |
| G2 | QTLPLRPGL | G2(78-86) | HLA-A*32:01 | 1866.86 | 0.469 | 2 | 1.3905 | Non-Allergen | Non-Toxin |
| | | | HLA-A*68:02 | 755.91 | 0.388 | | | | |

| | | | | | | | | | |
|---|---|---|---|---|---|---|---|---|---|
| G2 | DLPQPGLRR | G2(115-123) | HLA-A*32:01 | 1569.24 | 0.324 | 75 | -0.9390 | Non-Allergen | Non-Toxin |
| G2 | TPLPQTLPL | G2(74-82) | HLA-B*07:02 | 13.21 | 0.023 | 25 | 0.5289 | Non-Allergen | Non-Toxin |
| | | | HLA-B*08:01 | 1202.93 | 0.269 | | | | |
| | | | HLA-B*35:01 | 27.36 | 0.071 | | | | |
| | | | HLA-B*51:01 | 1303.35 | 0.13 | | | | |
| | | | HLA-B*53:01 | 269.11 | 0.163 | | | | |
| G2 | QPTPLPQTL | G2(72-80) | HLA-B*07:02 | 310.28 | 0.035 | 25 | 0.9666 | Non-Allergen | Non-Toxin |
| | | | HLA-B*08:01 | 9910.88 | 0.218 | | | | |
| | | | HLA-B*35:01 | 551.03 | 0.073 | | | | |
| | | | HLA-B*51:01 | 3681.86 | 0.065 | | | | |
| | | | HLA-B*53:01 | 635.92 | 0.026 | | | | |
| G2 | LPLRPGLDL | G2(80-88) | HLA-B*07:02 | 37.95 | 0.1 | 50 | 1.3438 | Non-Allergen | Non-Toxin |
| | | | HLA-B*51:01 | 2402.87 | 0.478 | | | | |
| | | | HLA-B*53:01 | 991.93 | 0.485 | | | | |
| G2 | RPSAPPLPP | G2(104-112) | HLA-B*07:02 | 493.76 | 0.4 | 100 | 1.0338 | Allergen | Non-Toxin |
| G2 | EIRPSAPPL | G2(102-110) | HLA-B*07:02 | 410.38 | 0.419 | 25 | 1.5610 | Non-Allergen | Non-Toxin |

| | | | | | | | | | |
|---|---|---|---|---|---|---|---|---|---|
| G2 | APMGSPPCA | G2(8-16) | HLA-B*07:02 | 286.65 | 0.432 | 50 | -0.0242 | Allergen | Non-Toxin |
| G3 | ALDSRPAPL | G3(88-96) | HLA-A*02:01 | 181.64 | 0.301 | 25 | 1.8881 | Non-Allergen | Non-Toxin |
| G3,G4 | ILSPSPSPI | G3(60-68) | HLA-A*02:01 | 71.25 | 0.436 | 100 | 0.5414 | Allergen | Non-Toxin |
| | | G4(50-58) | HLA-A*02:03 | 7.51 | 0.12 | | | | |
| G3,G4 | SAPPLPPVV | G3(105-113) | HLA-A*02:06 | 1260.27 | 0.357 | 100 | 0.8836 | Allergen | Non-Toxin |
| | | G4(95-103) | HLA-A*68:02 | 2145.19 | 0.441 | | | | |
| | | | HLA-B*51:01 | 1655.72 | 0.05 | | | | |
| G3,G4 | DLPQLGLRR | G3(114-122) | HLA-A*33:01 | 816.02 | 0.352 | 100 | 0.3641 | Non-Allergen | Non-Toxin |
| | | G4(104-112) | | | | | | | |
| G3 | RPASRLAAV | G3(34-42) | HLA-B*07:02 | 3.07 | 0.011 | 75 | 0.4496 | Non-Allergen | Non-Toxin |
| | | | HLA-B*08:01 | 56.51 | 0.166 | | | | |
| G3 | SPMGSPCAL | G3(8-16) | HLA-B*07:02 | 5.49 | 0.014 | 25 | 0.0415 | Allergen | Non-Toxin |
| | | | HLA-B*08:01 | 856.53 | 0.449 | | | | |
| | | | HLA-B*35:01 | 49.79 | 0.148 | | | | |
| G3,G4 | SPSPSPIFI | G3(62-70) | HLA-B*07:02 | 340.93 | 0.159 | 100 | 0.6812 | Non-Allergen | Non-Toxin |
| | | G4(52-60) | HLA-B*51:01 | 798.64 | 0.027 | | | | |
| | | | HLA-B*53:01 | 213.02 | 0.086 | | | | |

| | | | | | | | | | |
|---|---|---|---|---|---|---|---|---|---|
| G3 | TPSPPMSFH | G3(73-81) | HLA-B*35:01 | 1577.98 | 0.483 | 25 | 0.4056 | Non-Allergen | Non-Toxin |
| G4 | FIQPTPSHL | G4(59-67) | HLA-A*02:01 | 543.74 | 0.215 | 25 | 0.6823 | Non-Allergen | Non-Toxin |
| | | | HLA-A*02:03 | 92.58 | 0.095 | | | | |
| | | | HLA-A*02:06 | 283.55 | 0.121 | | | | |
| G4 | FQPPPGLEL | G4(69-77) | HLA-A*02:01 | 1774.01 | 0.453 | 25 | 0.6605 | Allergen | Non-Toxin |
| | | | HLA-A*02:03 | 1414.96 | 0.399 | | | | |
| | | | HLA-A*02:06 | 175.56 | 0.103 | | | | |
| | | | HLA-B*15:01 | 1362.89 | 0.403 | | | | |
| G4 | SVHSAPLGV | G4(83-91) | HLA-A*02:03 | 50.23 | 0.249 | 25 | 1.1168 | Allergen | Non-Toxin |
| | | | HLA-A*02:06 | 197.27 | 0.286 | | | | |
| | | | HLA-A*68:02 | 107.65 | 0.17 | | | | |
| G4 | LTFQPPPGL | G4(67-75) | HLA-A*02:06 | 491.56 | 0.341 | 25 | 0.9293 | Allergen | Non-Toxin |
| | | | HLA-A*32:01 | 1087.35 | 0.305 | | | | |
| | | | HLA-A*68:02 | 307.47 | 0.155 | | | | |
| G4 | ELALGSQSV | G4(76-84) | HLA-A*68:02 | 127.56 | 0.345 | 25 | 1.4297 | Non-Allergen | Non-Toxin |
| G4 | QPTPSHLTF | G4(61-69) | HLA-B*07:02 | 160.82 | 0.07 | 25 | 1.4152 | Non-Allergen | Non-Toxin |
| | | | HLA-B*08:01 | 7718.83 | 0.424 | | | | |
| | | | HLA-B*35:01 | 17.37 | 0.012 | | | | |
| | | | HLA-B*51:01 | 2837.19 | 0.151 | | | | |
| | | | HLA-B*53:01 | 67.46 | 0.007 | | | | |

| | | | | | | | | | |
|---|---|---|---|---|---|---|---|---|---|
| G4 | RPVSRLAVA | G4(26-34) | HLA-B*07:02 | 13 | 0.182 | 25 | -0.0691 | Allergen | Non-Toxin |

**Table S11: MHC-II restricted HTL ORF2 and ORF3 Genotypes 1-4 all Predicted Epitopes**

| Proteins | Genotypes | Epitopes | Start-End Positions | Alleles | Binding Affinity | %Rank-EL |
|---|---|---|---|---|---|---|
| ORF2 | G1,G2,G3,G4 | TIRYRPLVPNAVGGY | G1(191-205) | DRB1-0101 | 4.93 | 0 |
| | | | G2(191-205) | HLA-DQA10101-DQB10501 | 6361.89 | 0.59 |
| | | | G3(191-205) | | | |
| | | | G4(203-217) | | | |
| | G1,G2,G3,G4 | PSRPFSVLRANDVLW | G1(458-472) | DRB1-0101 | 3.17 | 0.08 |
| | | | G2(457-471) | | | |
| | | | G3(458-472) | | | |
| | | | G4(470-484) | | | |
| | G1,G3,G4 | ELEFRNLTPGNTNTR | G1(305-319) | DRB1_0101 | 10.86 | 0.58 |
| | | | G2(305-319) | | | |
| | | | G3(305-319) | | | |
| | G1 | WTKVTLDGRPLSTIQ | G1(516-530) | DRB1_0301 | 15.26 | 0.07 |
| | G1,G2,G3,G4 | SELVIPSERLHYRNQ | G1(242-256) | DRB1_0301 | 102.09 | 0.56 |
| | | | G2(242-256) | DRB1_1302 | 373.2 | 0.38 |
| | | | G3(242-256) | | | |
| | | | G4(242-256) | | | |
| | G1 | TNPFAPDVTAAAGAG | G1(59-73) | DRB1_0401 | 35.25 | 0 |

| | | | | | |
|---|---|---|---|---|---|
| | | | DRB1_0405 | 495.19 | 0.44 |
| | | | DRB3_0101 | 179.27 | 0.14 |
| | | | DRB3_0202 | 275.36 | 0.13 |
| | | | HLA-DQA10301-DQB10302 | 3594.51 | 0.76 |
| | | | HLA-DQA10401-DQB10402 | 978.32 | 0.65 |
| G1,G2,G3,G4 | VKLYTSVENAQQDKG | G1(410-424) | DRB1_0401 | 75.51 | 0 |
| | | G2(409-423) | DRB1_0405 | 100.17 | 0.07 |
| | | G3(410-424) | DRB1_0802 | 491.19 | 0.2 |
| | | G4(422-436) | DRB1_1101 | 590.98 | 0.81 |
| | | | HLA-DQA10301-DQB10302 | 1912.08 | 0.17 |
| | | | HLA-DQA10401-DQB10402 | 793.97 | 0.42 |
| G1 | KDLYFTSTNGVGEIG | G1(351-365) | DRB1_0401 | 74.36 | 0.41 |
| G1,G2,G3,G4 | THIMATEASNYAQYR | G1(172-186) | DRB1_0401 | 79.87 | 0.62 |
| | | G2(172-186) | | | |
| | | G3(172-186) | | | |
| | | G4(184-198) | | | |
| G1 | GPVYVSDSVTLVNVA | G1(490-504) | DRB1_0401 | 43.4 | 0.64 |
| | | | DRB3_0101 | 8.8 | 0.02 |
| | | | DRB3_0202 | 79.23 | 0.34 |
| | | | HLA-DQA10501-DQB10201 | 647.36 | 0.59 |
| G1,G2,G3 | VQPGIASELVIPSER | G1(236-250) | DRB1_0401 | 110 | 0.68 |
| | | G2(236-250) | DRB4_0101 | 105.92 | 0.27 |
| | | G3(236-250) | HLA-DPA10301-DPB10402 | 629.55 | 0.96 |
| | | | HLA-DQA10501-DQB10201 | 751.57 | 0.95 |

| | | | | | |
| --- | --- | --- | --- | --- | --- |
| | | | HLA-DQA10301-DQB10302 | 1476.39 | 0.93 |
| G1,G2,G4 | NQGWRSVETSGVAEE | G1(255-269) | DRB1_0401 | 347.98 | 0.74 |
| | | G2(255-269) | DRB1_0701 | 178.31 | 0.28 |
| | | G4(267-281) | DRB1_0901 | 252.3 | 0.3 |
| | | | HLA-DQA10501-DQB10201 | 659.3 | 0.51 |
| | | | HLA-DQA10301-DQB10302 | 524.07 | 0.53 |
| | | | HLA-DQA10401-DQB10402 | 242.55 | 0.37 |
| G1,G2,G3,G4 | KLSFWEAGTTKAGYP | G1(544-558) | DRB1_0401 | 112.49 | 0.79 |
| | | G2(543-557) | HLA-DQA10501-DQB10301 | 42 | 0.42 |
| | | G3(544-558) | | | |
| | | G4(566-570) | | | |
| G1 | AGYPYNYNTTASDQL | G1(555-569) | DRB1_0405 | 168.87 | 0.29 |
| | | | DRB3_0202 | 80.06 | 0.14 |
| G1 | AAPLTAVAPAHDTPP | G1(107-121) | DRB1_0405 | 543.54 | 0.64 |
| | | | HLA-DQA10301-DQB10302 | 1270.36 | 0.1 |
| G1 | FMKDLYFTSTNGVGE | G1(349-363) | DRB1_0701 | 31.27 | 0.23 |
| G1,G2,G3,G4 | ATIRYRPLVPNAVGG | G1(190-204) | DRB1_0701 | 65.8 | 0.48 |
| | | G2(190-204) | HLA-DQA10401-DQB10402 | 83.52 | 0.39 |
| | | G3(190-204) | | | |
| | | G4(202-216) | | | |
| G1,G2.G3.G4 | TAELTTTAATRFMKD | G1(338-352) | DRB1_0701 | 61.68 | 0.57 |
| | | G2(337-351) | | | |
| | | G3(338-352) | | | |
| | | G4(350-364) | | | |
| G1 | PYNYNTTASDQLLVE | G1(558-572) | DRB1_0701 | 203.16 | |

| | | | | | |
|---|---|---|---|---|---|
| | | | HLA-DQA10501-DQB10201 | 278.16 | 0.78 |
| | | | | | 0.18 |
| G1,G2,G3,G4 | GQLFYSRPVVSANGE | G1(393-407) | DRB1_0802 | 81.58 | 0.48 |
| | | G2(392-406) | HLA-DQA10401-DQB10402 | 43.43 | 0.58 |
| | | G3(393-407) | | | |
| | | G4(405-419) | | | |
| G1,G2,G3 | LRRQYNLSTSPLTSS | G1(132-146) | DRB1_0901 | 17.77 | 0.68 |
| | | G2(132-146) | | | |
| | | G3(132-146) | | | |
| G1,G2,G3,G4 | TNTPYTGALGLLDFA | G1(289-303) | DRB1_0901 | 62.73 | 0.82 |
| | | G2(289-303) | | | |
| | | G3(289-303) | | | |
| | | G4(301-315) | | | |
| G1 | VSRYSSTARHRLRRG | G1(320-334) | DRB1_1101 | 53.23 | 0.96 |
| | | | DRB1_1302 | 453.39 | 0.26 |
| | | | HLA-DPA10201-DPB10501 | 1612.74 | 0.57 |
| G1,G2.G3.G4 | STDVRILVQPGIASE | G1(229-243) | DRB1_1201 | 156.13 | 0.03 |
| | | G2(229-243) | HLA-DPA10201-DPB11401 | 964.45 | 0.49 |
| | | G3(229-243) | | | |
| | | G4(241-255 | | | |
| G1 | SISAVAVLAPHSVLA | G1(594-608) | DRB1_1201 | 130.14 | 0.62 |
| G1,G2.G3.G4 | NTHIMATEASNYAQY | G1(171-185) | DRB1_1201 | 535.3 | 0.67 |
| | | G2(171-185) | | | |
| | | G3(171-185) | | | |

| | | | | | |
|---|---|---|---|---|---|
| | | G4(183-197 ) | | | |
| G1 | QSTVAELQRLKMKVG | G1(641-655) | DRB1_1201 | 320.59 | 0.9 |
| G1,G2 | YAQYRVARATIRYRP | G1(182-196) | DRB1_1302 | 83.28 | 0.79 |
| | | G2(182-196) | DRB5_0101 | 4.99 | 0.02 |
| | | | HLA-DPA10201-DPB10501 | 656.12 | 0.78 |
| G1,G2.G3 | EPTVKLYTSVENAQQ | G1(407-421) | DRB1_1501 | 99.25 | 0.15 |
| | | G2(406-420) | | | |
| | | G3(407-421) | | | |
| G1 | TGTNLVLYAAPLSPL | G1(149-163) | DRB1_1501 | 16.22 | 0.23 |
| G1,,G2,G3,G4 | GSPVNSYTNTPYTGA | G1(282-296) | DRB1_1501 | 200.31 | |
| | | G2(282-296) | HLA-DQA10101-DQB10501 | 4800.49 | 0.25 |
| | | G3(282-296) | | | 0.27 |
| | | G4(282-296) | | | |
| G1,G3 | RVAISTYTTSLGAGP | G1(578-592) | DRB1_1501 | 107.13 | 0.31 |
| | | G3(578-592) | | | |
| G1,G2,G3,G4 | RVVIQDYDNQHEQD | G1(437-451) | DRB1_1501 | 441.52 | |
| | | G2(436-450) | HLA-DQA10101-DQB10501 | 961.5 | 0.46 |
| | | G3(437-451) | | | 0.05 |
| | | G4(449-463) | | | |
| G1,G2,G3 | RRQYNLSTSPLTSSV | G1(133-147) | DRB3_0202 | 13.04 | 0.54 |
| | | G2(133-147) | | | |
| | | G3(133-147) | | | |
| | | G4(133-147) | | | |
| G1,G4 | ESRVVIQDYDNQHEQ | G1(435-449) | DRB4_0101 | 503.49 | 0.24 |

| | | | | | |
|---|---|---|---|---|---|
| | | G4(447-461) | | | |
| G1 | YTSVENAQQDKGIAI | G1(413-427) | DRB4_0101 | 1419.39 | 0.8 |
| G1,G2,G3,G4 | DVRILVQPGIASELV | G1(231-245) | DRB4_0101 | 27.24 | 0.83 |
| | | G2(231-245) | | | |
| | | G3(231-245) | | | |
| | | G4(243-257) | | | |
| G1 | IGRGIALTLFNLADT | G1(364-378) | HLA-DPA10201-DPB10101 | 102.27 | 0.45 |
| | | | HLA-DPA10103-DPB10201 | 37.9 | 0.77 |
| | | | HLA-DPA10103-DPB10401 | 32.46 | 0.28 |
| | | | HLA-DPA10301-DPB10402 | 65.72 | 0.54 |
| G1,G2,G3,G4 | RATIRYRPLVPNAVG | G1(189-203) | HLA-DPA10103-DPB10201 | 420.85 | 0.96 |
| | | G2(189-203) | | | |
| | | G3(189-203) | | | |
| | | G4(201-215) | | | |
| G1,G2,G3 | PTVKLYTSVENAQQD | G1(408-422) | HLA-DPA10201-DPB11401 | 1328.25 | 0.1 |
| | | G2(407-421) | | | |
| | | G3(408-422) | | | |
| G1 | ASRRRPTTAGAAPLT | G1(97-111) | HLA-DPA10201-DPB11401 | 1666.68 | 0.39 |
| G1 | PRVRQPARPLGSAWR | G1(74-88) | HLA-DPA10201-DPB11401 | 1357.58 | 0.88 |
| G1 | PHSVLALLEDTMDYP | G1(603-617) | HLA-DQA10501-DQB10201 | 181.03 | 0.26 |
| G1,G2,G3,G4 | GGGFWGDRVDSQPFA | G1(38-52) | HLA-DQA10501-DQB10201 | 538.57 | 0.52 |
| | | G2(38-52) | HLA-DQA10301-DQB10302 | 2224.54 | 0.72 |
| | | G3(38-52) | | | |

| | | | | | |
| --- | --- | --- | --- | --- | --- |
| | | G4(50-64) | | | |
| G1,G2,G3,G4 | TVKLYTSVENAQQDK | G1(409-423) | HLA-DQA10501-DQB10201 | 1253.65 | 0.98 |
| | | G2(408-422) | | | |
| | | G3(409-423) | | | |
| | | G4(421-435) | | | |
| G1 | RPTTAGAAPLTAVAP | G1(101-115) | HLA-DQA10501-DQB10301 | 13.47 | 0.33 |
| | | | HLA-DQA10102-DQB10602 | 50.14 | 0.08 |
| G1 | RRRPTTAGAAPLTAV | G1(99-113) | HLA-DQA10501-DQB10301 | 15.09 | 0.55 |
| G1,G2,G4 | WRSVETSGVAEEEAT | G1, G2(258-272) | HLA-DQA10301-DQB10302 | 221.98 | 0.06 |
| | | G4(270-284) | | | |
| G1 | AVLAPHSVLALLEDT | G1(599-613) | HLA-DQA10301-DQB10302 | 524.12 | 0.96 |
| G1,G2 | ASNYAQYRVARATIR | G1(179-193) | HLA-DQA10401-DQB10402 | 31.56 | 0.01 |
| | | G2(179-193) | | | |
| G1,G2,G3,G4 | PAPSRPFSVLRANDV | G1(456-470) | HLA-DQA10401-DQB10402 | 54.26 | 0.45 |
| | | G2(455-469) | | | |
| | | G3(456-470) | | | |
| | | G4(468-482) | | | |
| G1,G2,G3,G4 | RGKLSFWEAGTTKAG | G1(542-556) | HLA-DQA10401-DQB10402 | 112.61 | 0.79 |
| | | G2(541-555) | | | |
| | | G3(542-556) | | | |
| | | G4(554-568) | | | |
| G1,G2,G3 | PDVDSRGAILRRQYN | G1(123-137) | HLA-DQA10102-DQB10602 | 36.21 | 0.07 |
| | | G2(123-137) | | | |
| | | G3(123-137) | | | |

| | | | | | |
|---|---|---|---|---|---|
| G1,G2,G3,G4 | DGTNTHIMATEASNY | G1(168-182) | HLA-DQA10102-DQB10602 | 135.79 | 0.77 |
| | | G2(168-182) | | | |
| | | G3(168-182) | | | |
| | | G4(180-194) | | | |
| G2 | WSKVTLDGRPLPTVE | G2(515-529) | DRB1_0301 | 40.71 | 0.4 |
| G2 | TNPFAPDVAAASGSG | G2(59-73) | DRB1_0401 | 72.08 | 0.01 |
| | | | DRB1_0405 | 839.09 | 0.94 |
| | | | DRB3_0101 | 203.07 | 0.17 |
| | | | DRB3_0202 | 263.83 | 0.09 |
| | | | HLA-DPA10201-DPB11401 | 5322.54 | 0.62 |
| | | | HLA-DQA10301-DQB10302 | 3251.16 | 0.57 |
| | | | HLA-DQA10401-DQB10402 | 845.21 | 0.51 |
| G2 | GPVYISDSVTLVNVA | G2(489-503) | DRB1_0401 | 36.02 | 0.86 |
| | | | DRB3_0101 | 8.37 | 0.03 |
| | | | DRB3_0202 | 65.69 | 0.44 |
| | | | HLA-DQA10501-DQB10201 | 659.57 | 0.98 |
| G2,G3,G4 | AGYPYNYNTTASDQI | G2(554-568) | DRB1_0405 | 181.93 | 0.25 |
| | | G3(555-569) | DRB3_0202 | 79.51 | 0.11 |
| | | G4(567-581) | | | |
| G2 | RSALALLEDTFDYPG | G2(603-617) | DRB1_0405 | 156.89 | 0.81 |
| G2 | AAALTAVAPAHDTSP | G2(107-121) | DRB1_0405 | 391.36 | 0.88 |
| | | | HLA-DQA10301-DQB10302 | 1278.79 | 0.37 |
| G2 | AGPVAISAAAVLAPR | G2(589-603) | DRB1_0701 | 49.56 | 0.25 |
| | | | DRB1_0901 | 52.73 | 0.1 |

| | | | | | |
|---|---|---|---|---|---|
| G2,G3,G4 | PYNYNTTASDQILIE | G2(557-571) | DRB1_0701 | 149.93 | 0.46 |
| | | G3(558-572) | HLA-DQA10501-DQB10201 | 282.54 | 0.23 |
| | | G4(558-572) | | | |
| G2 | STGPVYISDSVTLVN | G2(487-501) | DRB1_0701 | 44.14 | 0.84 |
| G2 | VSRYSSTARHSARGA | G2(320-334) | DRB1_0802 | 325.07 | 0.38 |
| | | | DRB1_1101 | 61.38 | 0.24 |
| | | | DRB1_1302 | 1823.27 | 0.65 |
| G2,G3 | QILIENAAGHRVAIS | G2(567-581) | DRB1_0901 | 43.52 | 0.68 |
| | | G3(568-582) | | | |
| G2 | QSTVAELQRLKVKVG | G2(640-654) | DRB1_1201 | 298.88 | 0.64 |
| G2 | RVAISTYTTRLGAGP | G2(577-591) | DRB1_1501 | 57.15 | 0.17 |
| | | | HLA-DQA10401-DQB10402 | 71.53 | 0.05 |
| | | | HLA-DQA10101-DQB10501 | 4236.23 | 0.58 |
| G2 | SGTNLVLYAAPLNPP | G2(149-163) | DRB1_1501 | 63.53 | 0.43 |
| G2 | NTRVSRYSSTARHSA | G2(317-331) | DRB1_1501 | 145.89 | 0.91 |
| G2,G3 | DSRVVIQDYDNQHEQ | G2(434-448) | DRB4_0101 | 557.7 | 0.24 |
| | | G3(435-449) | | | |
| G2,G4 | YTSVENAQQDKGVAI | G2(412-426) | DRB4_0101 | 1461.44 | 0.7 |
| | | G4(425-439 | | | |
| G2 | RVSRYSSTARHSARG | G2(319-333) | HLA-DPA10201-DPB11401 | 473.85 | 0.09 |
| | | | HLA-DQA10401-DQB10402 | 116.11 | 0.7 |
| G2 | EVGRGIALTLLNLAD | G2(362-376) | HLA-DPA10201-DPB11401 | 316.58 | 0.55 |
| G2 | ASRRRPATAGAAALT | G2(97-111) | HLA-DPA10201-DPB11401 | 1255.77 | 0.71 |
| G2 | YTTRLGAGPVAISAA | G2(583-597) | HLA-DPA10201-DPB11401 | 390.2 | 0.79 |

| | | | | | |
|---|---|---|---|---|---|
| G2 | RRPATAGAAALTAVA | G2(100-114) | HLA-DQA10501-DQB10301 | 8.42 | 0.03 |
| G2 | RPATAGAAALTAVAP | G2(101-115) | HLA-DQA10501-DQB10301 | 8.44 | 0.05 |
| | | | HLA-DQA10102-DQB10602 | 23.59 | 0.02 |
| G2 | GPVAISAAAVLAPRS | G2(590-604) | HLA-DQA10501-DQB10301 | 21.09 | 0.58 |
| | | | HLA-DQA10102-DQB10602 | 35.93 | 0.74 |
| G2 | VLAPRSALALLEDTF | G2(599-613) | HLA-DQA10301-DQB10302 | 502.02 | 0.92 |
| G2 | AGAAALTAVAPAHDT | G2(105-119) | HLA-DQA10102-DQB10602 | 110.32 | 0.49 |
| G2 | PVAISAAAVLAPRSA | G2(591-605) | HLA-DQA10102-DQB10602 | 29.73 | 0.8 |
| G2 | ATAGAAALTAVAPAH | G2(103-117) | HLA-DQA10102-DQB10602 | 31.36 | 0.88 |
| G3 | NQGWRSVETTGVAEE | G3(255-269) | DRB1_0101 | 92.46 | 0.94 |
| | | | DRB1_0701 | 159.99 | 0.23 |
| | | | DRB1_0901 | 299.18 | 0.37 |
| | | | HLA-DQA10501-DQB10201 | 539.6 | 0.65 |
| | | | HLA-DQA10301-DQB10302 | 499.23 | 0.72 |
| | | | HLA-DQA10401-DQB10402 | 259.52 | 0.64 |
| G3,G4 | WSKVTLDGRPLTTIQ | G3(516-530) | DRB1_0301 | 20.74 | 0.25 |
| | | G4(528-542) | | | |
| G3,G4 | TNPFAADVVSQPGAG | G3(59-73) | DRB1_0401 | 148.83 | 0.56 |
| | | G3(59-73) | DRB3_0101 | 188 | 0.85 |
| G3,G4 | NPMYVSDTVTLVNVA | G3(490-504) | DRB1_0401 | 42.14 | 0.82 |
| | | G4(490-504) | DRB3_0101 | 8.13 | 0.02 |
| | | | DRB3_0202 | 67.74 | 0.36 |
| | | | HLA-DQA10501-DQB10201 | 598.03 | 0.64 |
| G3 | HSALAVLEDTIDYPA | G3(604-618) | DRB1_0405 | 296.98 | 0.4 |

| | | | | | |
|---|---|---|---|---|---|
| G3 | AAPLTAVSPAPDTAP | G3(107-121) | DRB1_0405 | 370.32 | 0.52 |
| | | G4(107-121) | HLA-DQA10301-DQB10302 | 945.26 | 0.03 |
| G3 | MKDLHFAGTNGVGEV | G3(350-364) | DRB1_0701 | 105.33 | 0.98 |
| | | | DRB1_0901 | 83.43 | 0.23 |
| G3 | VSRYTSTARHRLRRG | G3(320-334) | DRB1_0802 | 265.58 | 0.68 |
| | | | DRB1_1101 | 40.16 | 0.53 |
| | | | DRB1_1302 | 390.16 | 0.1 |
| | | | HLA-DPA10201-DPB10501 | 1475.4 | 0.27 |
| G3 | QSTIAELQRLKMKVG | G3(641-655) | DRB1_1101 | 49.61 | 0.8 |
| | | | DRB1_1201 | 209.59 | 0.52 |
| G3,G4 | SGTNLVLYAAPLNPL | G3(149-163) | DRB1_1501 | 34.88 | 0.83 |
| G3 | TNTRVSRYTSTARHR | G3(316-330) | DRB1_1501 | 128.62 | 0.96 |
| G3 | YTSVENAQQDKGITI | G3(413-427) | DRB4_0101 | 1912.19 | 0.92 |
| G3,G4 | YAQYRVVRATIRYRP | G3(182-196) | DRB5_0101 | 5.49 | 0.03 |
| | | G4(194-208) | HLA-DPA10201-DPB10501 | 347.76 | 0.29 |
| G3,G4 | VGRGIALTLFNLADT | G3(364-378) | HLA-DPA10201-DPB10101 | 102.19 | 0.45 |
| | | G4(376-390) | HLA-DPA10103-DPB10201 | 37.88 | 0.77 |
| | | | HLA-DPA10103-DPB10401 | 32.45 | 0.28 |
| | | | HLA-DPA10301-DPB10402 | 65.37 | 0.54 |
| G3 | AAPRRRSAPAGAAPL | G3(96-110) | HLA-DPA10201-DPB11401 | 872.73 | 0.1 |
| G3 | SAAPRRRSAPAGAAP | G3(95-109) | HLA-DPA10201-DPB11401 | 1482.07 | 0.13 |
| G3 | WRSVETTGVAEEEAT | G3(258-272) | HLA-DQA10501-DQB10201 | 281.99 | 0.65 |
| | | | HLA-DQA10301-DQB10302 | 217.97 | 0.04 |

| | | | | | |
|---|---|---|---|---|---|
| G3 | RSVETTGVAEEEATS | G3(259-273) | HLA-DQA10501-DQB10201 | 358.21 | 0.83 |
| G3 | RSAPAGAAPLTAVSP | G3(101-115) | HLA-DQA10501-DQB10301 | 12.68 | 0.12 |
| G3 | GVLAPHSALAVLEDT | G3(599-613) | HLA-DQA10301-DQB10302 | 425.53 | 0.48 |
| G3 | SVETTGVAEEEATSG | G3(260-274) | HLA-DQA10301-DQB10302 | 348.55 | 0.94 |
| G3,G4 | ASNYAQYRVVRATIR | G3(179-193) | HLA-DQA10401-DQB10402 | 34.15 | 0.05 |
| | | G4(191-205) | | | |
| G4 | SELVTPSERLHYRNQ | G4(254-268) | DRB1_0301 | 206.92 | 0.78 |
| | | | DRB1_1302 | 862.44 | 1 |
| G4 | TNPFASDIPAAAGTG | G4(71-85) | DRB1_0401 | 43.05 | 0.04 |
| | | | DRB3_0101 | 90.99 | 0.21 |
| | | | DRB3_0202 | 204.58 | 0.19 |
| | | | HLA-DPA10201-DPB11401 | 3443.16 | 0.63 |
| | | | HLA-DQA10501-DQB10201 | 1259.74 | 0.42 |
| | | | HLA-DQA10301-DQB10302 | 2031.08 | 0.34 |
| G4 | TVTFVNVATGAQGVS | G4(509-523) | DRB1_0401 | 90.47 | 0.29 |
| | | | DRB1_0405 | 146.19 | 0.69 |
| | | | DRB1_0802 | 81.95 | 0.32 |
| | | | DRB1_1101 | 136.34 | 0.84 |
| G4 | VQPGIASELVTPSER | G4(248-262) | DRB1_0401 | 191.55 | 0.77 |
| | | | DRB4_0101 | 256.55 | 0.33 |
| G4 | HSALAALEDTADYPA | G4(616-630) | DRB1_0405 | 371.53 | 0.35 |
| G4 | ASPLTAVAPAPDTAP | G4(119-133) | DRB1_0405 | 457.41 | 0.66 |
| | | | HLA-DQA10301-DQB10302 | 878.02 | 0.06 |
| G4 | MKDLHFTGTNGVGEV | G4(362-376) | DRB1_0701 | 44.3 | 0.17 |

| | | | | | | |
|---|---|---|---|---|---|---|
| | | | | DRB1_0901 | 145.95 | 0.75 |
| | G4 | LRRQYNLSTSPLTST | G4(144-158) | DRB1_0901 | 17.83 | 0.75 |
| | G4 | VSRYSSSARHKLRRG | G4(332-346) | DRB1_1302 | 548.23 | 0.33 |
| | G4 | ELTVKLYTSVENAQQ | G4(419-433) | DRB1_1501 | 69.86 | 0.37 |
| | G4 | RVCISTYTTNLGSGP | G4(590-604) | DRB1_1501 | 109.62 | 0.39 |
| | G4 | TGTNFVLYAAPLSPL | G4(161-175) | DRB1_1501 | 24.88 | 0.95 |
| | G4 | NPMYVSDTVTFVNVA | G4(502-516) | DRB3_0101 | 9.74 | 0.07 |
| | | | | DRB3_0202 | 157.44 | 0.83 |
| | G4 | RRQYNLSTSPLTSTI | G4(145-159) | DRB3_0202 | 13.21 | 0.65 |
| | G4 | RQPIRPLGSAWRDQS | G4(89-103) | DRB5_0101 | 39.9 | 0.52 |
| | G4 | NGELTVKLYTSVENA | G4(417-431) | HLA-DPA10103-DPB10201 | 203.5 | 0.23 |
| | G4 | LTVKLYTSVENAQQD | G4(420-434) | HLA-DPA10201-DPB11401 | 910.11 | 0.43 |
| | G4 | ARPRQPIRPLGSAWR | G4(86-100) | HLA-DPA10201-DPB11401 | 1165.05 | 0.94 |
| | G4 | ASTRRRPAPAGASPL | G4(108-122) | HLA-DPA10201-DPB11401 | 3017.8 | 0.98 |
| | G4 | RPAPAGASPLTAVAP | G4(113-127) | HLA-DQA10501-DQB10301 | 14.44 | 0.17 |
| | G4 | VLAPHSALAALEDTA | G4(612-626) | HLA-DQA10301-DQB10302 | 422.53 | 0.37 |
| | G4 | PDADSRGAILRRQYN | G4(135-149) | HLA-DQA10102-DQB10602 | 42.58 | 0.07 |
| | G4 | SDTVTFVNVATGAQG | G4(507-521) | HLA-DQA10102-DQB10602 | 362.35 | 0.99 |
| ORF3 | G1,G2 | HRPVSRLAAVVGGAA | G3(34-42) | DRB1_0101 | 19.65 | 0.8 |
| | | | G4(34-42) | | | |
| | G1 | QSPIFIQPTPSPPMS | G1(66-74) | DRB1_0401 | 194.87 | 0.94 |
| | | | | DRB4_0101 | 323.14 | 0.82 |
| | G1 | SPIFIQPTPSPPMSP | G1(67-75) | DRB1_0701 | 136.3 | 0.99 |
| | G1,G2 | PVSRLAAVVGGAAAV | G1(36-44) | HLA-DPA10201-DPB11401 | 488.05 | 0.62 |

| | | | | | |
|---|---|---|---|---|---|
| | | G2(36-74) | | | |
| G1,G2,G3 | AAVVGGAAAVPAVVS | G1(41-49) | HLA-DQA10501-DQB10301 | 6.81 | 0.02 |
| | | G2(41-49) | HLA-DQA10102-DQB10602 | 37.15 | 0.53 |
| | | G3(40-48) | | | |
| G1,G2 | VSGVTGLILSPSQSP | G1(54-62) | HLA-DQA10102-DQB10602 | 83 | 0.95 |
| | | G2(54-62) | | | |
| G2 | DLAFANQPGHLAPLG | G2(87-95) | DRB1_0101 | 15.98 | 0.32 |
| G2 | SQSPIFIQPTPLPQT | G2(65-73) | DRB4_0101 | 191.37 | 0.82 |
| G3 | GLELALDSRPAPLAP | G3(84-92) | DRB1_0301 | 41.51 | 0.5 |
| G3 | PSPIFIQPTPSPPMS | G3(65-73) | DRB1_0401 | 222.42 | 0.91 |
| | | | DRB4_0101 | 368.72 | 0.76 |
| G3,G4 | PLPPVVDLPQLGLRR | G3(108-116) | DRB1_1201 | 369.7 | 0.29 |
| | | G4(98-106) | | | |
| G3 | PASRLAAVVGGAAAV | G3(35-43) | HLA-DPA10201-DPB11401 | 591.49 | 0.57 |
| G3,G4 | VSGVTGLILSPSPSP | G3(53-61) | HLA-DQA10102-DQB10602 | 88.52 | 0.82 |
| | | G4(43-51) | | | |
| G4 | PIFIQPTPSHLTFQP | G4(57-65) | DRB1_0701 | 45.35 | 0.76 |
| G4 | SPSPIFIQPTPSHLT | G4(54-62) | DRB4_0101 | 88.75 | 0.43 |

**Table S12: MHC-II restricted HTL ORF2 and ORF3 Genotypes 1-4 all Predicted Epitopes with their Immunogenic Data**

| Proteins | Genotypes | Epitopes | Conservancy (%) | Antigenicity Score | Allergenicity | Toxicity |
|---|---|---|---|---|---|---|
| ORF2 | G1,G2,G3,G4 | TIRYRPLVPNAVGGY | 100 | 0.9212 | Non-Allergen | Non-Toxin |

| | | | | | |
|---|---|---|---|---|---|
| G1,G2,G3,G4 | PSRPFSVLRANDVLW | 100 | 0.4377 | Non-Allergen | Non-Toxin |
| G1,G3,G4 | ELEFRNLTPGNTNTR | 75 | 2.0144 | Allergen | Non-Toxin |
| G1 | WTKVTLDGRPLSTIQ | 25 | 0.9346 | Allergen | Non-Toxin |
| G1,G2,G3,G4 | SELVIPSERLHYRNQ | 100 | 0.9289 | Non-Allergen | Non-Toxin |
| G1 | TNPFAPDVTAAAGAG | 25 | 0.5008 | Allergen | Non-Toxin |
| G1,G2,G3,G4 | VKLYTSVENAQQDKG | 100 | 0.0303 | Non-Allergen | Non-Toxin |
| G1 | KDLYFTSTNGVGEIG | 25 | 0.9674 | Allergen | Non-Toxin |
| G1,G2,G3,G4 | THIMATEASNYAQYR | 100 | 0.5326 | Non-Allergen | Non-Toxin |
| G1 | GPVYVSDSVTLVNVA | 50 | 0.6650 | Allergen | Non-Toxin |
| G1,G2,G3 | VQPGIASELVIPSER | 100 | 0.7652 | Non-Allergen | Non-Toxin |
| G1,G2,G3 | NQGWRSVETSGVAEE | 100 | 0.6305 | Non-Allergen | Non-Toxin |
| G1,G2,G3,G4 | KLSFWEAGTTKAGYP | 100 | 0.6296 | Non-Allergen | Non-Toxin |
| G1 | AGYPYNYNTTASDQL | 100 | 0.5583 | Non-Allergen | Non-Toxin |
| G1 | AAPLTAVAPAHDTPP | 25 | 0.6689 | Non-Allergen | Non-Toxin |
| G1 | FMKDLYFTSTNGVGE | 25 | 0.3376 | Allergen | Non-Toxin |
| G1,G2,G3,G4 | ATIRYRPLVPNAVGG | 100 | 1.0729 | Non-Allergen | Non-Toxin |
| G1,G2,G3,G4 | TAELTTTAATRFMKD | 100 | 0.1053 | Non-Allergen | Non-Toxin |
| G1 | PYNYNTTASDQLLVE | 25 | 0.4476 | Non-Allergen | Non-Toxin |
| G1,G2,G3,G4 | GQLFYSRPVVSANGE | 100 | -0.0300 | Allergen | Non-Toxin |
| G1,G2,G3 | LRRQYNLSTSPLTSS | 100 | 0.7978 | Allergen | Non-Toxin |
| G1,G2,G3,G4 | TNTPYTGALGLLDFA | 100 | 0.9883 | Non-Allergen | Non-Toxin |
| G1 | VSRYSSTARHRLRRG | 50 | 0.0335 | Non-Allergen | Non-Toxin |
| G1,G2,G3,G4 | STDVRILVQPGIASE | 100 | 0.6123 | Non-Allergen | Non-Toxin |
| G1 | SISAVAVLAPHSVLA | 25 | 0.5599 | Non-Allergen | Non-Toxin |

| | | | | | |
|---|---|---|---|---|---|
| G1,G2,G3,G4 | NTHIMATEASNYAQY | 100 | 0.5436 | Non-Allergen | Non-Toxin |
| G1 | QSTVAELQRLKMKVG | 100 | 0.6417 | Non-Allergen | Non-Toxin |
| G1,G2 | YAQYRVARATIRYRP | 100 | 0.6956 | Allergen | Non-Toxin |
| G1,G2,G3 | EPTVKLYTSVENAQQ | 100 | 0.1225 | Allergen | Non-Toxin |
| G1 | TGTNLVLYAAPLSPL | 50 | 0.5491 | Allergen | Non-Toxin |
| G1,,G2,G3,G4 | GSPVNSYTNTPYTGA | 100 | -0.0049 | Non-Allergen | Non-Toxin |
| G1,G3 | RVAISTYTTSLGAGP | 75 | 0.4778 | Allergen | Non-Toxin |
| G1,G2,G3,G4 | RVVIQDYDNQHEQDR | 100 | 0.4067 | Allergen | Non-Toxin |
| G1,G2,G3 | RRQYNLSTSPLTSSV | 75 | 0.8267 | Allergen | Non-Toxin |
| G1,G4 | ESRVVIQDYDNQHEQ | 100 | 0.6731 | Allergen | Non-Toxin |
| G1 | YTSVENAQQDKGIAI | 100 | 0.7845 | Allergen | Non-Toxin |
| G1,G2,G3,G4 | DVRILVQPGIASELV | 100 | 0.5286 | Non-Allergen | Non-Toxin |
| G1 | IGRGIALTLFNLADT | 75 | 0.8743 | Non-Allergen | Non-Toxin |
| G1,G2,G3,G4 | RATIRYRPLVPNAVG | 100 | 1.0308 | Allergen | Non-Toxin |
| G1,G2,G3 | PTVKLYTSVENAQQD | 100 | 0.1126 | Allergen | Non-Toxin |
| G1 | ASRRRPTTAGAAPLT | 25 | 0.9135 | Non-Allergen | Non-Toxin |
| G1 | PRVRQPARPLGSAWR | 25 | 0.0241 | Non-Allergen | Non-Toxin |
| G1 | PHSVLALLEDTMDYP | 25 | 0.1105 | Allergen | Non-Toxin |
| G1,G2,G3,G4 | GGGFWGDRVDSQPFA | 100 | 0.4214 | Non-Allergen | Non-Toxin |
| G1,G2,G3,G4 | TVKLYTSVENAQQDK | 100 | 0.0709 | Allergen | Non-Toxin |
| G1 | RPTTAGAAPLTAVAP | 25 | 0.9424 | Non-Allergen | Non-Toxin |
| G1 | RRRPTTAGAAPLTAV | 25 | 1.0081 | Non-Allergen | Non-Toxin |
| G1,G2,G4 | WRSVETSGVAEEEAT | 100 | 0.6242 | Allergen | Non-Toxin |
| G1 | AVLAPHSVLALLEDT | 25 | 0.3269 | Allergen | Non-Toxin |

| | | | | | |
|---|---|---|---|---|---|
| G1,G2 | ASNYAQYRVARATIR | 100 | 0.0424 | Non-Allergen | Non-Toxin |
| G1,G2,G3,G4 | PAPSRPFSVLRANDV | 100 | 0.3122 | Non-Allergen | Non-Toxin |
| G1,G2,G3,G4 | RGKLSFWEAGTTKAG | 100 | 0.6843 | Allergen | Non-Toxin |
| G1,G2,G3 | PDVDSRGAILRRQYN | 100 | 0.5732 | Non-Allergen | Non-Toxin |
| G1,G2,G3,G4 | DGTNTHIMATEASNY | 100 | 0.4970 | Non-Allergen | Non-Toxin |
| G2 | WSKVTLDGRPLPTVE | 25 | 1.0126 | Allergen | Non-Toxin |
| G2 | TNPFAPDVAAASGSG | 25 | 0.2389 | Allergen | Non-Toxin |
| G2 | GPVYISDSVTLVNVA | 50 | 0.7229 | Allergen | Non-Toxin |
| G2,G3,G4 | AGYPYNYNTTASDQI | 100 | 0.5506 | Non-Allergen | Non-Toxin |
| G2 | RSALALLEDTFDYPG | 25 | 0.0529 | Non-Allergen | Non-Toxin |
| G2 | AAALTAVAPAHDTSP | 25 | 0.7359 | Allergen | Non-Toxin |
| G2 | AGPVAISAAAVLAPR | 25 | 0.9766 | Non-Allergen | Non-Toxin |
| G2,G3,G4 | PYNYNTTASDQILIE | 75 | 0.4623 | Non-Allergen | Non-Toxin |
| G2 | STGPVYISDSVTLVN | 50 | 0.7052 | Allergen | Non-Toxin |
| G2 | VSRYSSTARHSARGA | 25 | 0.6444 | Non-Allergen | Non-Toxin |
| G2,G3 | QILIENAAGHRVAIS | 75 | -0.1754 | Non-Allergen | Non-Toxin |
| G2 | QSTVAELQRLKVKVG | 50 | 0.6462 | Non-Allergen | Non-Toxin |
| G2 | RVAISTYTTRLGAGP | 75 | 0.6866 | Non-Allergen | Non-Toxin |
| G2 | SGTNLVLYAAPLNPP | 50 | 0.2131 | Non-Allergen | Non-Toxin |
| G2 | NTRVSRYSSTARHSA | 25 | 0.4437 | Non-Allergen | Non-Toxin |
| G2,G3 | DSRVVIQDYDNQHEQ | 100 | 0.6870 | Allergen | Non-Toxin |
| G2,G4 | YTSVENAQQDKGVAI | 75 | 0.7250 | Allergen | Non-Toxin |
| G2 | RVSRYSSTARHSARG | 25 | 0.6849 | Non-Allergen | Non-Toxin |
| G2 | EVGRGIALTLLNLAD | 75 | 1.0154 | Allergen | Non-Toxin |

| | | | | | |
|---|---|---|---|---|---|
| G2 | ASRRRPATAGAAALT | 25 | 0.9130 | Non-Allergen | Non-Toxin |
| G2 | YTTRLGAGPVAISAA | 25 | 1.1075 | Non-Allergen | Non-Toxin |
| G2 | RRPATAGAAALTAVA | 25 | 0.8257 | Non-Allergen | Non-Toxin |
| G2 | RPATAGAAALTAVAP | 25 | 0.9089 | Non-Allergen | Non-Toxin |
| G2 | GPVAISAAAVLAPRS | 25 | 0.9761 | Non-Allergen | Non-Toxin |
| G2 | VLAPRSALALLEDTF | 25 | 0.2944 | Non-Allergen | Non-Toxin |
| G2 | AGAAALTAVAPAHDT | 50 | 0.7118 | Non-Allergen | Non-Toxin |
| G2 | PVAISAAAVLAPRSA | 25 | 0.9458 | Non-Allergen | Non-Toxin |
| G2 | ATAGAAALTAVAPAH | 25 | 0.8442 | Non-Allergen | Non-Toxin |
| G4 | NQGWRSVETTGVAEE | 100 | 0.7406 | Non-Allergen | Non-Toxin |
| G3,G4 | WSKVTLDGRPLTTIQ | 50 | 0.8698 | Allergen | Non-Toxin |
| G3,G4 | TNPFAADVVSQPGAG | 25 | -0.0535 | Non-Allergen | Non-Toxin |
| G3,G4 | NPMYVSDTVTLVNVA | 50 | 0.9096 | Allergen | Non-Toxin |
| G3 | HSALAVLEDTIDYPA | 25 | 0.0691 | Allergen | Non-Toxin |
| G3 | AAPLTAVSPAPDTAP | 25 | 0.7020 | Non-Allergen | Non-Toxin |
| G3 | MKDLHFAGTNGVGEV | 50 | 1.0708 | Allergen | Non-Toxin |
| G3 | VSRYTSTARHRLRRG | 50 | 0.0480 | Non-Allergen | Non-Toxin |
| G3 | QSTIAELQRLKMKVG | 50 | 0.6401 | Non-Allergen | Non-Toxin |
| G3,G4 | SGTNLVLYAAPLNPL | 50 | 0.3556 | Non-Allergen | Non-Toxin |
| G3 | TNTRVSRYTSTARHR | 50 | 0.6223 | Non-Allergen | Non-Toxin |
| G3 | YTSVENAQQDKGITI | 50 | 0.7310 | Allergen | Non-Toxin |
| G3,G4 | YAQYRVVRATIRYRP | 100 | 0.7623 | Non-Allergen | Non-Toxin |
| G3,G4 | VGRGIALTLFNLADT | 100 | 0.9393 | Allergen | Non-Toxin |
| G3 | AAPRRRSAPAGAAPL | 25 | 1.2023 | Non-Allergen | Non-Toxin |

| | | | | | |
|---|---|---|---|---|---|
| G3 | SAAPRRRSAPAGAAP | 25 | 1.2664 | Non-Allergen | Non-Toxin |
| G3 | WRSVETTGVAEEEAT | 100 | 0.7343 | Allergen | Non-Toxin |
| G3 | RSVETTGVAEEEATS | 100 | 0.7040 | Non-Allergen | Non-Toxin |
| G3 | RSAPAGAAPLTAVSP | 25 | 0.9236 | Allergen | Non-Toxin |
| G3 | GVLAPHSALAVLEDT | 50 | 0.4508 | Allergen | Non-Toxin |
| G3 | SVETTGVAEEEATSG | 100 | 0.7938 | Allergen | Non-Toxin |
| G3,G4 | ASNYAQYRVVRATIR | 100 | 0.1091 | Allergen | Non-Toxin |
| G4 | SELVTPSERLHYRN<br>Q | 100 | 0.8745 | Non-Allergen | Non-Toxin |
| G4 | TNPFASDIPAAAGT<br>G | 25 | 0.2069 | Allergen | Non-Toxin |
| G4 | TVTFVNVATGAQGVS | 25 | 0.9982 | Allergen | Non-Toxin |
| G4 | VQPGIASELVTPSER | 100 | 0.7684 | Non-Allergen | Non-Toxin |
| G4 | HSALAALEDTADYPA | 25 | 04077 | Allergen | Non-Toxin |
| G4 | ASPLTAVAPAPDTAP | 25 | 0.5418 | Non-Allergen | Non-Toxin |
| G4 | MKDLHFTGTNGVGEV | 75 | 1.1589 | Allergen | Non-Toxin |
| G4 | LRRQYNLSTSPLTST | 100 | 0.8803 | Non-Allergen | Non-Toxin |
| G4 | VSRYSSSARHKLRRG | 25 | -0.0922 | Non-Allergen | Non-Toxin |
| G4 | ELTVKLYTSVENAQQ | 100 | 0.3752 | Non-Allergen | Non-Toxin |
| G4 | RVCISTYTTNLGSGP | 25 | 0.3336 | Non-Allergen | Non-Toxin |
| G4 | TGTNFVLYAAPLSPL | 50 | 0.6365 | Non-Allergen | Non-Toxin |
| G4 | NPMYVSDTVTFVNVA | 50 | 0.8951 | Allergen | Non-Toxin |
| G4 | RRQYNLSTSPLTSTI | 25 | 0.8461 | Non-Allergen | Non-Toxin |
| G4 | RQPIRPLGSAWRDQS | 50 | 0.2774 | Allergen | Non-Toxin |

| | | | | | | |
|---|---|---|---|---|---|---|
| | G4 | NGELTVKLYTSVENA | 100 | 0.4395 | Non-Allergen | Non-Toxin |
| | G4 | LTVKLYTSVENAQQD | 100 | 0.3520 | Non-Allergen | Non-Toxin |
| | G4 | ARPRQPIRPLGSAWR | 25 | 0.1905 | Allergen | Non-Toxin |
| | G4 | ASTRRRPAPAGASPL | 25 | 1.2777 | Non-Allergen | Non-Toxin |
| | G4 | RPAPAGASPLTAVAP | 25 | 0.9521 | Non-Allergen | Non-Toxin |
| | G4 | VLAPHSALAALEDTA | 25 | 0.4291 | Allergen | Non-Toxin |
| | G4 | PDADSRGAILRRQYN | 100 | 0.4555 | Non-Allergen | Non-Toxin |
| | G4 | SDTVTFVNVATGAQG | 25 | 0.6361 | Non-Allergen | Non-Toxin |
| | G1,G2 | HRPVSRLAAVVGGAA | 75 | 0.2125 | Non-Allergenic | Non-Toxin |
| | G1 | QSPIFIQPTPSPPMS | 50 | 0.5778 | Non-Allergenic | Non-Toxin |
| | G1 | SPIFIQPTPSPPMSP | 50 | 0.6821 | Non-Allergenic | Non-Toxin |
| | G1,G2 | PVSRLAAVVGGAAAV | 75 | 0.3745 | Non-Allergenic | Non-Toxin |
| | G1,G2,G3 | AAVVGGAAAVPAVVS | 75 | 0.5819 | Non-Allergenic | Non-Toxin |
| | G1,G2 | VSGVTGLILSPSQSP | 100 | 0.3312 | Allergenic | Non-Toxin |
| | G2 | DLAFANQPGHLAPLG | 25 | 1.3020 | Non-Allergenic | Non-Toxin |
| ORF3 | G2 | SQSPIFIQPTPLPQT | 50 | 0.9048 | Non-Allergenic | Non-Toxin |
| | G3 | GLELALDSRPAPLAP | 25 | 1.4636 | Non-Allergenic | Non-Toxin |
| | G3 | PSPIFIQPTPSPPMS | 75 | 0.2125 | Non-Allergenic | Non-Toxin |
| | G3,G4 | PLPPVVDLPQLGLRR | 50 | 0.5778 | Non-Allergenic | Non-Toxin |
| | G3 | PASRLAAVVGGAAAV | 50 | 0.6821 | Non-Allergenic | Non-Toxin |
| | G3,G4 | VSGVTGLILSPSPSP | 75 | 0.3745 | Non-Allergenic | Non-Toxin |
| | G4 | PIFIQPTPSHLTFQP | 75 | 0.5819 | Non-Allergenic | Non-Toxin |
| | G4 | SPSPIFIQPTPSHLT | 100 | 0.3312 | Allergenic | Non-Toxin |

**Table-S13: MHC-I restricted CTL (ORF2 & ORF3) HLA-Epitope Docking Affinities**

| Sr. # | Proteins | Genotypes | Epitopes | MHC-I Alleles | Binding Affinity (kcal/mol) |
| --- | --- | --- | --- | --- | --- |
| 1. | ORF2 | G1,G2,G3,G4 | SSAGGQLFY | HLA-A*01:01 | -8.4 |
| | | | | HLA-A*11:01 | -6.0 |
| | | | | HLA-B*58:01 | -8.0 |
| 2. | | G1,G2,G3,G4 | GLLDFALEL | HLA-A*02:01 | -9.5 |
| | | | | HLA-A*02:03 | -8.6 |
| | | | | HLA-A*02:06 | -8.0 |
| 3. | | G1,G2,G3 | SANGEPTVK | HLA-A*11:01 | -6.5 |
| 4. | | G1,G2,G3,G4 | RYRPLVPNA | HLA-A*30:01 | -8.8 |
| 5. | | G1,G2,G3,G4 | TKAGYPYNY | HLA-A*01:01 | -9.3 |
| 6. | | G1,G2,G3,G4 | GTTKAGYPY | HLA-A*01:01 | -8.6 |
| 7. | | G1,G2,G3,G4 | RLHYRNQGW | HLA-A*01:01 | -9.3 |
| 8. | | G1,G2,G3,G4 | NSITSTDVR | HLA-A*68:01 | -6.9 |
| 9. | | G1,G2,G3,G4 | EATSGLVML | HLA-A*68:02 | -7.4 |
| 10. | | G1,G2,G3 | NVATGAQAV | HLA-A*68:02 | -7.9 |
| 11. | | G1,G2,G3,G4 | GTAELTTTA | HLA-A*68:02 | -7.9 |

| | | | | | |
|---|---|---|---|---|---|
| 12. | | G1,G2,G3,G4 | TPYTGALGL | HLA-B*07:02 | -9.0 |
| | | | | HLA-B*35:01 | -8.9 |
| | | | | HLA-B*51:01 | -8.5 |
| | | | | HLA-B*53:01 | -8.9 |
| 13. | | G1,G2,G3,G4 | AILRRQYNL | HLA-B*08:01 | -8.5 |
| 14. | | G1,G2,G3,G4 | IMATEASNY | HLA-B*15:01 | -8.0 |
| | | | | HLA-A*01:01 | -7.7 |
| 15. | | G1,G2,G3,G4 | TEASNYAQY | HLA-B*44:02 | -9.3 |
| | | | | HLA-B*44:03 | -6.0 |
| 16. | | G1,G2,G3,G4 | LTTTAATRF | HLA-B*58:01 | -8.1 |
| 17. | | G2,G3,G4 | SLDWSKVTL | HLA-A*02:01 | -9.7 |
| | | | | HLA-A*02:06 | -8.3 |
| 18. | | G1,G3,G4 | LTPGNTNTR | HLA-A*68:01 | -8.0 |
| 19. | ORF3 | G1,G2,G3 | AVPAVVSGV | HLA-A*02:03 | -9.0 |
| | | | | HLA-A*02:06 | -7.9 |
| | | | | HLA-A*68:02 | -7.8 |
| 20. | | G1,G2,G3 | AVVGGAAAV | HLA-A*02:03 | -8.5 |
| | | | | HLA-A*02:06 | -8.1 |
| | | | | HLA-A*68:02 | -7.6 |
| 21. | | G1,G2,G3,G4 | AVVSGVTGL | HLA-A*02:03 | -7.7 |
| | | | | HLA-A*02:06 | -8.4 |

| | | | | | |
|---|---|---|---|---|---|
| 22. | | G1 | SAPPLPHVV | HLA-A*02:06 | -9.3 |
| | | | | HLA-A*68:02 | -8.5 |
| | | | | HLA-B*51:01 | -6.4 |
| 23. | | G1 | VTRPSAPPL | HLA-A*30:01 | -8.6 |
| | | | | HLA-B*07:02 | -8.9 |
| 24. | | G1 | DLPQLGPRR | HLA-A*03:01 | -8.6 |
| 25. | | G3,G4 | SPSPSPIFI | HLA-B*07:02 | -7.8 |
| | | | | HLA-B*51:01 | -8.5 |
| | | | | HLA-B*53:01 | -8.9 |

**Table-S14: MHC-II restricted HTL (ORF2 & ORF3) HLA-Epitope Docking Affinities**

| Sr. # | Proteins | Genotypes | Epitopes | MHC-II Alleles | Binding Affinity (kcal/mol) |
|---|---|---|---|---|---|
| 1. | ORF2 | G1,G2,G3,G4 | TIRYRPLVPNAVGGY | DRB1-0101 | -5.6 |
| | | | | HLA-DQA10101-DQB10501 | -8.5 |
| 2. | | G1,G2,G3,G4 | SELVIPSERLHYRNQ | DRB1-0301 | -6.7 |
| | | | | DRB1-1302 | -6.1 |
| 3. | | G1,G2,G3,G4 | THIMATEASNYAQYR | DRB1-0401 | -6.7 |
| 4. | | G1,G2,G3 | VQPGIASELVIPSER | DRB1-0401 | -7.0 |
| | | | | DRB4-0101 | -7.4 |
| | | | | | -7.7 |

| | | | | | |
|---|---|---|---|---|---|
| | | | | HLA-DPA10301- | -7.4 |
| | | | | DPB10402 | -6.0 |
| | | | | HLA-DQA10501- | |
| | | | | DQB10201 | |
| | | | | HLA-DQA10301- | |
| | | | | DQB10302 | |
| 5. | | G1,G2,G4 | NQGWRSVETSGVAEE | DRB1-0401 | -6.5 |
| | | | | DRB1-0701 | -6.8 |
| | | | | DRB1-0901 | -5.7 |
| | | | | HLA-DQA10501- | -9.5 |
| | | | | DQB10201 | -6.0 |
| | | | | HLA-DQA10301- | -8.2 |
| | | | | DQB10302 | |
| | | | | HLA-DQA10401- | |
| | | | | DQB10402 | |
| 6. | | G1,G2,G3,G4 | KLSFWEAGTTKAGYP | DRB1-0401 | -8.5 |
| | | | | HLA-DQA10501- | -9.7 |
| | | | | DQB10301 | |
| 7. | | G1 | AGYPYNYNTTASDQL | DRB1-0405 | -5.6 |
| | | | | DRB3-0202 | -6.7 |
| 8. | | G1,G2,G3,G4 | ATIRYRPLVPNAVGG | DRB1-0701 | -5.0 |
| | | | | HLA-DQA10401- | -8.6 |
| | | | | DQB10402 | |
| 9. | | G1,G2,G3,G4 | TNTPYTGALGLLDFA | DRB1-0901 | -7.3 |

| | | | | | |
|---|---|---|---|---|---|
| 10. | | G1,G2,G3,G4 | STDVRILVQPGIASE | DRB1-1201<br>HLA-DPA10201-<br>DPB11401 | -5.4<br>-8.2 |
| 11. | | G1,G2,G3,G4 | NTHIMATEASNYAQY | DRB1-1201 | -6.3 |
| 12. | | G1 | QSTVAELQRLKMKVG | DRB1-1201 | -5.8 |
| 13. | | G1,G2,G3,G4 | DVRILVQPGIASELV | DRB4-0101 | -8.2 |
| 14. | | G1 | IGRGIALTLFNLADT | HLA-DPA10201-<br>DPB10101<br>HLA-DPA10103-<br>DPB10201<br>HLA-DPA10103-<br>DPB10401<br>HLA-DPA10301-<br>DPB10402 | -7.2<br>-9.0<br>-6.9<br>-7.3 |
| 15. | | G1,G2,G3 | PDVDSRGAILRRQYN | HLA-DQA10102-<br>DQB10602 | -8.5 |
| 16. | | G2,G3,G4 | AGYPYNYNTTASDQI | DRB1-0405<br>DRB3-0202 | -8.1<br>-3.7 |
| 17. | | G2 | RVAISTYTTRLGAGP | DRB1-1501<br>HLA-DQA10401-<br>DQB10402<br>HLA-DQA10101-<br>DQB10501 | -5.8<br>-8.3<br>-8.0 |
| 18. | | G3 | NQGWRSVETTGVAEE | DRB1-0101 | -6.7 |

| | | | | | |
| --- | --- | --- | --- | --- | --- |
| | | | | DRB1-0701<br>DRB1-0901<br>HLA-DQA10501-<br>DQB10201<br>HLA-DQA10301-<br>DQB10302<br>HLA-DQA10401-<br>DQB10402 | -5.3<br>-6.1<br>-8.0<br>-7.6<br>-8.1 |
| 19. | | G3,G4 | YAQYRVVRATIRYRP | DRB5-0101<br>HLA-DPA10201-<br>DPB10501 | -5.1<br>-8.7 |
| 20. | | G3 | RSVETTGVAEEEATS | HLA-DQA10501-<br>DQB10201 | -8.5 |
| 21. | | G4 | SELVTPSERLHYRNQ | DRB1-0301<br>DRB1-1302 | -6.0<br>-6.1 |
| 22. | | G4 | VQPGIASELVTPSER | DRB1-0401<br>DRB4-0101 | -7.3<br>-6.1 |
| 23. | | G4 | LRRQYNLSTSPLTST | DRB1-0901 | -6.7 |
| 24. | ORF3 | G1,G2,G3 | AAVVGGAAAVPAVVS | HLA-DQA10501-<br>DQB10301<br>HLA-DQA10102-<br>DQB10602 | -7.6<br>-7.2 |
| 25. | | G4 | PIFIQPTPSHLTFQP | DRB1-0701 | -7.0 |
